# Repressor element-1 silencing transcriptional repressor dependent anti-IR/IGF1R sensitivity in Ewing sarcoma

**DOI:** 10.64898/2026.12.02.770737

**Authors:** David J. Barnes, Peter Dutton, Mehak Mumtaz, Rachael Wilkinson, Mirvat Surakhy, Stuart Brown, Kevin M. Bradley, Claudia Bühnemann, Isabel Karia, Sabina Sanegre, Jan Frystyk, Srinivasu Poondru, Haiyue Yu, Harriet Branford-White, Ade Faleti, Sandrine Marréaud, Lucinda Billingham, Annemiek van Maldegem, Christina Nanni, Hans Gelderblom, Emanuela Palmerini, Uta Dirksen, Judith V.M.G. Bovee, Enrique De Alava, Didier Surdez, Olivier Delattre, Katia Scotlandi, Jean-Yves Blay, Pancras C.W. Hogendoorn, Andrew Bassim Hassan

## Abstract

Evaluation of the extremes of phenotype can lead to mechanism discovery, such as in the rare enigmatic responses to an anti-cancer agent. Here, we performed a Bayesian Phase IIa biomarker directed trial (EuroSarc-LINES) of sixteen participants with advanced and refractory Ewing sarcoma (EWS) that underwent bulk tumour RNA-Seq and ^18^FDG-PET-CT before and after administration of a dual oral anti-IR/IGF1R kinase inhibitor (Linsitinib). A single partial metabolic responder had low baseline ^18^FDG tumour uptake and expressed the *EWSR1::FLI1* fusion gene, a neuronal gene signature normally repressed by the RE-1 silencing transcription factor (REST/NRSF), a *REST* mRNA splice variant (*REST209*) and neuronal differentiation protein biomarkers. REST normally represses neuronal gene expression via RE-1 consensus DNA binding and recruitment of SIN3A/B-HDAC1/2 and Co-REST/LSD1 mediated chromatin repressor complexes. CRISPR/Cas9 mediated *REST* heterozygote deletion in an EWS cell line resulted in increased Linsitinib sensitivity, rescued by *REST* complementation. The associated *REST* neuronal gene signature included multiple IGF signaling pathway (IR/IGF1R) modifiers (REST-Sig), also observed in 6.4% of 622 cancer cell lines. DepMap CRISPR perturbation screen dependencies also identified additional *REST* expression dependent IGF pathway mechanistic modifiers. Chemical induced REST-less-ness using either iHDAC1/2 (Entinostat) or iLSD1 (SP2509) inhibition did not regenerate REST-Sig alone, but iLSD1 increased Linsitinib dependent sensitivity in a *REST* dependent manner. Experimental evaluation of a rare clinical responder to an anti-IR/IGF1R small molecule inhibitor identified *REST* dependent sensitivity associated with multiple mechanistic pathway signaling modifiers. *REST*-less and associated neuronal differentiation may account for a rare anti-IR/IGF1R pathway sensitivity mechanism in EWS.

---

Ewing sarcoma (EWS) is a rare and lethal malignant primary bone and soft tissue cancer of children and young adults, with a 5-year overall survival of 70-75% achieved at the expense of often mutilating surgery and treatment associated toxicity ^1,2^. There remains an unmet need for metastatic and refractory EWS, with no new licenced treatments that improve overall survival. EWS is characterised by gain-of-function driver translocations that generate a chimeric fusion protein between either the RNA binding function of Ewing sarcoma RNA binding protein 1 *(EWSR1)*, or the alternatives of FUS RNA binding protein *(FUS)* or TATA-box binding protein associated factor 15 *(TAF15)*, with the DNA binding function of E26-erythroblast transformation-specific (ETS) transcription factors, e.g. Friend leukaemia virus integration 1 *(FLI1)*, ETS related-gene *(ERG)* and Fifth Ewing Variant *(FEV)*. The commonest fusion gene is *EWSR1::FLI1* (t,11:22 translocation, 75%) where *EWSR1* exons 1-7 fuse with either *FLI1* exons 6-9 or 5-9. *EWSR1::FLI1* appears to bind selectively to genome wide GGAA repeats to modify chromatin interactions and establish a dependent expression signature ^3-8^. The relative expression of the *EWSR1::FLI1* fusion gene and the concomitant loss of function (haplo-insufficiency) of wild-type *EWSR1*, alters a spectrum of differential target gene expression, suggesting that the driver fusion gene dosage and context dependency can modify EWS phenotypes ^9^. Moreover, many cell types cannot tolerate high levels of *EWSR1::FLI1* expression alone, with genetically modified mouse and other models of EWS being challenging to generate because of additional co-permissive mechanisms. For example, factors that regulate optimal *EWSR1::FLI1* function include DNA binding competition with ETV6 ^10,11^ and degradation via TRIM8 ^12^. Importantly, the EWS genome also has a relative lack of associated somatic variants and genomic instability commonly seen in other sarcomas, with the genomic landscape appearing to be dominated by potentially reversible epigenetic changes. Exceptions include loss of function variants of *STAG2*, that disrupt the cohesin complex, *TP53* and additional tumour suppressors such as *CDKN2A* deletion, all of which appear associated with treatment resistance and mortality ^13^. EWS associated with such additional pathogenic variants may also be more prevalent in experimental clinical trials of directed therapies in the relapsed and refractory EWS disease setting.

The permissive functional mechanisms downstream of *EWSR1::FLI1* gene expression may also maintain EWS cell viability and are potential novel targets for selective and irreversible disruption of EWS cells ^14^. One such pathway identified through *in vitro* experimental drug screens and early phase trials is the Insulin-like growth factor ligand-receptor tyrosine kinase pathway ^15,16^. Insulin-like growth factor-1 receptor (IGF1R) and the Insulin receptor (IR) are receptor tyrosine kinases that bind extra-cellular ligands IGF1, IGF2 and insulin with differential specificity resulting in increased cell survival, growth and metabolic activity mediated by downstream RAS-MAPK-PI3K-AKT-mTOR activation ^17-19^. Extra-cellular IGFs are released from complexes with IGF binding proteins (IGFBPs) by proteolysis (e.g. by Pappalysin), that then induce local conformational change through binding with preformed cell surface IR and IGF1R receptors ^20^. Receptor intrinsic tyrosine kinase activity and recruitment of adaptor proteins, for example, insulin receptor substrate family proteins (IRS1 and 2) and GRB10, orchestrate growth and altered gene expression ^21,22^. *In vitro*, 50% of EWS cell lines that express *EWSR1-FLI1* display high sensitivity to small molecule anti-IR/IGF1R receptor growth inhibitors ^14,23^. These data provided the impetus for clinical testing of anti-I/IGF1R in EWS, with many subsequent Phase II trials completed using anti-IGF1R receptor and anti-ligand antibodies. These studies identified single agent short and medium-term clinical radiological responses (months) in a consistent percentage (5-10%) of unstratified EWS patients, with improved clinical responses when combined with mTORi (10-15%), and an even rarer subset of durable responders (years) (reviewed by ^24^). Despite the consistent observation of rare responders to anti-IR/IGF1R pathway therapy, sample collections to evaluate mechanistic biomarkers for anti-IR/IGF1R responses have not led to comprehensive mechanistic evaluation, yet there are rare reports of somatic genomic variants such as in *GRB10* that appeared associated with clinical responses ^22^. Systemic effects of anti-IGF1R and anti-IGF1/IGF2 ligand single agent antibodies include dose limiting systemic metabolic toxicity. For example, R1507, figitumumab and ganitumab showed rare reversible glycaemia deregulation following inhibition of insulin signalling ^25-29^. Combination studies displayed more significant toxicity, notably with mTOR inhibitors, and ganitumab lung toxicity appeared associated with prior lung radiotherapy ^29-31^. Further clinical development of anti-IGF1R/IR and anti-IGF1/IGF2 ligand antibodies have been approved for use in thyroid eye disease, but virtually curtailed in cancer partly because of a lack of biomarker mechanisms that might underpin selection for rare clinical responses.

Here, we sought to identify potential biomarkers of response to a small molecule dual inhibitor of IR/IGF1R, with a view to understanding underlying mechanism(s) of sensitivity in EWS. To achieve this, we established an exploratory Bayesian designed clinical trial in advanced and treatment refractory EWS. The choice of agent in this study addressed a mechanism of anti-IGF1R resistance. Selective anti-IGF1R receptor targeting in EWS can result in resistance via the constitutive expression of an Insulin receptor-splice isoform (isoform-A, IR-A), that can also be potently activated by the IGF2 ligand ^23,32^. Moreover, central nervous system IGF1R inhibition by anti-IGF1R antibodies can result in physiological feedback over a few days via growth hormone, resulting in activation of liver IGF1 production and raised systemic levels of IGF1 and anti-IGF1R inhibitor antagonism ^33^. Both of these mechanisms of resistance directed our approach towards small molecule dual anti-IR/IGF1R receptor targeting strategies, as the hypothesis was that this might improve the response rates compared to single agent anti-IGF1R and ligand selective antagonists. Linsitinib (OSI906, A7487) is an oral administered small molecule dual anti-IGF1R/IR kinase inhibitor previously tested in the Phase I/II setting ^23,34-36^. Anti-IGF1R Phase II clinical trial data in EWS were used to establish prior probabilities for the design of the Phase IIa Bayesian multi-centre clinical trial (NCT02546544, EuroSarc-LINES, EORTC-1225) ^37^. In sixteen EWS participants with either locally advanced or metastatic EWS that had exhausted conventional treatment, ^18^FDG-PET-CT functional metabolic whole-body imaging, bulk RNASeq expression analysis from core fresh tumour biopsies and pharmacodynamic endpoints based on tissue imaging and circulating IGF pathway proteins were evaluated before and after 15-17 days of oral Linsitinib. We discovered a neuronal differentiation and IGF pathway gene expression signature in a single partial metabolic responder, and evaluated this signature as a potential EWS biomarker of clinical response. We also sought to mechanistically validate the *in vivo* outcome using *in vitro* CRISPR/Cas9 gene knockouts in EWS cells to further define biomarker dependent mechanisms.

## Results

### Endpoint Outcomes of the ‘LINES-EuroSarc’ Phase IIa study

The design of the Bayesian phase IIa trial used prior posterior probabilities from previous Phase II studies of anti-IGF1R agents, with both toxicity and efficacy included in real-time interim statistical data analysis and biomarker evaluation^37^. The primary endpoints were ^18^FDG tumour responses, biomarker responses in tumour biopsies and toxicity. Secondary endpoints included progression free survival, objective responses (RECIST) and pharmacokinetic analysis (Supplementary Table 1). Baseline ^18^FDG PET-CT scans, blood and tumour core biopsies were all repeated after 15-17 days of drug exposure unless participants were unable to either proceed with therapy or had withdrawn from the trial (Fig. 1a, Supplementary Table 1). Sixteen consenting participants were registered, all had previous EWS treatment and had metastatic disease, all underwent study procedures and so were all included in the analysis (Supplementary Figure 1a, b). Diagnostic confirmation at pathological review (JB, EdA, PCWH) included either *EWSR1::FLI1* mRNA sequencing or *in situ* hybridization molecular validation (Supplementary Figure 1c). Participants were recruited from five European bone sarcoma Centers who were partners in the EuroSarc European FP7 consortia. Linsitinib was administered based on a Phase I short course and high dose exposure (600mg per day, day 1-3 out of 7 days) ^35^. Dosing per patient up to the time of treatment withdrawal included one patient who deliberately overdosed with Linsitinib (Supplementary Figure 2). Minimal dose associated toxicity was reported over the treatment course (Supplementary Fig. 3, Supplementary Table 2).

**Figure 1.**
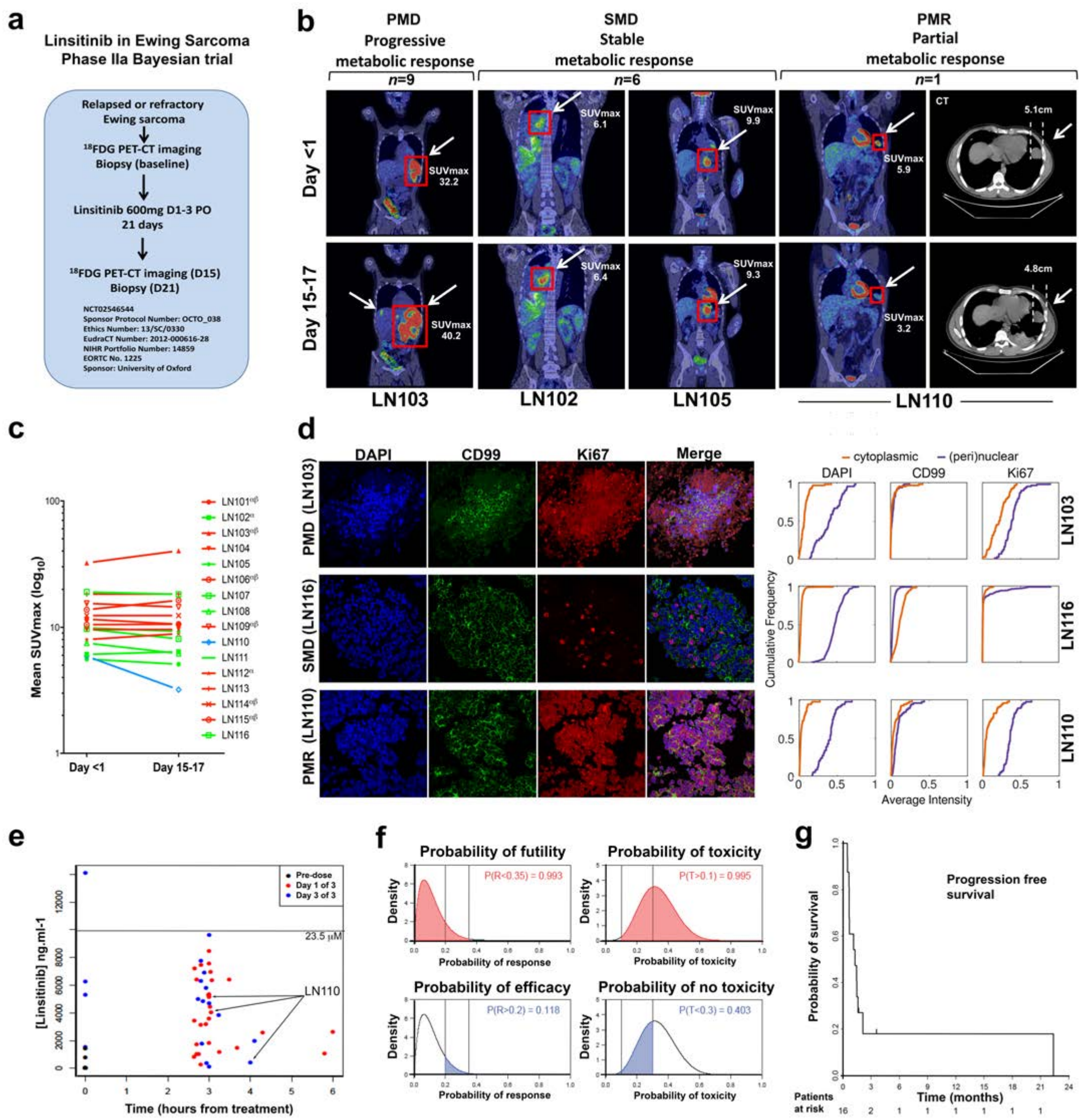
Linsitinib (anti-IGF1R/IR) in Ewing sarcoma Phase IIa clinical trial resulted in a single partial metabolic responder (^18^FDG-PET-CT) **a**. Phase IIa clinical trial (EuroSarc-LINES) of short course high-dose oral Linsitinib (600mg D1-3 weekly) in relapsed or refractory EWS. **b**. Comparison of ^18^FDG PET-CT before (day<1) and after (day 15-17) Linsitinib. Example of metabolic responses; progressive metabolic disease response LN103 (PMD, n=9), LN102 and LN105 stable metabolic disease responses (SMD, n=6) and LN110 partial metabolic response (PMR R, n=1). SUVmax indicated for index lesions. Cross-sectional CT images from participant LN110 (maximum dimension reduction). **c**. Mean SUVmax (log_10_) values at baseline and post-Linsitinib for index lesions from all 16 participants. Note the lower baseline SUVmax and extent of reduction in the responder (LN110) compared with non-responders. **d**. Cell heterogeneity of representative biomarkers (DAPI, CD99, Ki67) in core tissue biopsy sections imaged with fluorescence confocal microscopy. Images segmented for each cell and compared using normalised cumulative frequency plots from multiple images segmented for individual cells from LN103, LN116 and LN110. (See, Supplementary Figure 5). **e**. Serum concentrations of Linsitinib at t=0, 3 and >3 hours post oral dosing across cycles 1-3 quantified using high performance liquid chromatography (HPLC). Note that the serum concentrations did not exceed the predicted IC_50_ concentration of Linistinib (23.5 μM). Samples from PMR (LN110) indicated. **f**. Bayesian outcome modelling using prior probabilities resulted in cessation of recruitment after 16 patients as there was only one metabolic responder, with overall probability of futility and toxicity both exceeding 99%. **g**. Kaplan-Meier plot of progression free survival of participants (1.28 months, CI 0.657, undefined).

Of the sixteen participants that had completed at least one complete cycle of treatment, only one had a partial metabolic disease response (PMR, participant LN110) based on EORTC ^18^FDG-PET-CT imaging response criteria (ΔSUVmax) after cycle 1, while six others had a stable metabolic disease responses (SMD) in measurable lesions (Fig. 1b and c, Supplementary Figure 1c and Supplementary Figure 4). All remaining participants developed progressive metabolic disease (Progressive Metabolic Disease response, PMD), including those with initial PMR and SMD following further cycles of administration. PMR, participant LN110 had low ^18^FDG uptake in the responding lesion compared to all other participants, that fell further post-treatment (>30%) and that also persisted into Cycle 3, yet was confirmed as stable disease by RECIST 1.1 (Fig. 1c). For all other initial ^18^FDG-PET-CT identified lesions, SMD responses were transient.

Immunolocalisation of EWS tissue biomarkers, CD99 and Ki67, confirmed the presence of tumour cells by immunofluorescence and confocal imaging of EWS core biopsy sections obtained at baseline prior to drug therapy. Single cell segmentation of confocal images indicated extensive heterogeneity of Ki67 between individual participant samples independent of the overall ^18^FDG-PET-CT metabolic response (Fig. 1d). There was additional observational evidence of signaling biomarker (pS6, FOXO3, IRa) changes in nuclear-cytoplasmic distribution in the partial metabolic responder when comparing baseline and post-treatment tissue samples (Supplementary Figure 5).

Serum levels of Linsitinib were quantified by FPLC across cycles 1-3, with pre-cycle dosing and at 3-4 hours post oral administration samples. Most Linsitinib serum concentrations were below the reported IC_50_ concentration of Linistinib (23.5 μM cutoff) for IR/IGF1R inhibition and were highly variable between patients at 3 hours post dosing. These values indicate that responses observed were most likely due to an enhanced sensitivity to ‘sub-therapeutic’ drug levels (Fig. 1e). Serial sampling of serum IGF1, IGF2, Insulin and IGFBP3 did not result in the expected activation of either the central growth hormone-IGF1 feedback response to anti-IR/IGF1R inhibition or the hyperglycaemia following systemic blockade of the Insulin receptor, again consistent with the overall relative sub-therapeutic dosing of Linsitinib (Supplementary Figures 6, 7). Moreover, correlation of serum biomarkers with ECG QTc prolongation was also not observed (Supplementary Figure 7). Interim Bayesian data analysis utilised predefined criteria for efficacy and toxicity and was the basis for stopping the study after sixteen patients on the basis of futility (Fig. 1f). Median progression free survival for the cohort was short at 1.28 months (CI 0.657, Fig.1g), with median overall survival of 7.13 months (CI 2.56, Supplementary Figure 8). Treatment was terminated on confirmation of progressive disease, with only two patients withdrawing after cycle 1 because of their own choice (both PMD). Kaplan–Meier analysis demonstrated significantly different overall survival distributions among the PMD, SMD and PaMR sub-groups (log-rank P = 0.00047, Supplementary Figure 8). Median progression free survival was 0.5 months in PMD, 1.63 months in SMD and 2.1 months in PaMR. Pairwise analysis demonstrated significantly shorter survival in PMD compared with SMD (unadjusted log-rank P = 0.000264). These findings should be considered exploratory because of the small cohort size. Only 3 out of 16 cases were alive at the end of the study, with all deaths being disease progression related.

### Gene set enrichment analysis identified a *REST* neuronal repressor expression signature in a single partial metabolic responder

Biopsies before and after Linsitinib treatment were achieved in 9 of 16 participants with accessible disease sites, with failure to perform the second biopsy in participants mainly due to rapid disease progression (Supplementary Figure 1c). Bulk paired-end mRNA-Seq, variant calling and gene set enrichment analysis (GSEA) were performed with material obtained from initial and post-treatment tumour core biopsies where possible, with WES of the germline DNA obtained from blood samples. Comparison of genes expressed between the partial metabolic responder and non-responders revealed differentially expressed genes, including regulatory RNAs, *SNORA54*, SNORA34 that hosts *MIR1291*, and *MIR5047* (Fig. 2a). As expected, samples included normal tissue contamination as observed in the lung biopsy in the partial metabolic responder, with differential expression of surfactant genes noted, e.g. *SFTPA2, SFTPC, SFTPA1* (Fig. 2a). Paired-end mRNASeq comparisons identified many differentially expressed genes between the responder and non-responder samples. GSEA revealed a number of ranked overlapping expression gene sets with FDR<25% between the PMR (LN110, 2 samples), and non-responders (SMD+PMD, 21 samples) (Supplementary Table 3). These included the Repressor Element-1 silencing transcription factor (REST) gene expression signature in the partial responding participant LN110, associated with the increased expression of ‘neuronal differentiation’ associated leading edge set genes with GSEA (Fig. 2b, Supplementary Table 3). Quantification of *REST* expression (FKPM) showed that expression levels were similar across all participant biopsies, such that these gene set expression changes were identified as a functional de-repression of the *REST* repressor (Fig. 2b, Supplementary Table 4). *REST* expression in somatic non-neuronal tissues normally silences neuronal gene expression of thousands of genes via N-terminal RD1 (mSIN3a/HDAC1) and C-terminal RD2 (REST/Co-REST/LSD1) repressor domains that are recruited to a 21 bp RE-1 consensus-site via eight DNA binding zinc fingers ^38,39^. Comparison of the *REST* leading edge set genes for the baseline pre-treatment RNA-seq showed the overall differences in relative expression of these genes between samples, with relatively high expression of some neuronal genes being variable and frequent across all EWS participants (Fig. 2c, Supplementary Figure 9).

**Figure 2.**
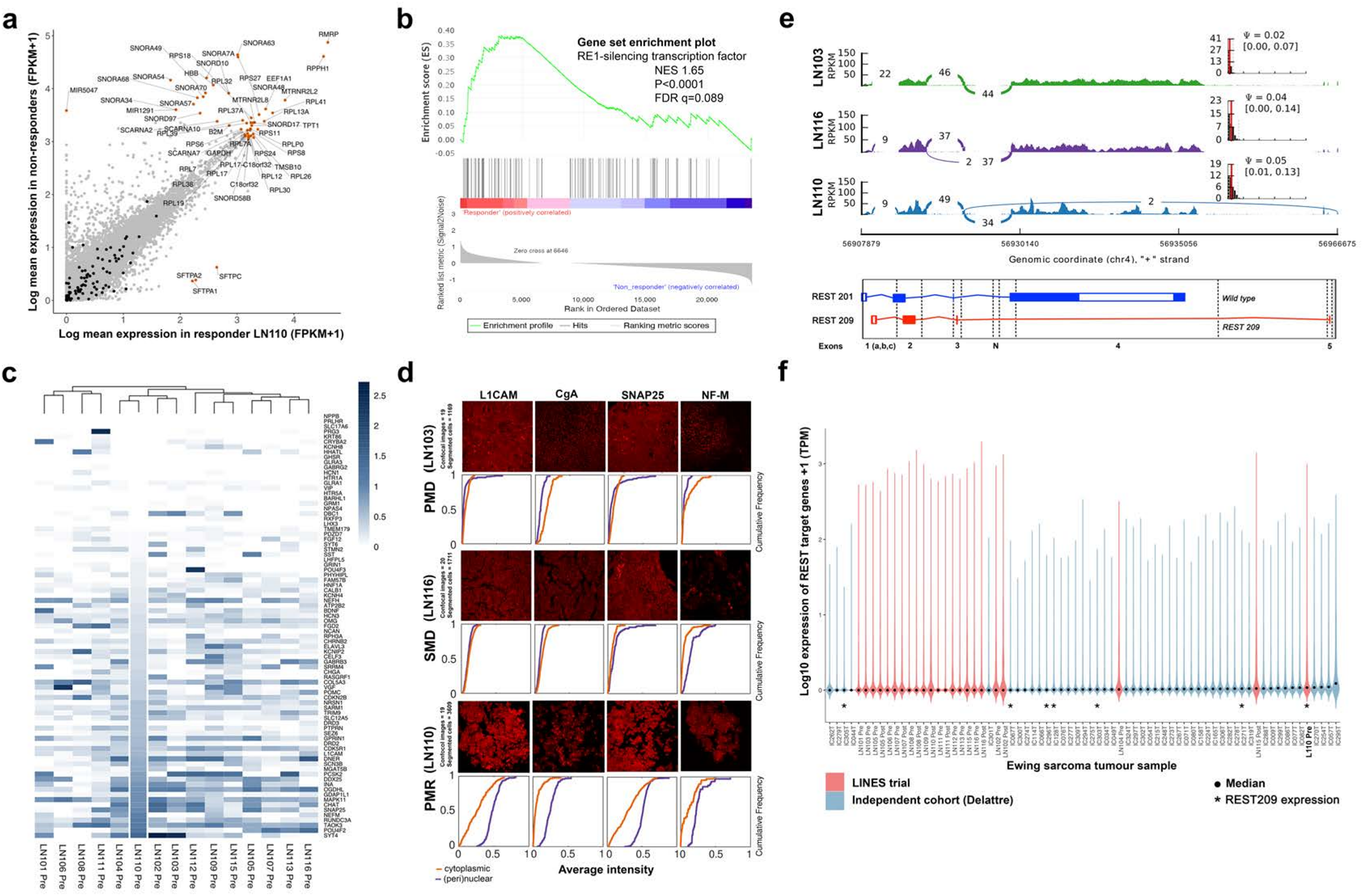
Bulk RNASeq identification of a REST neuronal gene expression signature and REST209 splice variant in the partial metabolic responder. **a**. Comparison of mRNA expression (log_10_ mean) between the single responder and non-responder following RNA-Seq of EWS biopsy samples (combined pre and post-Linsitinib treatment). Note the increased expression of surfactant associated genes (SFTPA2, SFTPA1 and SFTPC) in the responder reflecting lung tissue contamination in the EWS core biopsy. **b**. RE-1 silencing transcription factor (REST) gene signature following gene set enrichment analysis (GSEA) comparing the responder with the non-responders. Significant de-repression of REST leading edge set target genes observed in the responder (p<0.0001, FDR q=0.089). **c**. Cluster analysis and heat map of the expression of 68 out of 83 annotated REST leading edge gene set from the GSEA in **b**., with baseline pre-Linsitinib treatment of the responder (LN110) compared to non-responders. Gene expression were clustered using hierarchical clustering with a complete linkage method to identify tumour samples in which expression of REST target genes were similar (dendrograms). EWS samples could be stratified into two major clades (upper heatmap dendrogram), those clustering with the responder, LN110, having more de-repressed REST target genes in common with the pre-treatment LN110 sample than tumours in the other major clade. Colour represents Log_10_ (fragments per kilobase per million mapped reads + 1) expression values. (see also Supplementary Figure 9). **d**. Confocal imaging and segmented single cell cumulative frequency plots following immunofluorescence of REST dependent neuronal target gene proteins, L1CAM, chromogranin A (CgA), SNAP25 and neurofilament-M (NF-M). Multiple biopsy sections compared from the PMD (LN103), SMD (LN116) and PMR (LN110). Note the increased relative abundance of all four neuronal markers in PMR LN110 as a result of REST gene signature de-repression. **e**. Partial metabolic responder (LN110) expressed a REST splice variant. Example Sashimi plots of wild-type (REST201) in LN103 and LN16, with an additional truncated splice variant (REST209) transcript in LN110. REST209 lacks exon 4 which normally codes for the REST C-terminal repressor domain and unfolded region, yet retains exons that code for 5 N-terminal zinc fingers. **f**. Comparison of all trial samples (n=23) with an independent Ewing sarcoma RNA-Seq cohort (n= 48 tumour biopsies) for the expression of REST target genes (log_10_ transcripts per million+1) and REST209 (*). The 675 REST target gene transcripts include those expressed by the 96 genes in the curated gene set (NRSF-01, MSigDB v7.0). Black dots indicate the mean expression of REST target genes. The PMR LN110 is in bold indicating relative de-repression of REST target genes. No apparent correlation with REST209 expression and REST de-repression is observed across the other samples.

In order to further evaluate the *REST*-less expression signature as a potential biomarker of response, we next performed *REST* gene dependent protein biomarker expression in the tumour biopsies using antibodies to neuronal biomarker associated proteins. These data showed increased relative expression of L1 cell adhesion molecule (L1CAM), chromogranin A (CGA), synaptosomal associated protein 25 (SNAP25) and neurofilament-M (NF-M) across all cells of participant LN110 with PMR (Fig. 2d, Supplementary Figures 10-15). These data suggest that the de-repression of *REST* target genes appeared to be functional in terms of the expected protein abundance in the majority of EWS cells in the biopsy sample of the PMR (LN110). We next evaluated the potential basis of lower functional levels of REST (*REST*-less) in the responding participant LN110. mRNA sequencing did not detect either somatic *REST* pathogenic variants (SNVs) or indels, with pathogenic variants detected for *TP53, PIK3CA, EZH2, IGF2R, ZP3, RPL22, SEC62* and numerous VUSs (Supplementary Table 5 and 6). The overall similarity in *REST* mRNA expression levels was a surprising observation in view of the *REST* target gene observations, and suggested either an RNA processing or potential post-translational mechanism to account for the GSEA results. Transcripts associated with an alteration in *REST* RNA splicing were, however, detected. A spliced transcript was observed in PMR LN110 in which *REST* exon 4 (ENSE00001187204, coding for the C-terminal REST repressor domain) was skipped, generating a junction between *REST* exon 3 and the alternate last exon, *REST* exon 5 (ENSE00004791289, which encodes an 8 amino acid sequence ‘ERLPCPRR’, followed by an altered 3’ UTR) located 30 kb downstream of REST exon 4. The truncated *REST* isoform *(REST209*, ENST00000640343.2) was predicted to be expressed (Sashimi plots in Fig. 2e, Supplementary Figure 16) and is an annotated transcript of 1708bp that codes for a truncated form of the REST protein (335 amino acids). It forms one of the transcripts that are also often referred to as *REST4*, a truncated transcript that lacks exon 4 and that results in a truncated REST protein as a 5-zinc finger N-terminal variant of REST, loss of the C-terminal repressor domain (RD2) and the intervening unfolded regions and associated post-translational phosphorylation dependent degrons, O-linked glycosylation and nuclear localization sequences ^40^. The presence of a potentially attenuated form of *REST* suggested that *REST209* may be a candidate mechanism that conferred *REST*-less-ness in the partial metabolic responder, LN110. To further address the potential correlation between *REST209* expression and the *REST* neuronal de-repression signature, we next analysed an independent RNASeq EWS data set (Fig. 2f, Supplementary Figure 17). Here, there was no apparent correlation between either the presence or absence of *REST209* expression and the expression of the *REST* dependent gene signature, even though the increased relative expression of *REST* target genes was in the upper quintile for the PMR participant compared across the combined cohort of 71 independent samples (Fig. 2f). As these observations were from an independent cohort of EWS cases not exposed to anti-IR/IGF1R inhibitors, and were at the mRNA level, the observed mRNA expression does not automatically mean that *REST209* can be eliminated from having a functional role. Importantly, in the partial responder LN110, the post-Linsitinib biopsy RNA-Seq had no detectable *REST209* transcript, yet retained a reduction of the median overall *REST* signature expression. It is formally possible that there may have also been Linsitinib-dependent elimination of cells that expressed *REST209* that also had a *REST*-less-ness signature.

### REST dependent sensitivity to anti IR/IGF1R tyrosine kinase inhibition in EWS cell lines

We next sought to establish the relationship between the IR/IGF1R pathway activity and *REST* in murine embryonic and EWS cell lines, A673, SKNMC, STA-ET10, STA-ET1 and CHP100 (note that CHP100 is a EuroBoNeT confirmed EWS cell line and not of neuroblastoma origin, validated by STR sequencing and expressing *EWSR1::FLI1* ^41,42^). Exposure of EWS cell lines to increasing doses of IGF2 ligand activated the IR/IGF1R pathway resulting in an MG132 dependent stabilisation of the REST protein, potentially mediating an important feedback loop that could subsequently restrict neuronal differentiation (Supplementary Figure 18). Moreover, using murine embryonic cells derived with altered IGF ligand supply from genetically modified mice, microarray expression data combined with gene dosage of the embryonic IGF ligand, *Igf2*, confirmed the observation that REST can be stabilised by IGF1R pathway activation (Supplementary Figure 19). Dosage of the imprinted *Igf2* gene and gene expression of transcription factors from E9.5 murine embryos were also compared (Supplementary Figure 19c, d, e). These data showed that murine *Rest* appeared as an *Igf2* gene dosage dependent repressor gene that was upregulated with increasing *Igf2* expression in post-implantation embryos. We confirmed this observation using doxycycline inducible human *IGF2* expression and ligand increase in NIH3T3 cells, confirming that *Rest* dependent gene repression appeared directly regulated by IGF1R pathway activation (Supplementary Figure 19a.b). Thus, we might expect that high levels of IGF1R pathway activation may result in positive feedback regulation and higher levels of REST protein with secondary suppression of neuronal gene expression.

To determine whether in EWS deregulation of *REST* function can be disrupted, Linsitinib sensitivity was next tested in a panel of six EWS cell lines cultured in human serum (Fig. 3a). The dose responses showed a range of differential sensitivity to Linsitinib. To evaluate further whether REST gene dosage could modify EWS sensitivity to Linsitinib, we used sgRNA-mediated CRISPR/Cas9 nuclease targeting of the transcriptional start site of the REST gene in three EWS cell lines ranging in relative Linistinib inhibitor sensitivity, from CHP-100 (resistant IC_50_ = 17.2 μM), A673 (intermediate IC_50_ = 2.52 μM) and SKNMC (sensitive IC_50_ = 0.19 μM), (Supplementary Figure 20). Neither heterozygous nor homozygous *REST* loss of function alleles could be passaged after selection for either SKNMC or A673 EWS cell lines, with all attempts resulting in either a complete lethal cell phenotype or marked neuronal differentiation phenotype without further proliferative growth in culture. Only the CHP100 cell line appeared to tolerate heterozygote *REST* alleles identified in three separate clones, as confirmed by PCR, qPCR and western blot analysis (Supplementary Figure 20). In the isogenic CHP-100 cell line pair CHP-100-*REST*^+/+^ and the null CHP-100-*REST*^*Δ*/+^ (clones 1-3) we observed an increase in pAKT (ser473) levels associated with increased signaling and a 20-fold increase in Linsitinib sensitivity in the *REST* depleted CHP-100 cell line, suggesting a significant *REST* dependency to the degree of Linsitinib sensitivity (Supplementary Figure 20, Fig. 3b, c). To confirm the impact of *REST* dosage on Linsitinib sensitivity, we complemented wild type CHP-100-*REST*^+/+^ and null CHP-100-*REST*^*Δ*/+^ with either a GFP control or a full-length flag-tagged REST-GFP (+Flag-REST-GFP) using stable lentiviral expression. Complementation with Flag-REST-GFP reverted the increased Linsitinib sensitivity of CHP-100-*REST*^*Δ*/+^ back to the wild-type dose-response (CHP-100-*REST*^*Δ*/+^ IC_50_ 1.04 μM versus CHP-100-*REST*^*Δ*/+^ +Flag-REST209 IC_50_ 5.09 μM, p<0.0001), and further decreased sensitivity in CHP-100-*REST*^+/+^ (CHP-100-*REST*^+/+^ IC_50_ 17.2 μM versus CHP-100-*REST*^+/+^+ Flag-REST209 IC_50_ 154 μM, p=0.001). (Fig. 3b). Western blots confirmed that REST was reduced in CHP-100-*REST*^*Δ*/+^ and that complementation with Flag-REST-GFP restored expression levels (Fig. 3c). These results validated the impact of *REST* gene dosage on Linsitinib sensitivity in the CHP100 EWS cell line.

**Figure 3.**
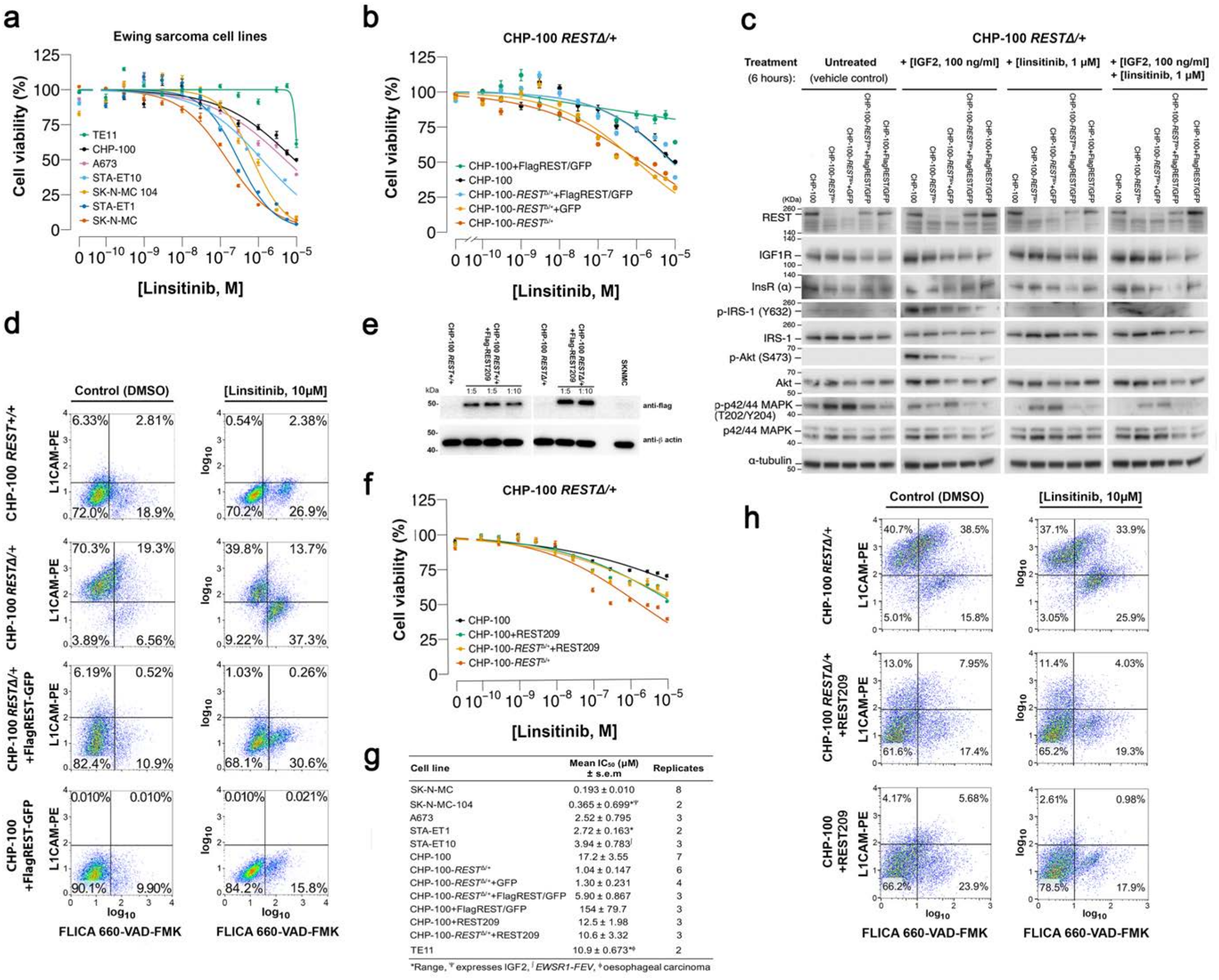
Functional validation of *REST* and *REST209* as regulators of EWS anti-IGF1R/IR sensitivity. **a**. Heterogeneity of Linsitinib dose-dependent viability in EWS cell lines with an MTS assay (CHP-100, A673, STA-ET10, SK-N-MC, SK-N-MC expressing stable lentiviral transfected IGF2^104^ and STA-ET1). TE11 is a non-EWS resistant oesophageal adenocarcinoma cell line. **b**. Linsitinib dose-dependent viability in the CHP100 resistant cell lines is dependent on the genetic manipulation of *REST* using CRISPR/Cas9 to generate a *REST* heterozygote allele deletion (*REST*^*Δ*/+^), complemented with either stable lentiviral GFP control or flag tagged wild-type REST-GFP. *REST*^*Δ*/+^ conferred increased sensitivity to Linsitinib (dose-response shift to the left), that was rescued by Flag-REST/GFP complementation. Overexpression of *REST* in wild-type CHP-100 further increased Linsitinib resistance (dose-response shift to the right). **c**. Evaluation of IGF signaling pathway proteins using Western blots in CHP-100 EWS lines with respect to *REST* as described in **b**. IGF2 ligand, Linsitinib and the combination were added to respective cells and samples collected at 6 hours post-exposure. A relative *REST*^*Δ*/+^ dependent increase in p-42/44 MAPK (T202/Y204) antibody labelling is observed with no detectable differences in either the insulin receptor (labelled InsR), IGF1 receptor IGF1R or Insulin-receptor substrate-1 (IRS1). **d**. Flow cytometry labelling of CHP-100 EWS lines as in **b**. with L1CAM-PE neuronal biomarker and FLICA 660-VAD-FMK for detection of activated caspases (apoptosis). L1CAM-PE labelling and caspase activated cells are *REST* dependent and are associated with Linsitinib sensitivity. **e**. Stable lentiviral mediated re-expression of flag-REST209 in CHP100 wild type (*REST*^+/+^) and heterozygote (*REST*^*Δ*/+^) cells that do not express endogenous REST209, detected using an anti-flag Western blot. **f**. Linsitinib dose-dependent viability in the CHP100 cell lines expressing *REST209* using a MTS assay. Expression of flag-REST209 partially rescues CHP-100-*REST*^*Δ*/+^ (dose-response shift to the right), consistent with only partial functional complementation compared to wild-type Flag-REST/GFP, whereas expression of flag-REST209 in CHP-100 wild-type (*REST*^*+/+*^) appears to sift the dose-response curve to the left. **g**. Summary of mean IC_50_ (μM) for all cell lines tested with Linsitinib. **h**. Flow cytometry as in **d**., with flag-REST209 expression in *REST*^*Δ*/+^ partially repressing L1CAM-PE labelling compared to CHP-100-*REST*^*Δ*/+^, reducing the extent of FLICA 660-VAD-FMK activity. In contrast, expression of flag-REST209 in CHP-100 wild-type (*REST*^+/+^) increases L1CAM-PE and FLICA 660-VAD-FMK activity labelling consistent with a partial antagonist function.

Western blots of the signaling pathway components in CHP100-*REST*^*Δ*/+^ cells showed elevated levels of p-42/44 MAPK, compared to wild-type, that appeared relatively independent of Linsitinib inhibition. The pIRS1 (Y632) and p-AKT (S473) responses to IGF ligand appeared as expected with respect to Linsitinib blockade, with the overall levels of IGF1R and IR appearing unaffected by *REST* expression (Fig. 3c). Again, complementation of CHP-100-*REST*^*Δ*/+^ with flag-tagged REST-GFP reverted the signaling activation. Using L1CAM as a neuronal cell surface biomarker of *REST* activity and FLICA 660-VAD-FMK as a marker of caspase activity, we compared CHP-100-*REST*^*Δ*/+^ with CHP-100-*REST*^+/+^ using flow cytometry. These data showed an increase L1CAM expression and caspase activity on addition of Linsitinib (10 μM), that were both again rescued by Flag-REST-GFP complementation (Fig. 3d).

In order to test whether the REST209 splice variant may also be functional, alone and in relation to wild-type Flag-REST-GFP, we also complemented CHP-100-*REST*^+/+^ and CHP-100-*REST*^*Δ*/+^ with stable Flag-REST209 expression (Fig. 3e). Linsitinib sensitivity was not significantly Flag-REST209-dependent on a wild-type CHP-100-*REST*^+/+^ background (CHP-100-*REST*^+/+^ IC_50_ 17.2 μM versus CHP-100-*REST*^+/+^+ Flag-REST209 IC_50_ 12.5 μM, p=0.068, Fig. 3f). We could not convincingly show that expression of *REST209* results in REST-less-ness and suppression of the function of the endogenous wild-type *REST* alleles in this cell line. Expression of Flag-REST209 did however result in a significant repression of sensitivity to Linsitinib on a REST null background (CHP-100-*REST*^*Δ*/+^ IC_50_ 1.04 μM versus CHP-100-*REST*^*Δ*/+^+ Flag-REST209 IC_50_ 10.6 μM, p=0.0001) (Fig. 3f, h). The latter results suggest that *REST209* can partially rescue *REST* loss-of-function, presumably mediated via the N-terminal repressor domain and potentially conferring importance to the retention of the C-terminal domain for full restoration of REST chromatin repressor function. Flow cytometry using L1CAM and FLICA-VAD-FMK detection also showed that Flag-REST209 complementation partially rescued L1CAM expression but appeared to have had less effect on Linsitinib induced caspase activity, also in keeping with only a partial restoration of *REST* by *REST209* (Fig. 3g).

### REST dependent gene expression signatures and anti-IR/IGF1R tyrosine kinase sensitivity

To identify potential mechanisms of anti-IR/IGF1R sensitivity conferred by *REST* in CHP-100-*REST*^*Δ*/+^ and CHP-100-*REST*^+/+^ cell lines, we next performed mRNA-Seq expression analysis. Paired end RNA-Seq confirmed the differential upregulation of known *REST* dependent genes in CHP-100-*REST*^*Δ*/+^, as well as downregulation of a smaller subset of genes as shown in the volcano plots (Fig. 4a). Complementation of CHP-100-*REST*^*Δ*/+^ with stable Flag-REST-GFP resulted in complete reversion of the REST gene signature to wild-type, shown here using the leading-edge set identified in the GSEA analysis, with only partial reversion. Review of the significant differential *REST* dependent genes (>2.0 Log_2_ fold-change) also identified a group of upregulated and downregulated genes previously experimentally documented as potential modifiers of the IGF-MAPK-AKT-PI3K-mTOR pathway, including PAPPA that codes for Pappalysin A, a potent IGFBP4 protease and STC2 that codes for Stanniocalcin 2, an inhibitor of Pappalysin ^43^ (Fig. 4b, Supplementary Table 7, Supplementary Figure 21). Representation of the relative expression (log_10_ TPM) are shown by the heat map, including a comparison with other EWS cell lines tested for Linsitinib sensitivity (Fig. 4b, Supplementary Figure 22). Importantly, the REST and IGF signatures shown (here referred to as neuronal genes and REST-Sig) and the associated Linsitinib sensitivity are not completely correlated in all the other cell lines, suggesting that significant heterogeneity alters the context dependent and multi-factorial integration of signaling pathway regulators that determine overall cellular sensitivity to pathway inhibition (Fig. 4b). Importantly, comparison of REST-Sig across the pre-treatment trial biopsy RNA-Seq samples also indicates heterogeneity across the differentially expressed genes, with relative de-repression of *REST* signature genes evident in the PMR participant LN110, with no associated obvious difference across the identified IGF pathway genes (Fig. 4c). This further suggests there are potentially multi-factorial reasons for predicting functional dependency in the context of neuronal differentiation, and that REST-Sig appears as a signature that is confined to CHP-100 and is not evident other EWS cell lines. In addition to the EWS cell lines, we also interrogated mRNA-Seq from 622 cancer cell lines (EMBL-EBI) using REST-Sig, and identified 40 out of 622 cell lines (6.4%) that expressed a similar number of REST-Sig compatible genes compatible with *REST*-less and de-repression of neuronal differentiation. These cell lines included small cell lung cancer, lung neuroendocrine tumours, neuroblastoma and carcinomas, but again, with unknown functional data regarding the activity and Linsitinib inhibitor sensitivity of the IR/IGFR pathway (Supplementary Figure 23).

**Figure 4.**
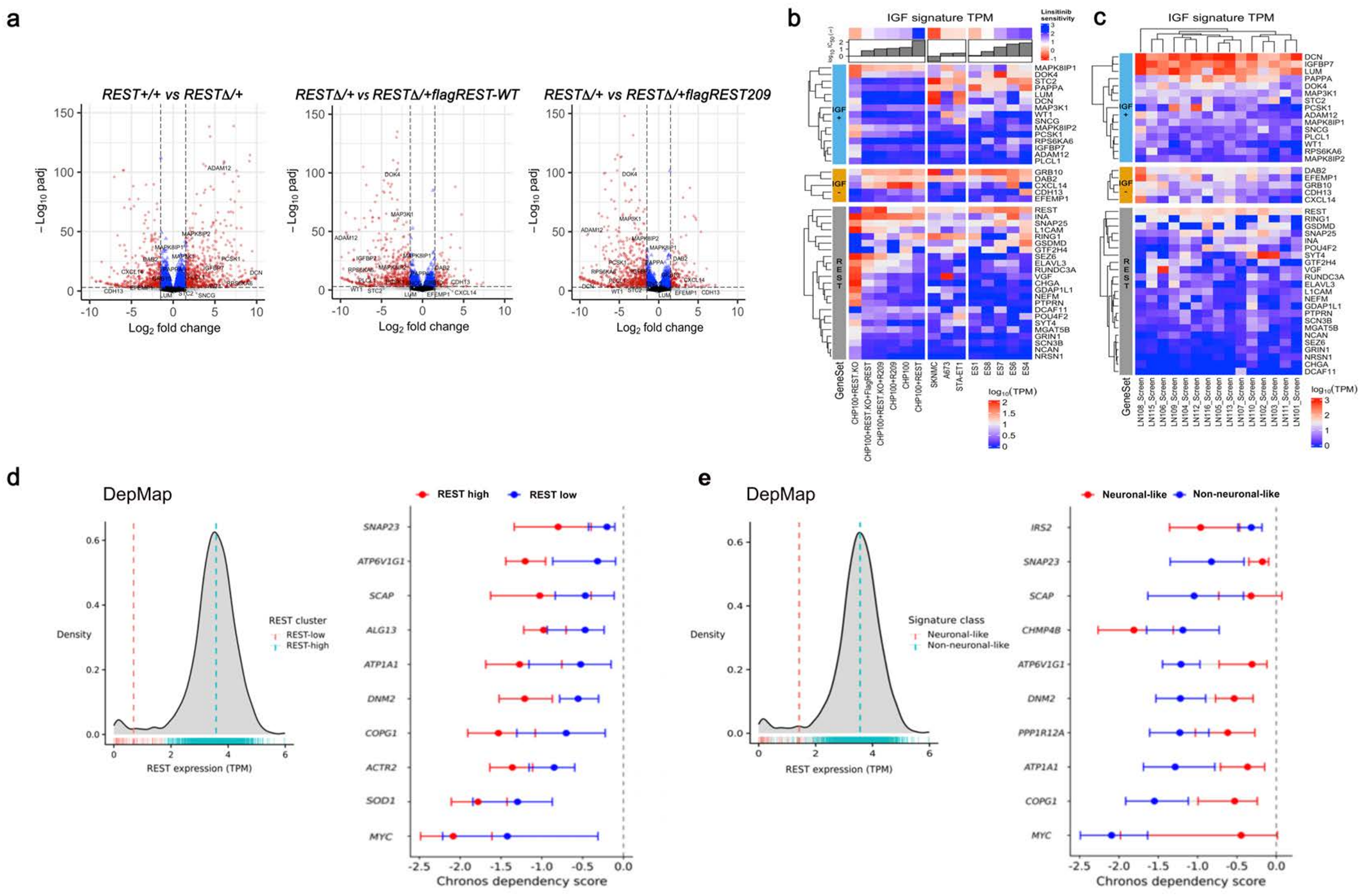
REST and IGF pathway target gene signatures and anti-IR/IGF1R sensitivity. **a**. Volcano plots of *REST* dependent Log_2_ fold-change in gene expression between CHP-100 cell lines with genetic modification of *REST*. In addition to the expected neuronal gene up-regulation in *REST*^*Δ*/+^ compared to *REST*^*+/+*^, genes that are known potential regulators of the IGF signaling pathway also appeared altered (indicated). **b**. Heat map comparison of differential expression of REST signature and IGF signature genes (log_10_TPM, Increased +, Decreased -) with Linsitinib sensitivity (IC_50_) in CHP100 cell lines with *REST* genetic modification and in comparison with other EWS cell lines. **c**. Heat map of expression of the CHP-100 identified REST and IGF signature genes (log_10_TPM) in trial pre-treatment (screen) biopsy samples. **d**. DepMap cell-line CRISPR models were classified according to their REST mRNA expression using Gaussian mixture modelling (see Supplementary Figures 25, 26, 27). Density distribution of *REST*-low (n=74) and *REST*-high (n=1646), with dashed vertical lines indicating median *REST* expression in each group (coloured rug marks expression of individual cell line models). Forest plot of 10 most significant median gene Chronos dependency scores of *REST*-low and *REST*-high (with upper and lower quartile range, Benjamini-Hochberg correction, p value <0.005). **e**. Density distribution of *Neuronal-like* (n=74) and *Non-Neuronal-like* (n=1646), with dashed vertical lines indicating median *REST* expression in each group (coloured rug marks expression of individual cell line models). Forest plot of 10 most significant median gene Chronos dependency scores of *Neuronal-like* and *Non-Neuronal-like* (with upper and lower quartile range, Benjamini-Hochberg correction, p value <0.005).

In order to specifically validate the observed REST-Sig with respect to REST binding to gene regulatory regions, we next analysed public domain EWS Chip-Seq data (www.chipatlas.com). Chip-Seq of REST in EWS cell lines used a REST N-terminal antibody that was compared to previously mapped EWSR1 and FLI1 binding sites across the REST-Sig signature genes, including genes that appear repressed by reduction in *REST* dosage (e.g. DAB2 and GRB10), confirming the *REST* dependency (Supplementary Figure 24). Moreover, the Chip-Seq peak co-distributions of REST with either EWSR1 or FLI1 were not consistently observed across these genes, although low signal peaks are frequently present for both within a 100kb from the REST peak signals (Supplementary Figure 24).

We next interrogated mRNA-Seq and Chronos scores in DepMap perturbation screens (https://depmap.org/portal/) using a Gaussian mixture model of *REST* expression and selection of an optimal two-component representation of REST expression distribution (Supplementary Figure 25). REST-low (n=74) and REST-high (n=1646) cell line CRISPR dependency (Chronos) data were compared, with 452 significant target genes identified (adj-P<0.05, Supplementary Figure 26), the most significant top-ten shown in Figure 4d. We also utilised the REST-Sig expression gene set of 33 genes (18 REST genes, 15 IGF positive and an additional 5 negatively weighted genes) that we refer to as neuronal-like (n=84) versus non-neuronal-like (n=1636) DepMap cell line-classifier. Here, 1648 significant target genes were identified (Supplementary Figure 27), the most significant top-ten shown in Figure 4e. Importantly, both unbiased functional analysis of CRISPR screens identified significant *REST* dependent candidate genes that regulate the IR/IGF1R pathway (Supplementary Table 8). These include a member of the SNARE complex and regulator of GLUT4 trafficking, SNAP23, that may account for the low ^18^FDG PET-CT uptake in the PMR. *DNM2*, a regulator of IR/IGF1R endocytosis previously associated with anti-IR/IGF1R responses and importantly, key downstream IR/IGF1R signaling regulators *IRS2* and *PPP1R12A* ^44^.

### REST-Sig target genes and chromatin modification

As the function of the REST complex is as a repressor of somatic neuronal genes acting via chromatin post-translational modification, we next tested whether the chromatin modifier functions dependent on REST binding to RE-1 consensus binding sites could be altered using chromatin modifying small molecule inhibitors. Here, we tested whether biochemical induction of *REST*-less-ness could be achieved, and if so, would this confer REST dependent anti-IR/IGF1R sensitivity. CHP-100-*REST*^+/+^ cells expressing endogenous *REST* were exposed to either Entinostat or SP2509. Entinostat is a class 1 dual histone deacetylase 1/3 inhibitor that targets HDAC1/3 in a complex with both REST N-terminal SIN3A and C-terminal Co-REST ^45,46^. SP2509 is a reversible inhibitor of lysine-specific demethylase (LSD1/KDM1A), and targets LSD1 in complex with C-terminal REST-Co-REST to demethylate H3K4me2 ^47-49^. Entinostat (30 nM) and SP2509 (300 nM) doses were selected at sub-lethal levels and exposure was for 72 hours prior to RNA isolation. Altered differential gene expression in CHP-100-*REST*^+/+^ cells are shown in the volcano plot, reflecting a limited *REST* dependent target gene activity (Fig. 5a, b). For Entinostat, there was also no significant differential sensitivity between CHP-100-*REST*^+/+^ and CHP-100-*REST*^*Δ*/+^ cells (Fig. 5c). For overall gene expression, SP2509 repressed *RING1, DEND11* and *GON7* most significantly, and similarly Entinostat repressed *MMP11, DCAF11* and *TAPBP* (Fig. 5a, b). For REST-Sig, Entinostat repressed *DCAF11* and SP2509 induced specific suppression of *GTFH4* and *RING1*, as also reflected in the results of Flag-REST209-GFP complementation (Fig. 5d). Combined, these latter results suggest that *REST* either stimulates or stabilises RING1 and GTF2H4 mRNA, an effect that is lost with either elimination of the C-terminal region or inhibition of LSD1 C-terminal repressor activity. Based on this expression data, chemical inhibition of either HDAC or LSD1 failed to generate a complete REST-less expression signature (REST-Sig). Finally, as iLSD1 targeting was already being explored in EWS clinical trials, we also tested whether SP2509 exhibited any synergistic activity with Linsitinib in EWS cell lines using a dose response matrix and MTS assay, with results analysed using ‘synergyfinder’ (Fig. 5e, f). For CHP-100, a synergistic lethality for Linsitinib and SP2509 was observed that was reduced in CHP-100-*REST*^*Δ*/+^ and reverted when complimented by Flag-REST-GFP (Fig. 5f). This confirmed in the CHP100 line, SP2509’s activity may be REST dependent and greater than additive (synergistic) interactions could be observed with Linsitinib. The same combination experiments with SP2509 and Linsitinib in SK-N-MC, STA-ET1 and A673 EWS wild-type cell lines failed to show similar synergy. These cell lines, however, were relatively more sensitive to Linsitinib and were also known to be highly sensitive to *REST* gene dosage resulting in cell death and neuronal differentiation that may have impacted on viability evaluation (Fig. 5f).

**Figure 5.**
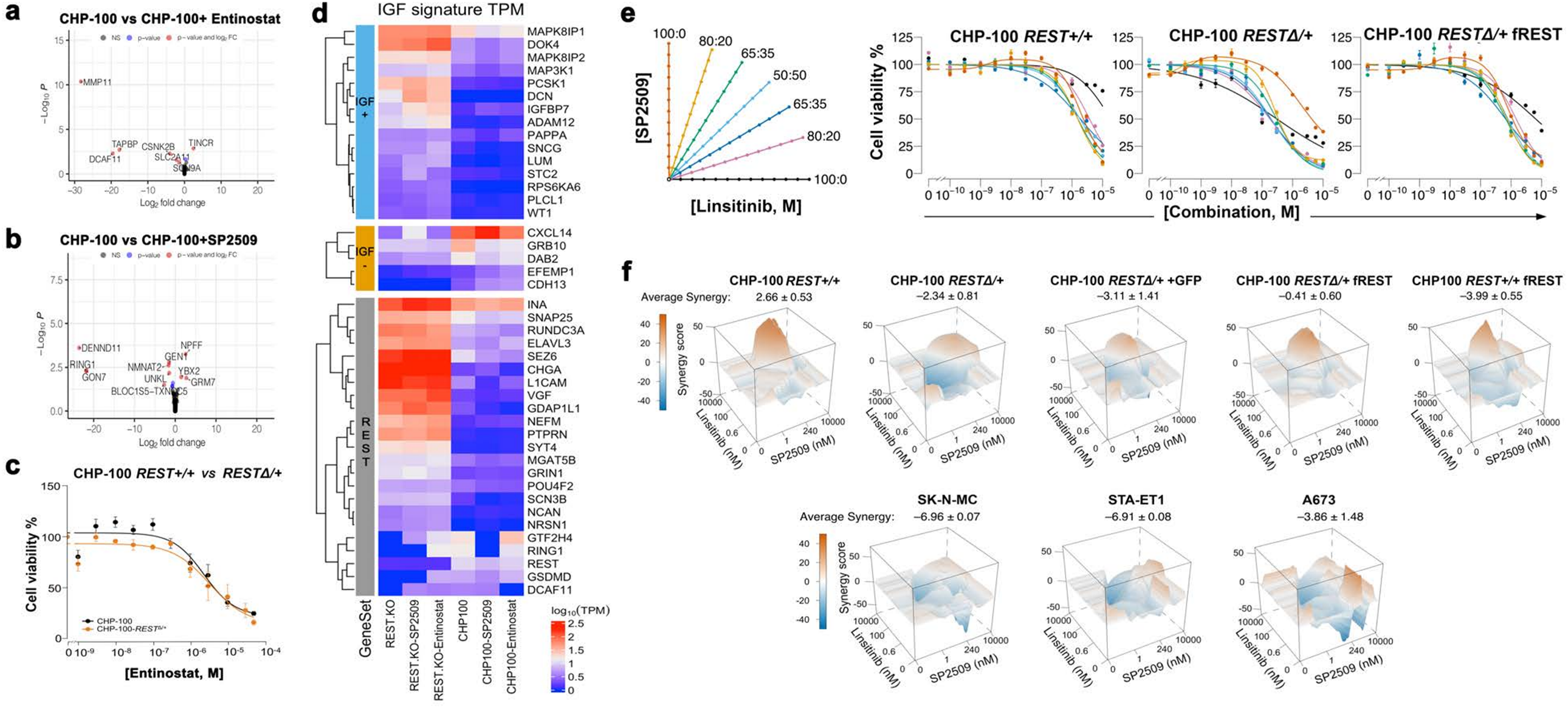
Functional evaluation of chemical induction of REST-less-ness with HDAC and LSD1 inhibition and induced synergy with Linsitinib. **a**. Volcano plots of Log_2_ fold-change in gene expression following RNA-Seq comparison of wild-type CHP-100 cell lines exposed to either HDAC inhibition (Entinostat) or **b**. LSD1 inhibition (SP2509). Differential gene expression does not include *REST* target genes. **c**. Dose-response of CHP100 cell lines (*REST*^*+/+*^ and *REST*^*Δ/+*^) to Entinostat using MTS assays. Note the *REST* independent effects on viability. **d**. Heat map comparison of differential expression of REST signature and IGF signature genes (log_10_ TPM) and exposure to either Entinostat or LSD1 in CHP100 cell lines (*REST*^*+/+*^ and *REST*^*Δ/+*^). Note the relative lack of impact on either REST or IGF signature genes. **e**. Evaluation of REST dependent synergistic interactions between anti-IGF1R/IR (Linsitinib) and anti-LSD1 (SP2509) small molecular inhibitors. CHP-100 wild-type (*REST*^*+/+*^) and heterozygote (*REST*^*Δ/+*^) were complemented with flag-REST (fREST) and exposed to a matrix of concentration combinations and cell viability determined with an MTS assay. **f**. Synergy scores for combined dosage of Linsitinib and S2509 indicated significance in CHP-100 wild-type (*REST*^*+/+*^), indicating the chemical inhibition of the C-terminal REST repressor function appears to increase Linsitinib sensitivity. The synergy effect was *REST* dependent as it was lost in *REST*^*Δ*/+^ and regained when complemented with flag-REST/GFP. The synergy could not be reproduced in SK-N-MC, STA-ET1 or A673 cell lines.

## Discussion

The most obvious approach to targeting EWS would be the disruption of the single driver *EWSR1::ETS* fusion protein directly, as this would be expected to fully revert the EWS growth and differentiation phenotypes. Attempts to develop specific *EWSR1::FLI1* pathway inhibitors, either to block specific DNA binding or to modify protein-protein and protein-RNA interactions, have so far resulted in limited clinical impact when tested, although some important rare responders have been observed in combinations with DNA binding modifier functions of Trabectedin ^50-53^. The impetus for EWS targeted therapy continues towards direct *EWSR1::ETS* molecular auto-regulatory modifiers (disrupting Goldilocks principle), that induce critical dependencies of fusion gene expression with respect to protein stabilisation and *EWSR1::ETS* derived protein DNA binding ^10-12^. In order to unmask any effect of the specific targeting of the *EWSR1::ETS* auto-regulatory pathways, the potential responses are presumably mediated via multiple permissive downstream pathways or context factors. However, with respect to downstream permissive factors, the *EWSR1::ETS* component may also need to remain functional, even if not at a just-right dose, in order to fundamentally maintain some selectivity to some of the downstream (lethality) dependency *in vivo*. If *EWSR1::ETS* function is fully inhibited, it is unclear what would then define the cell viability phenotype, with cells simply differentiating as a result of reversion of a global gene expression change, entering a live and potentially stable state. Importantly, this suggests that a rationale for therapeutic interventions that simultaneously preserve, or even enhance, both auto-regulatory mechanisms that stabilise *EWSR1::ETS* and which also target alternative *EWSR1::ETS* downstream pathways. Importantly for cell survival, this is based on the premise that the continued expression of the *EWSR1::ETS* fusion is able to fully sensitise EWS cells to the dependency target. As interference with *EWSR1::ETS* may then result in both auto-regulatory feedback and continued oncogenic drive mediated by a downstream dependency, interrupting such a downstream pathway, such as the IR/IGF1R pathway, may appear a potent dual effect therapeutic strategy.

The IR/IGF1R pathway appears to have received disproportionate attention because of the availability of antibody receptor inhibitors and the responders in selected EWS cell lines and clinical trials. The eventual failure of general effectiveness of anti-IR/IGF1R agents across all cancers has been the subject of reflection in terms of very poor cost-benefit. Overall, it has been estimated that over 12,000 participants have been recruited into 183 anti-IR/IGF1R trials in different cancers, yet there are no license approvals for cancer, only for thyroid dysfunction associated eye disease ^54^. Thus, the impetus for our specific clinical study was to attempt to identify a mechanistic basis of a rare anti-IR/IGF1R response in EWS.

The main observation using an anti-IR/IGF1R small molecule inhibitor Linsitinib, was that REST gene expression signatures and the associated neuronal differentiation may have a regulatory role in terms of dual anti-IR/IGF1R drug sensitivity. A *REST* dependent gene expression signature was, however, observed in only one partial and transiently responding patient (1/16). Further responders were not identified as the recruitment was limited by a pre-determined Bayesian design with interim reviews to assess either utility or toxicity. Importantly, we also defined the response based on whole body ^18^FDG-PET-CT using validated EORTC response criteria based on maximum ^8^FDG uptake, and confirm the importance of this modality in EWS response functional assessment ^55-58^. We observed, as others have noted previously, that the responding participant tumour had a low ^18^FDG SUVmax uptake compared to the other participants, suggesting this imaging biomarker could be an important candidate for clinical selection for anti-IR/IGF1R interventions ^24^. Here, the overall response rate is compatible with previous response frequency in EWS using anti-IG1R antibodies (5-10%), but differed as reported responses in other studies were occasionally complete responses and of longer duration. The anti-IR/IGF1R small molecule tyrosine kinase inhibitor, Linsitinib, has not displayed significant single agent activity in previous Phase II studies in other cancers and, as with other anti-IR/IGF1R agents, the activity in this study does not warrant further clinical evaluation as a single agent in Ewing sarcoma. One reason for the limited efficacy, as also suggested for the anti-IGF1R antibody ganitumab, is that the dose limiting toxicities are actually in the same narrow ‘therapeutic’ window, meaning that dosing of these agents has generally been below the minimal tolerated dose (MTD) ^59^. For example, our observations of low Linsitinib drug levels after three hours (peak) post-oral dosing was associated with the relative lack of Linsitinib expected systemic toxicity, glucose levels, QTc interval prolongation and IGF1 feedback activation. The responding EWS tumour cells in the partial responder must therefore have had enhanced ‘sensitivity’ to the low and intermittent Linistinib dosing and serum concentration.

We reasoned that there was potential scientific value in further investigation and experimental validation of the partial responder, as has been reported for the evaluation of rare responders in other cancers ^60^. Evaluation of tumour gene expression did not detect altered overall *REST* mRNA expression in the partial responder, but rather the presence of a splice variant, *REST209*, associated with exon 4 deletion and subsequent C-terminal repressor domain truncation. Immunofluorescence examination of REST dependent neuronal protein biomarkers confirmed the responding tumour to have reduced *REST* function as *REST* dependent neuronal proteins were all upregulated, even though we could not detect REST reliably by immunofluorescence using currently available antibodies. We also showed that IGF pathway stimulation through ligand dosing can stabilise REST protein levels, presumably though known degron dependent C-terminal phosphorylation establishing a feedback mechanism that we would predict would lead to relative resistance to ligand activation ^61^. In order to directly test whether *REST* can regulate anti-IR/IGF1R sensitivity in EWS cells, we genetically disrupted *REST* alleles using CRISPR/Cas9 in three EWS cell lines. The most Linsitinib resistant cell line (CHP-100) survived allele disruption of *REST* and was used in complementation experiments to show that reducing *REST* dosage increased Linsitinib sensitivity by 20-fold, consistent with the clinical trial observation. Gene expression signatures obtained from *REST* genetic manipulation of this cell line clearly identified a set of *REST* response genes compatible with both the GSEA analysis of the partial responding tumour, as well as previous Chip-Seq localisation of REST binding relative to the transcriptional start sites of those genes. In addition, a set of genes that have been previously associated with modification of the IGF-MAPK-AKT-PI3K-mTOR pathway were identified that were also regulated by *REST* and may have potentially contributed to the regulation of Linsitinib sensitivity in the CHP100 cell line. The combined signature (REST-Sig) was evaluated against RNA-Seq from other EWS cell lines, the sixteen patient tumour samples in the trial and was observed in 6.4% of cancer cell lines, all of which showed detectable disruption of the expression of REST-Sig gene components, but did not reproduce the exact signature configuration defined initially in the CHP-100 model. Importantly, unbiased Depmap CRISPR screens across all cancer cell lines were classified by both *REST* expression and REST-Sig (neuronal and IGF pathway weighted gene signatures), identifying functional targets that are also IGF pathway modifiers. These data therefore suggest that multiple components contribute to IR/IGF1R pathway dependency in EWS based on *REST*-less associated neuronal differentiation. Thus, there may not be either a single specific mechanism or integrated explanation for the variable responses to anti-IR/IGF1R in EWS, aside from the heterogeneity of regulatory components of the pathway. Importantly, *REST* is not the only mechanism proposed. SNV variants in the REST-Sig genes were not found in the responding patient, but previous reports have shown that in anti-IGF1R treatment responders, loss of function variants in GRB10 were also observed ^22^.

REST is an nine zinc-finger protein (121 kDa, 1097aa) that binds specifically to a 21-bp core RE-1 sequence in the regulatory regions of neuron-specific genes, leading to the formation of multi-protein chromatin repressor complexes in all cells except post-mitotic neurons, where it mediates suppression of neuronal differentiation ^38,62,63^. REST-established repressor complexes are stabilised in the nucleus via post-translational modifications (PTM) ^61,64^. Genetic deletion of *REST* in mammals is associated with a spectrum of outcomes depending on cellular context, extending from cell death, aneuploidy to neuronal differentiation. To date, selective structural studies have discovered an N-terminal RD1 domain short hydrophobic region that binds to a Sin3A (PAH1) domain, to establish a HDAC1+2/RBBP4+7/MeCP2/SWI/SNF complex, and in a C-terminal RD2 domain, a single zinc finger binds Co-REST to establish LSD1 (KDM1A), HDAC1+2, MeCP2 complex, with additional DNA binding elements (e.g. SANT2 domain of Co-REST). Knowing that systemic HDAC and LSD1 inhibitors can be tolerated in patients, and assuming reduced *REST* dosage confers Linsitinib sensitivity, we also asked whether small molecule chemical inhibition of HDAC1/3 and LSD1 chromatin modifying function could impede REST function and establish synergy with Linistinib inhibition. These results were positive in a *REST* dosage dependent manner only for SP509 in CHP-100 cells, and were not clearly established in other EWS cell lines. Previous evidence has identified a potential REST protein interaction with the remaining non-fused allele expressing wild-type EWSR1 protein, suggesting that EWSR1 can repress REST protein function ^65,66^. Moreover, NOTCH and CD99 signaling can also regulate neuronal differentiation in EWS and degrees of neural differentiation, which are sometimes associated with rosette formation as has been observed after EWS associated chemotherapy ^67-72^.

We conclude that both the rare partial responder patient and the CHP-100 cell line display unusual anti-IR/IGF1R response dependency on *REST* gene expression signatures, with several candidate functional modifiers that increase the sensitivity of the IR/IGF1R pathway in EWS. Anti-IR/IGF1R sensitivity likely depends on a myriad of potential contextual factors in EWS. Whether manipulation of *REST* in EWS has other differentiation associated consequences that have therapeutic implications, or that can be manipulated by selective small molecule drugs, remains unclear. Overall, these data support two biomarkers as candidates for prospective stratification of response to anti-IR/IGF1R in EWS that require further evaluation, namely low ^18^FDG-PET-CT tumour uptake and the presence of EWS neuronal differentiation based on *REST* associated target proteins.

## Methods

### LINES-EuroSarc’ Phase IIa (EORTC-1225, NCT02546544, EudraCT 2012-000616-28) Study Design

The statistical trial design is a Bayesian single-arm phase II trial based on two statistical outcome measures: response rate and toxicity ^37^. The study protocol was Sponsored by the University of Oxford and ethically approved in participating European sarcoma centres (Supplementary Table 1). Full information regarding the clinical trial are detailed ClinicalTrials.gov NCT02546544 (Eurosarc Trial of Linsitinib in Advanced Ewing Sarcoma, LINES) and is outlined in Declarations (below). The study plan interventions involved tumour and blood sample procurement, ^18^FDG PET-CT scans and oral administration of Linsitinib, the dual IR/IGF1R kinase inhibitor. All participants had review of recruiting centre pathological diagnosis and additional H&E central pathology review of the diagnostic samples by reference pathologists (JB, EdA, PCWH). Linsitinib (OSI-906, A7487) has been tested using different administration schedules in Phase I/ II studies ^35^. Here, Linsitinib was dosed using a short course (3 days) and high dose oral schedule (600 mg per day), such that participants had planned treatment on day 1-3, 8-10, 15-17 every 21 days. Dose-limiting toxicities expected with this schedule were grade 4 ALT/AST elevations and grade 3 fasting hyperglycaemia. Other known expected adverse events were grade 1-2 nausea, vomiting, fatigue, diarrhoea, anorexia, dyspepsia, dysguesia and QTc prolongation. The primary endpoints were to evaluate the response to Linsitinib using metabolic response, with ^18^FDG uptake (SUVmax) and whole-body PET-CT before and after day 15 of drug administration, and the pharmacodynamic response based on biomarker responses assessed by tumour biopsies at baseline and after treatment. The other primary endpoint endpoint was to evaluate the safety and tolerability of Linsitinib based on adverse events, including laboratory abnormalities, using CTCAE v4.0. Secondary endpoints included progression free survival, disease specific survival, transcriptional analysis of patient tumour biopsies, radiological response using RECIST and associated pharmacokinetic assays. Inclusion criteria included written informed consent, WHO 0-2, recovery from previous treatments, biopsy and molecular confirmation of Ewing sarcoma (e.g. EWSR1 *in situ* hybridisation), advanced stage disease, age >18, documented tumour progression on study entry, metabolically active (^18^FDG uptake) and measurable disease sites and adequate haematological and biochemical indices. Exclusion criteria included existing impaired cardiac function or arrhythmia, previous CVA, prolonged QTc interval >450msec, treatment with potent CYP1A2 inhibitors, symptomatic brain metastasis, prior IGF1R treatment, pregnancy and inadequate contraception.

A responder to the drug is a patient that has both a reduced FDG uptake (SUV reduction ≥30%) in the tumour in the measurable lesions on ^18^FDG-PET-CT scans, and biomarker evidence of reduction in signalling (≥30% of the assay controlling for assay coefficients) from the IGF1R/IR pathway. This is to be considered the true response to Linsitinib on the target evaluated after two weeks of treatment (comparing pre-treatment and 15-21 days into treatment). A patient is defined as having a toxic event if they experience any grade 3 or 4 toxicity during cycles 1-6. Let ‘R’ represent the underlying true response rate and ‘T’ represent the underlying true toxicity rate.

A Bayesian analysis of the accumulated data was carried out to estimate posterior distributions for ‘T’ and ‘R’. The design is based on non-informative prior distributions but the primary analysis may be accompanied by a secondary analysis that will include other non-informative priors upon concluding the trial, such as Jeffreys prior and the improper beta (10^-3^,10^-3^) prior (not at interim). The target sample size for the trial was 40 patients. This was chosen as a feasible number of patients within the accrual period. Exact probabilities were used to assess the operating characteristics of the Bayesian trial design for this given number of patients. For each cohort of recruitment, we assumed the number of patients with toxicity (t) and number of patients who respond (r) come from Binomial distributions *t ∼ Binomial*(*N, T*) and *r ∼ Binomial(N, R)*. Prior distributions for both outcomes are taken as non-informative and *Beta*(1,1) distributions are used i.e. a uniform distribution. This distribution has an effective sample size of two patients. Since the Beta distribution is conjugate to binomial data the posterior distribution is also a Beta distribution. A number of Bayesian decision rule strategies have been investigated for the purpose of this trial. The chosen decision rule strategy was based on the original strategy (originally submitted for ethical approval) with improvements to final interpretation and frequentist design properties. The guidelines to stop or continue the trial is based on the following criteria: After the first ten patients and for every cohort of five thereafter (i.e. 10, 15, 20, 25, 30 and 35):

i. If there is a high chance that the true toxicity rate is greater than a clinically interesting level; ℙ (T > 10%) > 0.95; then the trial will stop for toxicity.
ii. If there is a high chance that the true response rate is less than a clinically interesting lower bound; ℙ(R ≤ 35%) > 0.95; then the trial will stop for futility. After the first 20 patients and for every cohort of five thereafter (i.e. 20, 25, 30 and 35):
iii. If there is a high chance that the true response rate is greater than a clinically irrelevant upper bound; ℙ(R > 20%) > 0.95; then the trial will stop, otherwise it will continue. If all of the above criteria result in continuation (to n = 40) then the final decision to continue with further research of the agent is based on:
iv. There being a high chance that the true response rate is greater than a clinically irrelevant upper bound; ℙ(R > 20%) > 0.9.

Probabilities established in this trial may be applied as priors in further combination studies of Linsitinib with other agents and applying the model with 40 patients provided sufficient statistical confidence.

### ^18^FDG PET CT imaging

^18^FDG PET–CT imaging was performed on a GE Discovery 690 or equivalent (LYSO time of flight, 64 slice CT, 4 MBq/kg ^18^FDG, 90 min uptake period, modulated mA based on noise index [n = 25] 120 kV, 4 min per bed position). All scans followed local protocols for anatomical inclusion with a minimum being from skull base to the lower limbs where disease sites required, with participants fasted with a standard procedure for at least 6 hr prior to the PET–CT. The imaging performed at most recruiting sites were unable to collect the complete PERCIST relevant data despite this being part of the original protocol. The primary endpoint was to use SUL (SUV corrected for lean body mass) and SUL peak as part of the PERCIST 1.0 criteria, including a statistical model of a response cut off of >30% reduction in SUL peak normalised maximal 1.2cm diameter volume ROI in the tumour. Amendments were made to the statistical plan and primary endpoint analysis using EORTC PET-CT response criteria based on standardised uptake value (SUV) rather than PERCIST ^55-58^. The FDG avidity calculated as (SUV) on each PET–CT for each measurable lesion was recorded. The most FDG avid focus site of disease was utilised as the SUVmax. SUVmax is the decay corrected maximum tracer activity (^18^FDG) within a volume of interest (VOI) and is available on all PET–CT scans. The standardized uptake value is (SUV) = [VOI activity concentration]/[injected activity/Weight g/mL], and if 1 mL of tissue volume is taken to weigh 1 g, then it becomes unit-less. EORTC quality control using a web-based review process involved two nuclear medicine trained cross-sectional radiologists (KB and CN) who independently reviewed the PET-CT scans for all participants using EORTC response criteria. EORTC classified responses as complete metabolic response (CMR, complete resolution of uptake indistinguishable from surrounding tissue), partial metabolic response (PMR, reduction of a minimum ^18^FDG SUVmax >15-25% in tumour ^18^FDG SUVmax uptake after 1 cycle of treatment (day 15 in this case), and >25% after more than one treatment cycle), stable metabolic disease (SMD; increase in tumour ^18^FDG SUVmax uptake <25% or decrease <15% with no increase in extent of tumour uptake) and progressive metabolic disease (PMD; increase in ^18^FDG SUVmax >25% within tumour region defined on baseline scan, visible increase in extent and new ^18^FDG metastatic lesions). For the purposes of statistical analysis in this study, PMR was more stringently defined by an SUVmax reduction set at higher single cut-off threshold of 30% (as for PERCIST), rather than 25% (EORTC), again confirmed by two reviewers for the metabolic response assessment.

### Pharmacokinetics

Linsitinib pharmacokinetics were obtained pre-treatment, and approximately 3 hours after oral dosing in cycle 1 (day 1, day 15 and day 17), cycle 3 (day 1 and day 3), and cycles 4-6 (day1) where possible. Linsitinib plasma concentrations were determined by liquid chromatography and tandem mass spectrometry as previously described ^34^.

### Pharmacodynamic endpoint; immunofluorescence

Core biopsy samples (2-4 cores per biopsy) were obtained using image guidance and were fixed, sectioned and processed as previously described ^73^. Briefly, one core was formalin fixed and paraffin-embedded tissue sections mounted onto glass slides, allowed to air dry for a minimum of 24 hours. Antigen retrieval (115∘C for 2 mins then 70∘C 10 mins) was performed in sodium citrate buffer (10mM, pH 6.0) followed by cooling (20 mins). Sections were permeabilised with TBS 0.5% v/v Tween 20 (1 hour). Incubation with primary antibody and CD99 positive control were overnight at 4∘C. Incubation with secondary antibodies (2 hours at RT) followed by washes and mounting with Prolong Gold antifade. Images were acquired with an Olympus Fluoview FV1000 confocal microscope (Olympus, UK) using a 60× oil objective ^73^. Between 2 and 8 images were captured at a minimum per patient per section. Olympus Image Files were converted to TIFF files for analysis using the ‘Bio-Formats’ plugin for Fiji 2.0.0. Segmentation of cells in images and quantification of biomarkers was performed with a custom Matlab script using Matlab R2018a (MathWorks, USA) as described ^73^. Cytoplasmic and nuclear staining for each feature (biomarker) were presented as cumulative frequency plots for each (>500 cells per image for each biomarker). Primary antibodies: Rabbit (all IgG): anti-Chromogranin A (Abcam ab45179, 1:200), anti-SNAP25 (Abcam ab108990, 1:50), anti-L1 CAM (ab208155, 1:500) and anti-Ki67 (Thermo Scientific RM-9106, 1:200). CD99 positive control (LeicaBiosystems Novacastra NCL-L-CD99-187, 1:50) or CD99 (1:200, ab27271, Abcam). Mouse: anti-Neurofilament M, IgG1 (Cell Signalling 2838, 1:25) and anti-tubulin β 3, IgG2a (Biolegend 801201, 1:200). Secondary antibodies: Rabbit primary antibody of interest combined with Alexa Fluor 555 goat anti-rabbit IgG (Invitrogen A21429, 1:300); CD99 combined with Alexa Fluor 488 goat anti-mouse IgG1 (γ1) (Life Technologies A21121, 1:300). Mouse primary antibody of interest: anti-Neurofilament M combined with Alexa Fluor 555 goat anti-mouse IgG1 (γ1) (Life Technology A21127, 1:300); or anti-tubulin β 3, IgG2a matched with Alexa Fluor 555 goat anti-mouse IgG2a (γ2a) (Invitrogen A21137, 1:300). CD99 combined with Alexa Fluor 488 goat anti-rabbit IgG (Invitrogen A11008, 1:300).

### IGF system serum proteins

Serum levels of IGF1 and IGFBP3 were performed using the chemiluminescence IDS-iSYS Multi-Discipline Automated Analyser (Immunodiagnostic systems Nordic SA, Denmark) with WHO (02/254) standards as previously described ^74^. IGF2, IGFBP1 and IGFBP2 were assayed established time-resolved immunofluorometric assays (TR-IFMA) as previously described (WHO 96/538 IGF2 standard ^75^. Serum insulin was measured using a TR-IFMA (AutoDELFIA insulin; Perkin Elmer Life Sciences). IGF1/IGFBP3 ratios were calculated as previously validated ^76^.

### Germline DNA whole exome sequencing

Participant blood was centrifuged and buffy coat stored as aliquots in 1.8 ml cryovials (Nunc) at –70°C. Single aliquots were thawed rapidly in a 37 °C water bath and DNA was extracted from 300 µL of buffy coat using a FlexiGene DNA kit (Qiagen) according to the manufacturer’s instructions. Germline DNA was also extracted from whole blood using a Qiagen QIAamp DNA blood Midi kit in accordance with the manufacturer’s instructions. Quality controlled samples were sequenced by Source BioScience Ltd. (Nottingham, UK). Library preparation was with an Agilent SureSelect Human V6 kit, and whole exome sequencing performed on an Illumina HiSeq 4000 (2 x 150bp per lane). Sequencing reads from Fastq files were mapped to the reference human genome (hg19/b37) with the Burrows-Wheeler Aligner (BWA) package, version 0.7.12. Local realignment of the mapped reads around potential insertion/deletion (indel) sites was carried out with the Genome Analysis Tool Kit, version 4.0 (GATK, Broad Institute). Duplicate reads were marked using Picard, version 2.3.0 (Broad Institute). Variants were called and filtered using HaplotypeCaller and VariantFiltration with options set according to the GATK best practices workflow for germline DNA. VCFs were annotated with VEP. Additional variant calling of somatic mutations was done using Mutect2 (GATK, Broad Institute). Base quality scores were recalibrated using GATK’s Base recalibration tool and variants (SNVs and indels) were called using the GATK Haplotype Caller. Deleterious SNVs were identified using the Variant Effect Predictor (VEP), release 77 (Ensembl), which uses three algorithms (Sift, Condel and PolyPhen) to predict the functional consequences of mutation. VEP was also used to annotate SNVs for inclusion in dbSNP and COSMIC.

### Tumour bulk RNA-seq

A minimum of two core-biopsies were harvested at the baseline and again post treatment (15-21 days) for whole genome RNA-Seq (fresh frozen in RNAlater®). Whole RNA was extracted from biopsies using a Qiagen RNeasy Fibrous Tissue Kit in accordance with the manufacturer’s instructions. Quality control analysis was performed using an RNA 6000 assay on an Agilent BioAnalyzer 2100 prior to paired-end sequencing. Fusion genes were detected from paired-end RNA-Seq reads using Fusioncatcher 1.0.0 (Nicorici, 2014). Gene expression from RNA-Seq data was quantified using the Tuxedo pipeline (Trapnell, 2012). Fastq reads were aligned to the human genome (hg19/b37) with the TopHat-Bowtie2 aligner, versions 2.1.0 and 2.3.4, respectively and expression of transcripts was quantified with Cufflinks 2.2.1, as fragments per kilobase per million mapped reads (FPKM). Somatic variants were detected from RNA-Seq data by aligning reads to the human genome with the aligner STAR 2.6.1 (Dobin, 2013) and by processing the resulting BAM files with tools from the Genome Analysis Toolkit 3.4.46 (GATK, Broad Institute, USA). Variants were called and filtered using the GATK HaplotypeCaller and VariantFiltration tools with options set according to the GATK best practices workflow for somatic short mutation calling. Variant Call Files (VCF) were annotated using the Variant Effect Predictor (VEP, Ensembl Tools release 77). Variants detected from tumour RNA which were not present as variants in germline DNA were designated as being somatic variants. Variant detection from RNA-Seq data used a similar pipeline as GATK WES, the main difference being the use of the splicing-aware aligner STAR for the initial mapping of reads ^77^. Data from the trial is currently stored on a server operated by the University of Oxford Computational Biology Research Group, with back-ups on external hard drives. Gene Set Enrichment Analysis was performed using GSEA 3.0 ^78^. Putative fusion genes were identified from RNA-Seq data using FusionCatcher, version 0.99.4c, (Kallioniemi Group, Institute for Molecular Medicine, University of Helsinki, Finland). Supporting reads for fusions were inspected and fusions annotated as read-through transcription or involving known fusions between pseudogenes were discarded. Annotation of known oncogenic fusion genes was added by FusionCatcher using data from the Mitelman database (http://cgap.nci.nih.gov/Chromosomes/Mitelman). In order to detect whether expressed REST isoforms were present in the RNA-seq paired-end data, BAM files were analysed using ‘MISO’ ^79^. The companion software, ‘sashimi_plot’, was used to plot raw RNA-Seq densities along exons and their junctions.

### CRISPR/Cas9 genome engineering of REST and REST complementation

Plasmids for CRISPR/Cas9 editing were prepared by Genome Engineering Oxford facility. Protospacer sequences (20 nt) were cloned into BbsI sites of column-purified plasmid epX459(1.1), a modified version pX459 V2.0, a gift from Feng Zhang (Addgene plasmid # 62988) wherein WT SpCas9 is replaced with engineered eSpCas9(1.1) (Addgene plasmid # 71814) via *KflI/ApaI* subcloning. Briefly, equimolar amounts (10 μM; 10 μL) of overlapping oligos harbouring the appropriate sgRNA target sequences were phosphorylated (T4 PNK, NEB) and annealed for 5 min at 95 °C before slowly cooling to room temperature. Phosphorylated and annealed oligos were subsequently ligated (T4 ligase, NEB) overnight at room temperature into BbsI-digested epX459(1.1) (5:1 insert-to-plasmid ratio). Upon *E. coli* (DH10b) transformation and ampicillin selection, plasmid DNA of individual inoculated bacterial clones was prepped (QIAprep Spin Miniprep kit, Qiagen) and correctly cloned protospacer sequences verified using Sanger sequencing (primer: 5’-TTCGCCACCTCTGACTTGAGCGT-3’). The following oligos were used for protospacer cloning: REST_1 FW (5’-caccGCTCGCCTGGGGGCGCGTCTA-3’) and RE (5’-aaacTAGACGCGCCCCCAGGCGAGC-3’); REST_2 FW (5’-caccGATGGCAGAACTGATGCCGGT-3’) and RE (5’-aaacACCGGCATCAGTTCTGCCATC-3’). Protospacer sequences are underlined. The guides were designed using the CCTop and CRISPOR algorithm ^80,81^. The targeting strategy was designed as such that successful CRISPR/Cas9-mediated editing would result in removal of the transcriptional start site (TSS) and the first 78 amino acids of the REST ORF, including the ATG start codon, thereby generating a functional knock-out (Supplementary Figure 19). Guide RNA/Cas9 expression vectors were transfected into CHP100, A673 and SK-N-MC EWS cells using lipofectamine as per manufacturer’s recommendations. Puromycin (2.5 μg/mL) was added to the cells 24 hr after transfection to select for plasmid-expressing cells. After 48 hr of puromycin selection, the medium was exchanged for non-selective conditions and cells were allowed to recover for 72 hr before flow sorting single cells on a MoFlo XDP (Beckman Coulter, High Wycombe, UK) into 96 well round bottom tissue culture plates (Corning, Flintshire, UK). REST knock-out clones were confirmed by PCR analysis for the deleted region using KAPA2G and the primers (5′ Forward: AAGAGACCCGTCAAAGCCTG), (3′ Reverse: GGTCTTCGAGCTCTTGCCTT), and (3′ Forward: GCAACATTGGAATGGCCCTG). PCR products were compared between wild type and knock-out clones and sequenced for validation. All Ewing sarcoma cell lines (STA-ET1, STA-ET10, A673, CHP100, SK-N-MC) were obtained from EuroBoNeT ^42^. SK-N-MC IGF2^104^ was generated by lentiviral stable infection as previously described ^82^. Cells were grown in RPMI 1640 medium supplemented with 10% FBS and 1% penicillin-streptomycin solution. Cultures were incubated at 37°C in a humidified atmosphere containing 5% CO2. REST Knock-down cell lines were complemented for REST by lentiviral transduction with the plasmid pEGFP-N1 as an empty vector or with REST cloned into it using Gibson assembly. REST209 was cloned into a derivative of the vector pLenti-EF1A-dCas9 (full sequence available in supplementary material) using Gibson assembly. Primers used: REST209REST209REST209-For AACACAGGACCGGTTCTAGACTCGAGATGGATTACAAGGATGACGA and REST209REST209REST209-Rev AAGTTTGTTGCGCCGGATCCTCTTCTAGGACAGGGCAGTCTCTCGC.

### Quantitative RT-PCR

RNA was isolated from cell lines using a RNeasy Plus Mini kit (Qiagen) and yield and quality were determined using an Implen NanoPhotometer (Geneflow). Reverse transcription from 1 μg of total RNA was performed using a qPCRBIO cDNA synthesis kit (PCR Biosystems, UK). Quantitative real-time PCR (qPCR) reactions were prepared using SensiFAST Probe No-Rox mix (Bioline, UK), and Roche Universal ProbeLibrary probes (Roche, UK) and were run on a Rotor-Gene Q PCR cycler (Qiagen, UK). Program: hold 95 °C, 10 min followed by 40 cycles of 95 °C, 10 secs and 60 °C for 45 secs. Duplicate experiments were performed, and expression was quantified by calculating ΔCt values from threshold Ct readings using the method of Pfaffl (Pfaffl, 2001). Data were normalised to multiple reference genes with high constitutive expression. Primers and probes used: REST-F TGGAAAATGCAACTATTTTTCAGA, REST-R TCTTCTGAGAACTTGAGTAAGGACAA, Probe #2, GAPDH-F CCCCGGTTTCTATAAATTGAGC, GAPDH-R CTTCCCCATGGTGTCTGAG, Probe #63.

### Immunoblotting

Immunoblotting was performed as previously described using pre-cast gels with the following rabbit primary antibodies: IRS-1, IGF-1R (1:1000), phospho-Ser612 IRS-1 (1:500, #2386S), phospho-AKT (S473, 1:1000, #4060L), phospho-p42/p44 MAPK (T202/Y204), all from Cell Signaling, and phospho-IRS-1 (Y632, 1:500, sc17196-R, Santa Cruz). The following mouse primary antibodies were used: InsR (α). Anti-REST mouse antisera was a kind gift from Professor Gail Mandel. Complementation of cell lines were confirmed using monoclonal anti-FLAG M2 antibody (F1804, Sigma Aldrich) and uniformity across samples determined using monoclonal anti-β-actin antibody (A5441, Sigma Aldrich).

### Gene signature analysis

Salmon (v 1.9.0) was used to calculate transcripts per million (TPM) values using the whole genome decoy-aware transcriptome index (built with Ensembl GRCh38 v.109, and k = 31) (parameter ‘--gcBias --seqBias’) ^83^. Gene-level count estimates were imported using tximport (v 1.26.1) ^84^. Differential gene expression analysis was performed in R (v 4.1.2) with DESeq2 (v1.34.0) and the stat determined by Wald statistic was used to rank the genes ^85^. Gene set enrichment analysis (GSEA) was performed using the regulatory target gene sets c3 (c3.all.v2023.1.Hs.symbols.gmt) with 1,000 permutations on the pre-ranked gene list using the GSEA v4.2.2 ^78^. Ewing cancer cell line data were downloaded from the from database of Genotype and Phenotype (dbGAP), access phs000768.v2.p1 (request number #111269) and TMP values was calculated using Salmon as described above. TPM values for 622 cell lines were downloaded from the European Bioinformatics Institute (EMBL-EBI) (https://www.ebi.ac.uk/gxa/experiments/E-MTAB-2706/Downloads?specific=false&geneQuery=%255B%255D&filterFactors=%257B%257D&cutoff=%257B%2522value%2522%253A0%257D&unit=%2522TPM%2522) accessed October 2023. IC_50_ values for OSI-906 (Linsitinib) were downloaded from the Genomics of Drug Sensitivity in Cancer (SANGER), accessed July-2023 (https://www.cancerrxgene.org/compound/Linsitinib/185/overview/ic50?). Log_10_(TPM+1) was used to create the heatmaps in R using the ComplexHeatmap (v2.10.0) package. Volcano plots were created using the EnhancedVolcano (v1.12.0) in R and labelled with IGF target genes. *REST* target genes were taken as the common genes between the leading-edge genes from the *REST* signature identified with GSEA in participant L110 and the CHP100-REST cell line in addition to *L1CAM, SNAP25, VGF, SYT4, DCAF11, GSDMD, GTF2H4, RING1, CHGA*.

### ChipSeq

The ChIP Atlas online data base (www.chipatlas.com) was interrogated for all ChIP seq experiments performed on REST using any method, and experiments performed in Ewing sarcoma cell lines pulling down EWSR1 using antibodies that bind to the N terminus (sc-28327 and sc-48404, 5 experiments total), and FLI1 using antibodies that bind to the C terminus (sc-356, ab15289, 12 experiments total).

### DepMap data analysis

DepMap cell-line CRISPR models were classified according to their REST mRNA expression (TPM) using Gaussian mixture modelling (https://depmap.org/portal/). Models containing different numbers of expression components were fitted and compared using the Bayesian Information Criterion (BIC), which balances model fit against model complexity. Gaussian mixture models containing between one and nine components were fitted to the distribution of REST expression across DepMap cell-line models, and a two-component equal-variance model produced the highest BIC and was therefore selected (Supplementary Figure 25). Each model was assigned to the component for which it had the highest posterior probability. This approach provided a data-driven classification of the models based on the observed REST-expression distribution rather than an arbitrarily selected expression threshold. Genome-wide CRISPR dependency data were then compared between REST-low and REST-high, and neuronal and non-Neuronal model based on log transformed expression from REST-Sig genes (see Figure 4d, Supplementary Figure 26 and 27). For the latter, a composite differentiation signature was constructed from 33 positively weighted genes, including 15 genes associated with the IGF-related programme and 18 REST-regulated neuronal genes, together with 5 negatively weighted IGF-associated genes. For each comparison, a Wilcoxon rank-sum test was used with Benjamini–Hochberg correction to assess whether Chronos dependency scores differed between the two groups.

### Cell viability assays

Linsitinib (Insight Biotechnology Ltd, UK), entinostat and SP2509 (Selleckchem.com Ltd, UK) were dissolved in sterile dimethyl sulfoxide (DMSO, ChemCruz, UK), according to the manufacturer’s instructions (10 mM). Adherent cells in the exponential phase of growth were seeded in 96-well plates at a density of 1-2000 cells per well, in complete medium, and were left to attach overnight. Dilutions of Linsitinib, entinostat and SP509 in the range of 0.1 nm to 10 μM, alone and in combination, were added to cells using a Corbett Research CAS-1200 liquid handling robot (Qiagen, UK). For Linsitinib, Etinostat and SP2509, plates were either assayed using Almar Blue following manufacturers instructions, or viable cells were assayed by adding CellTiter 96 Aqueous One Solution Cell Proliferation MTS reagent at 72 hrs (Promega, UK) and absorbance read at 570-600nm or 490nm respectively, using a SpectraMax M5 microplate reader (Molecular Devices, UK). Log dose–response curves were obtained by fitting a four-parameter logistic function to the data using the R package ‘drc’ (Ritz, 2015, R 3.6.1, R Foundation for Statistical Computing). Mean IC_50_ values were derived from at least two (STA-ET1) or three independent experiments (all other cell lines). Analyses of combinations of Linsitinib and SP2509 for drug interactions (synergy, antagonism or non-interaction) were performed using the R package ‘synergyfinder’. As with the data from doses of single inhibitors, the combined dose data were normalised to vehicle only controls and log dose-response curves were obtained using a four-parameter logistic function. Tests for additivity, antagonism and synergy were made using the R package ‘mixlow’, which uses a non-linear mixed-effects model, in combination with the Loewe index, and a procedure for estimating confidence intervals of this index (the ‘MixLow’ method ^86,87^). Synergism was defined as an inhibitor combination which resulted in a Loewe index equal to 0 and having a confidence interval > 1.

### Flow cytometry

Detection of L1CAM was performed using anti-CD171 (L1CAM)-PE (mouse clone 555, 1:10, 130-100-692, Miltenyi Biotec). Adherent cells were dissociated from flasks by treatment with TrypLE at 37 °C for 5 min, followed by centrifugation at 600 g for 5 min. Cells were resuspended in 295 µL of fresh medium and 5 µL of FLICA 660-VAD-FMK poly caspase inhibitor reagent (ImmunoChemistry Technologies, UK), diluted 1 in 5 from the supplied stock solution, were added. Active caspases were stained with the FLICA 660 by incubating cells at 37 °C, in the dark, for 15 min. Cells were washed in 2 mL of antibody labelling buffer (0.5% BSA in PBS), centrifuged at 600 g for 5 min, resuspended in 45 µL of the same buffer and were incubated, or not, with 5 µL of PE-labelled anti-L1CAM antibody for 10 min at 4 °C, in the dark. Cells were then washed with 1 mL of antibody labelling buffer, centrifuged at 600 g for 5 min, resuspended in 1 mL of the same buffer and fluorescent signals quantified using a FACSCalibur flow cytometer (BD, UK). Data (minimum 10,000 events) were acquired using CellQuest software (BD) and the FCS files were subsequently analysed using FlowJo (BD).

### Statistical methods

Bayesian trial statistical methods were as described. Overall and progression free survival were using Kaplan-Meier. Comparative and descriptive statistics (using PRISM) were used to analyse PET-CT EORTC responses based on SUV, plasma Linsitinib and IGF serum proteins. Analysis of biomarker imaging cumulative frequency plots was with non-parametric Wilcoxon rank-sum test to account for normalized tumour heterogeneity between baseline and treated cells tested at a two-sided 1% significance without adjustment of multiple testing. Otherwise, statistical analysis reported in the experimental methods and figure legends.

## Declarations

### Ethics approval and consent to participate

NCT02546544 (Phase II trial of Linsitinib (anti-IGF-1R/IR) in patients with relapsed/refractory EWing sarcoma: EUROSARC European Clinical Trials in Rare Sarcomas within an integrated translational trial network, ‘LINES’, ISRCTN94236001, EudraCT 2012-000616-28, EORTC 1225) is an international, multicenter, Phase II, open label, single arm, Bayesian adaptive designed, interventional, non-randomised trial of oral Linsitinib (anti-IGF-1R/IR) in patients with relapsed and/or refractory EWing Sarcoma. The trial was part of the EuroSarc integrated translational research programme (EU framework 7; European Clinical trials in Rare Sarcomas within an integrated translational trial network. 278742). Oxford University was the trial sponsor, and the Oxford Clinical Trials Research Unit (OCTRU, Centre for Statistics in Medicine) was the approved trials unit and the Oxford Cancer Clinical Trials Office (OCTO) acted as the coordinating office. The trial was approved by UK national research ethics committee (13/SC/0330) and ratified by ethical review boards of the participant sites across Europe. The trial recruitment commenced on the 5^th^ March 2014 and completed on the 15^th^ July 2016.

### Consent for publication

All authors and funders consent to publication of the manuscript. Participants who signed informed consent also consented for anonymised data communication through publications.

### Availability of data and materials

Upon confirmation of acceptance of publication, the anonymised genomics data (including all of the raw Fastq files) will be deposited in the Gene Expression Omnibus online repository (https://www.ncbi.nlm.nih.gov/geo/) where it will remain in the public domain. Anonymised data for the study is stored under current data protection legislation in Oxford University servers may be available on formal request.

### Author Contributions

ABH, HG, PCWH, and JYB secured EuroSarc FP7 funding and KS, PCWH for EuroBoNET FP6 pump priming. ABH, AvM and LB wrote the clinical study protocol. PD, LB, SL and ABH developed the statistical plan and performed Bayesian analysis. DJB, PD, CB, KB and ABH developed the primary endpoints. KB and CN performed PET-CT response analysis. CB, HY and SS performed confocal imaging and analysis. DJB, MM, RW, MS, HB-W, SB and IK developed and performed sequencing, cell biology and biomarker analysis. MM, DJB and RW performed CRISPR/Cas9 targeting and complementation. SP determined Linsitinib plasma concentrations. JF performed IGF protein analysis. AF and ABH led operational trial delivery. HG, EP, UD and JYB recruited and managed trial patients at EuroSarc centres. JB, EdA and PCWH performed pathology analysis. DS and OD provided the Ewing sarcoma RNA sequencing cohort, MS, SB and ABH performed gene signature analysis, and IK and ABH Chip-Seq analysis. ABH, DJB, MM, MS and RW wrote the manuscript and all authors commented on drafts.

## Acknowledgements

We thank participants, their families, nurses and clinical research teams who assisted with the study. We thank members of the EuroSarc and EuroBoNET EU framework consortia, Sharon Love (CSM, Oxford), Saskia Litere and Angélique Deleersnijder (EORTC) for valuable statistical discussions, Alison Noble (Image segmentation), Belen Moron-Flores and Paul Metz (cell culture), Joey Riepsaame (CRISPR), Dan McGowan (PET-CT), Roger Wilson (patient representative, SPAEN), Anne Francis and Lisa Poulton (OCTO), and the data monitoring committee (Penella Woll, Patrick Schöffski and Paolo Bruzzi).

