## Supplementary Figures for "Repressor element-1 silencing transcriptional repressor dependent anti-IR/IGF1R sensitivity in Ewing sarcoma"

**Supplementary Figure 1**
Demographic, clinical and diagnostic details of the participants of the LINES-EuroSarc clinical trial.

**Supplementary Figure 2**
Treatment received by each of the participants of the LINES-EuroSarc clinical trial.

**Supplementary Figure 3**
Summary of the toxicities reported for all participants of the LINES-EuroSarc clinical trial.

**Supplementary Figure 4**
Response evaluation of $^{18}$FDG PET-CT scans: Waterfall plots of lesions, radiology reviewers and per patient specific outcomes from $^{18}$FDG PET-CT scans in the LINES-EuroSarc trial.

**Supplementary Figure 5**
Confocal image cell segmentation and biomarker distribution analysis before and after exposure to linsitinib in LINES-EuroSarc tumour core samples.

**Supplementary Figure 6**
Longitudinal serum concentrations of Linsitinib relative to IGF1, IGF2, IGFBP1, IGFBP2, IGFBP3 and Insulin for all LINES-EuroSarc patients.

**Supplementary Figure 7**
Individual comparison of participant pharmacokinetic data, IGF levels and QTc measurements compared to treatment received in the LINES-EuroSarc trial.

**Supplementary Figure 8**
Kaplan-Meier plot of disease specific survival and progression free survival for all participants of the LINES-EuroSarc trial.

**Supplementary Figure 9**
A subset of REST target genes are de-repressed in EuroSarc-LINES tumour samples and EWS cell lines.

**Supplementary Figure 10**

### Supplementary Figures

Multi-panel imaging of beta-tubulin III in EuroSarc-LINES trial patient biopsies.

**Supplementary Figure 11**
Multi-panel imaging of SNAP25 in EuroSarc-LINES trial patient biopsies.

**Supplementary Figure 12**
Multi-panel imaging of Neurofilament M in the EuroSarc-LINES trial patient biopsies.

**Supplementary Figure 13**
Multi-panel imaging of L1CAM in the EuroSarc-LINES trial patient biopsies.

**Supplementary Figure 14**
Multi-panel imaging of Chromogranin A in EuroSarc-LINES trial patient biopsies.

**Supplementary Figure 15**
Multi-panel imaging of Ki67 in EuroSarc-LINES trial patient biopsies.

**Supplementary Figure 16**
Sashimi plots of REST splice variants obtained from RNAseq in all tumour biopsy samples from EuroSarc-LINES trial and EWS cell lines.

**Supplementary Figure 17**
REST209 expression in Ewing sarcoma (cell lines, tumours, PDX) and EWS-FLi1 Chip-Seq in Ewing sarcoma cell lines.

**Supplementary Figure 18**
Western blots of REST and pAKT in response of EWS cell lines to IGF ligand (IGF2) and MG132.

**Supplementary Figure 19**
Increased dosage of the Insulin-like growth factor 2 gene increases REST repression of transcription factor gene sets in murine embryos and NIH3T3 cells.

**Supplementary Figure 20**
CRISPR/ Cas9 targeting of REST in CHP-100 cell line.

**Supplementary Figure 21**
Heatmap of expression of the IGF dependent REST-Sig genes in CHP-100 REST modified cell lines.

**Supplementary Figure 22**
Heatmap of expression of the IGF dependent REST-Sig genes in Ewing cell lines

**Supplementary Figure 23**
REST-Sig Genesets of 622 EMBL-EBI cancer cell line expression data

**Supplementary Figure 24**
Chip-Seq plots of EWSR1, FLI1 and REST across dependent REST-Dig genes

**Supplementary Figure 25**
Gaussian mixture modelling of REST dependency across DepMap perturbation screens

**Supplementary Figure 26**

### Supplementary Figures

DepMap Chronos dependency scores for REST-high and REST-low expression

**Supplementary Figure 27**
DepMap Chronos dependency scores for composite neuronal (REST-Sig) and non-neuronal based expression signature

### Supplementary Figures

**a**

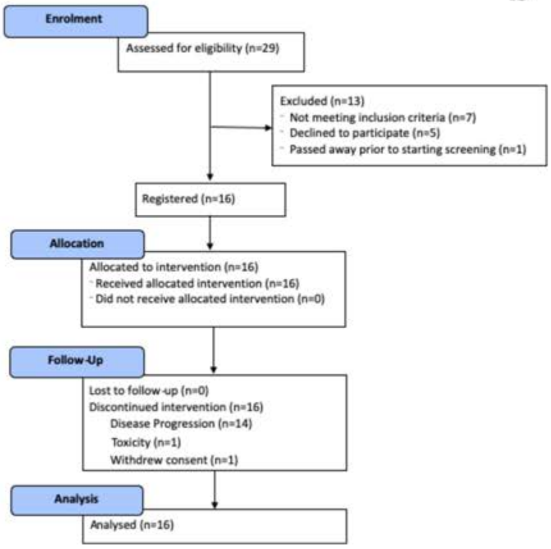

**b**

| | | | |
|---|---|---|---|
| **Total patients** | | **16** | |
| **Age (years)** | **Median (IQR)** | **26.3** | **(24.1,28.5)** |
| **Sex** | **Male** | **13** | **81%** |
| **Who performance status** | **0** | **5** | **31%** |
| | **1** | **7** | **44%** |
| | **2** | **4** | **25%** |
| **Histology/Cytological type** | **Ewing Sarcoma** | **16** | **100%** |
| **Primary site** | **Chest wall** | **4** | **25%** |
| | **Extra-osseous site** | **2** | **12%** |
| | **Lower extremity** | **3** | **19%** |
| | **Pelvis** | **5** | **31%** |
| | **Spine** | **1** | **6%** |
| | **Upper extremity** | **1** | **6%** |
| **Disease stage at screening** | **Metastatic** | **16** | **100%** |
| **Sites of metastases** | **Bone** | **3** | **19%** |
| | **Lung** | **11** | **69%** |
| | **Bone, Other** | **8** | **50%** |
| **Number of lines of previous treatment** | **Second line** | **1** | **6%** |
| | **Third line** | **1** | **6%** |
| | **> third line** | **14** | **88%** |
| **Time since most recent relapse/progression (days)** | **Median (IQR)** | **18** | **(12,39)** |
| | **Missing** | **1** | **6%** |
| **Prior radiotherapy** | | **13** | **81%** |
| **Prior chemotherapy** | | **16** | **100%** |
| **Prior surgery** | | **14** | **88%** |

**c**

| Participant | Gender | Age | Pathology Review[6] (H&E, FISH) | LINES Biopsy | Biopsy location | ES material confirmed (H&E, CD99, NKX2.2) | LINES Genomics RNA-Seq | PET-CT response |
|---|---|---|---|---|---|---|---|---|
| LN101 | F | 25 | SBRCT-ES | Pre | Right Buttock | Yes | *EWSR1::FEV*[3] e7-e3 | |
| | | | FISH+ | Post | No biopsy | | | PMD |
| LN102 | M | 24 | SBRCT-ES | Pre | Lung mass | Intestine in sample | *EWSR1::FLI1* e7-e6 | |
| | | | FISH+ | Post[2] | Lung mass | Yes | *EWSR1::FLI1*[3] e7-e6 | SMD |
| LN103 | M | 30 | SBRCT-ES | Pre | Abdominal mass | Yes | *EWSR1::FLI1*[3] e7-e5 | |
| | | | FISH+ | Post | No biopsy | | | PMD |
| LN104 | F | 28 | SBRCT-ES | Pre | Left adnexal mass | Yes | *EWSR1::FLI1* e7-e6 | |
| | | | No data[7] | Post | No biopsy | | | PMD |
| LN105 | M | 25 | SBRCT-ES | Pre | Chest wall mass (R) | Yes | *EWSR1::FLI1*[4] e9-e6 | |
| | | | RT-PCR+ | Post[2] | Chest wall mass (R) | Yes | *EWSR1::FLI1* e9-e6 | SMD |
| LN106 | M | 43 | SBRCT-ES | Pre | Retrosternal mass | CD99+ve cells | *EWSR1::FLI1* e9-e6 | |
| | | | No data[7] | Post | No biopsy | | | PMD |
| LN107 | M | 31 | SBRCT-ES | Pre | Retrocrural mass (R) | Yes | *EWSR1::FLI1*[3] e7-e6 | |
| | | | FISH+ | Post[2] | Retrocrural mass (R) | No | *EWSR1::FLI1* e7-e6 | SMD |
| LN108 | M | 27 | Negative H&E [5] | Pre | Bone biopsy lower limb | No | *No variant detected* | |
| | | | RT-PCR | Post[1] | Bone biopsy lower limb | CD99+ve cells | *No variant detected* | SMD |
| LN109 | M | 41 | SBRCT-ES | Pre | Soft tissue mass | Yes | *EWSR1::FLI1*[4] e10-e6 | |
| | | | RT-PCR+ | Post | No biopsy | | | PMD |
| LN110 | M | 31 | SBRCT-ES | Pre | Lung - core biopsy | Yes | *EWSR1::FLI1*[4] e7-e6 | |
| | | | RT-PCR+ | Post[2] | Lung - core biopsy | CD99+ve cells | *EWSR1::FLI1* e7-e6 | PMR |
| LN111 | M | 30 | Negative H&E [5] | Pre | Pelvic bone biopsy | Yes | *No variant detected* | |
| | | | FISH+ | Post[1] | Pelvic bone biopsy | Yes | *No variant detected* | SMD |
| LN112 | F | 28 | SBRCT-ES | Pre | Lung - core biopsy | Yes | *EWSR1::FLI1* e7-e6 | |
| | | | RT-PCR+ | Post | No biopsy | | | PMD |
| LN113 | M | 27 | SBRCT Atypical | Pre | Lung and Pleura (L) | Yes | *EWSR1::ERG*[3] e7-e7 | |
| | | | FISH+ | Post | No biopsy | | | PMD |
| LN114 | M | 24 | Negative H&E [5] | Pre | Rib biopsy | Yes | *No variant detected* | |
| | | | RT-PCR+ | Post[1] | Rib biopsy | No | *No variant detected* | PMD |
| LN115 | M | 51 | SBRCT-ES | Pre | Lung - vats | Yes | *EWSR1::FLI1*[3] e7-e6 | |
| | | | FISH+ | Post[1] | Lung - vats | Yes | *EWSR1::FLI1* e7-e6 | PMD |
| LN116 | M | 27 | SBRCT-ES | Pre | Lung - vats | Yes | *EWSR1::FLI1*[4] e7-e6 | |
| | | | RT-PCR+ | Post[2] | Lung - vats | Yes | *EWSR1::FLI1* e7-e6 | SMD |

1. Post-treatment biopsy samples were obtained Cycle 1 Day 17
2. Post-treatment biopsy samples were obtained Cycle 2 Day 3
3. Fusion genes identified by RNA-Seq were confirmed in pre-trial diagnostic reports by FISH
4. Fusion genes identified by RNA-Seq were confirmed in pre-trial diagnostic reports by RT-PCR
5. H and E blocks for pathology review contained no visible tumour
6. Pathologists: Judith Bovée (Leiden), Pancras Hogendoorn (Leiden) and Enrique de Álava (Seville).
7. No formal source data provided for FISH or RT-PCR

Abbreviations: SBRCT = Small Blue Round Cell Tumour, H&E = Haematoxylin and Eosin, ES = Ewing Sarcoma, PMD = progressive metabolic disease, SMD = stable metabolic disease, PMR = partial metabolic response.

### Supplementary Figures

#### Supplementary Figure 1

##### Demographic, clinical and diagnostic details of the participants of the LINES-EuroSarc clinical trial

**a**. Consort flow diagram of study participants, with 16 out of 29 assessed for eligibility and entered into the trial. 14 patients discontinued because of disease progression, a further 1 due to toxicity and 1 due to with drawl of consent. **b**. Demographic and clinical characteristics of the 16 patients that entered the study. Participants were predominantly male with metastatic disease and had been extensively pre-treated. **c**. Details of the participant biopsies, biopsy location, pathological and diagnostic genomic translocation. Included are the PET-CT responses (see Figure 1) with progressive metabolic disease response (PMD=9), stable metabolic disease response (SMD=6) and partial metabolic disease response (PaMD=1). Note that EWS diagnosis was confirmed from one core biopsy, and was separate from the cores used for RNA-Seq or biomarker localisation. Where pathological cores were non-diagnostic, this did not exclude inclusion if alternative cores contained EWS material.

### Supplementary Figures

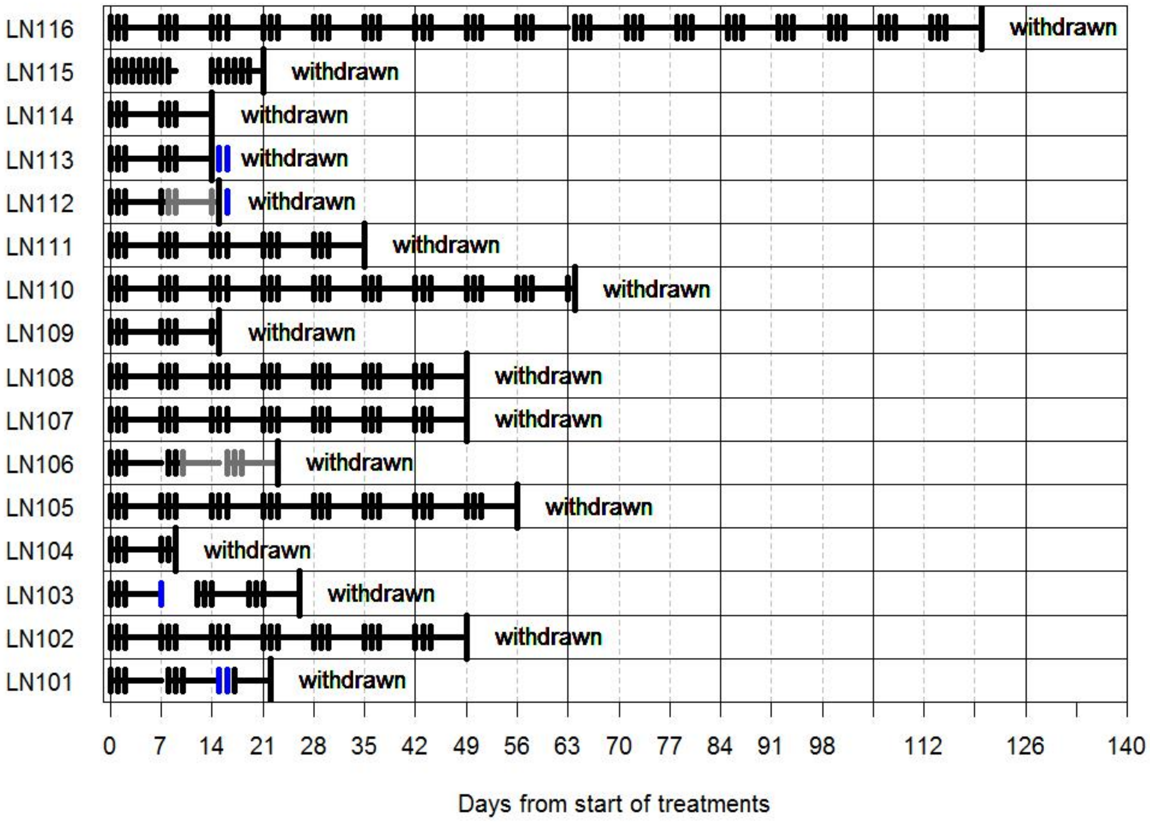

**Supplementary Figure 2**

**Treatment received by each of the participants of the LINES-EuroSarc clinical trial**
The schedule of treatment with Linsitinib was three days of administration at 600mg per day, followed by 4 days recovery. Participants recorded a diary verified by trial staff. Black and blue bars indicate full and missed doses, respectively. Note participant LN115 intentially overdosed themselves.

### Supplementary Figures

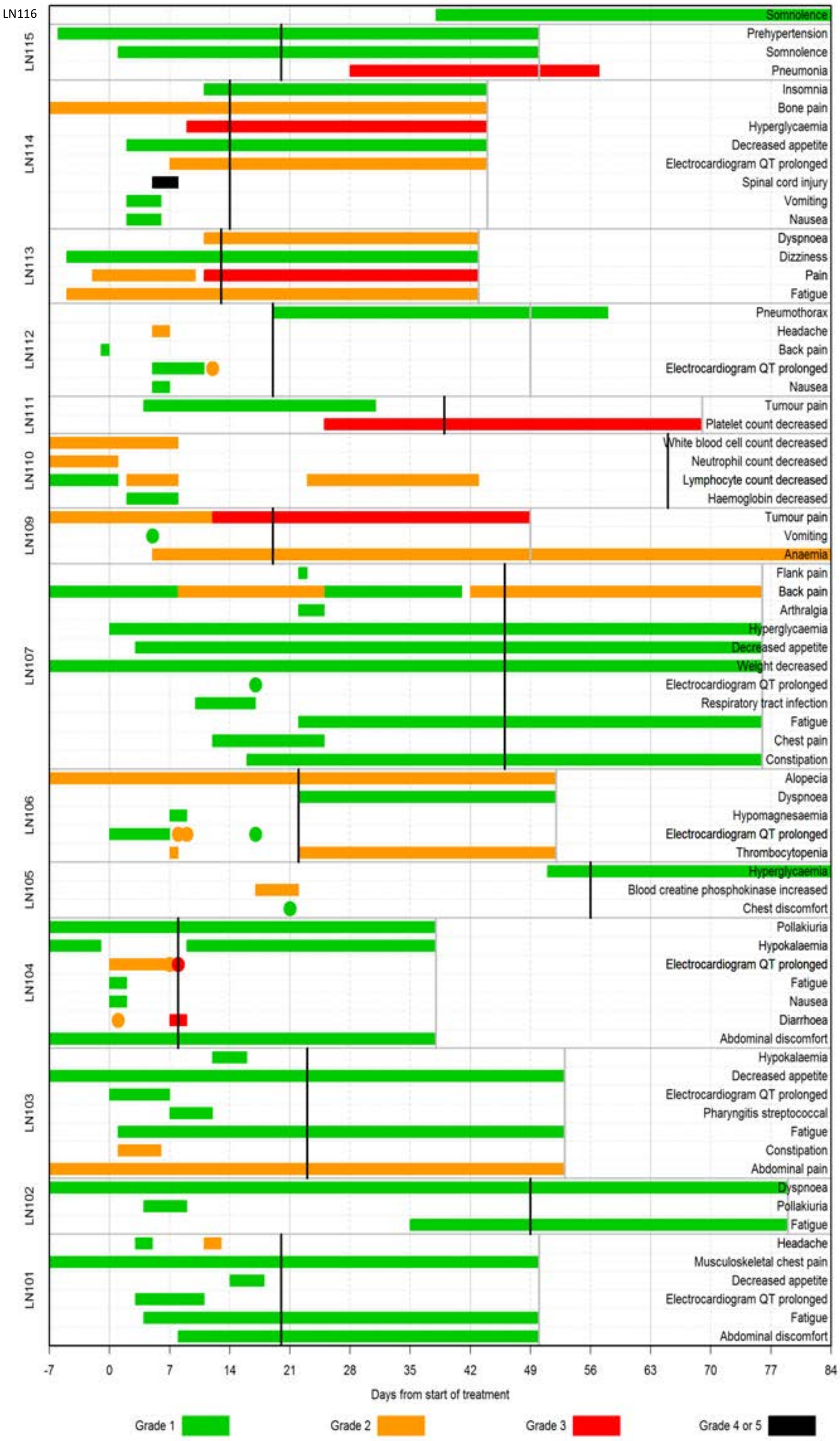

**Supplementary Figure 3**

**Summary of the toxicities reported for all participants of the LINES-EuroSarc clinical trial**
Chronological recorded occurrence of Grade 1-4 toxicities for all participants (CTCAE v4.0). The Grade 4 toxicity of spinal cord injury was disease related. SAE’s are reported in Supplementary Table 2.

### Supplementary Figures

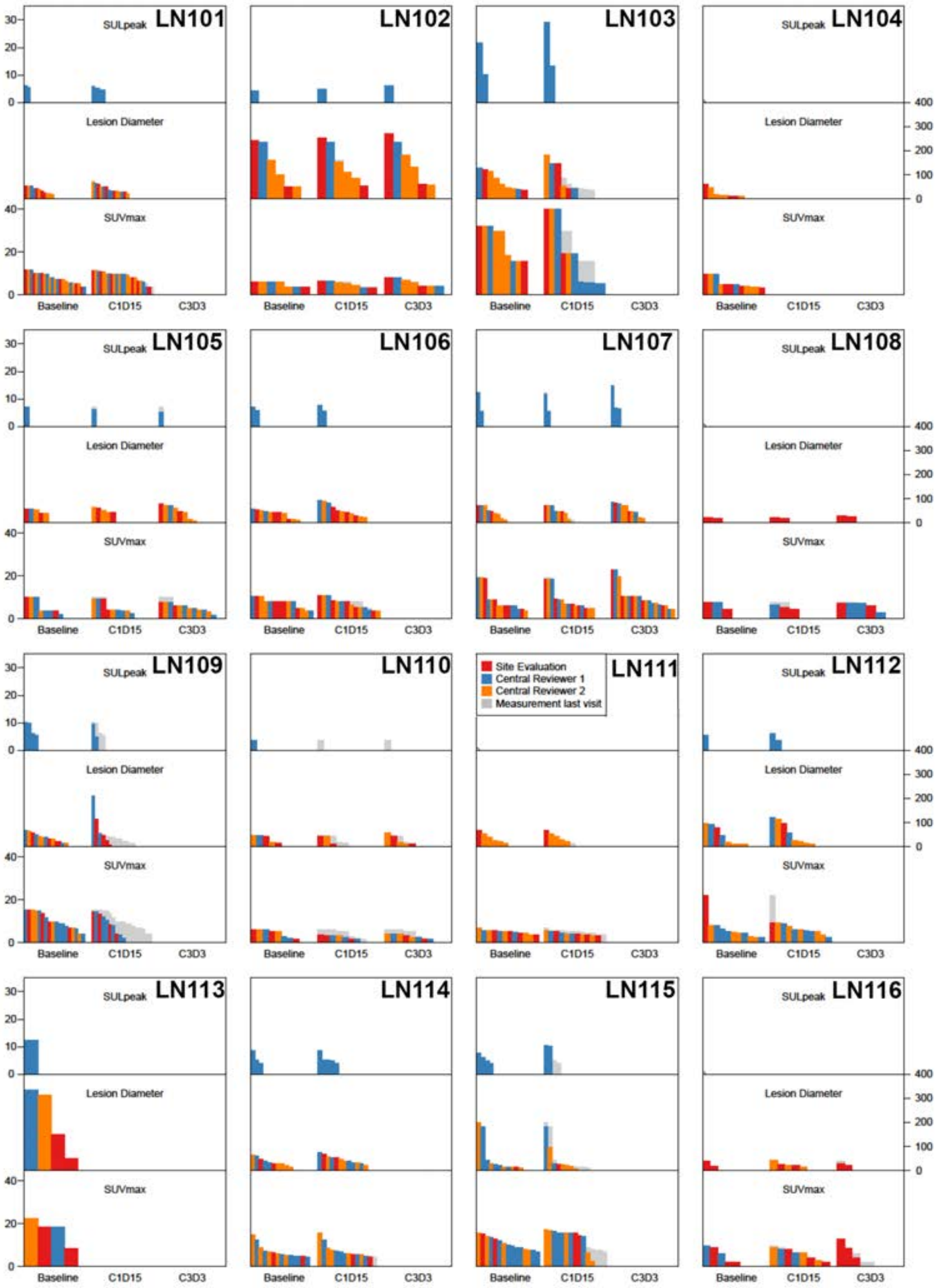

**Supplementary Figure 4**

**Response evaluation of $^{18}$FDG PET-CT scans: Waterfall plots of lesions, radiology reviewers and per patient specific outcomes from $^{18}$FDG PET-CT scans in the LINES-EuroSarc trial.**

Panel waterfall plots for each patient with separate colours denoted for each reviewer for lesion diameter, SULpeak where available and SUVmax. Grey region mask for baseline results incorporated for ease of comparison with Cycle 1, day 15 (C1D15) and Cycle 3, day 3 (C3D3) imaging where performed. Note the heterogeneity of responses in some patients based on SUVmax, for example with LN109 showing evidence of metabolic response in some lesions, yet progressed overall because of non-target progression and high SUVmax new lesions.

### Supplementary Figures

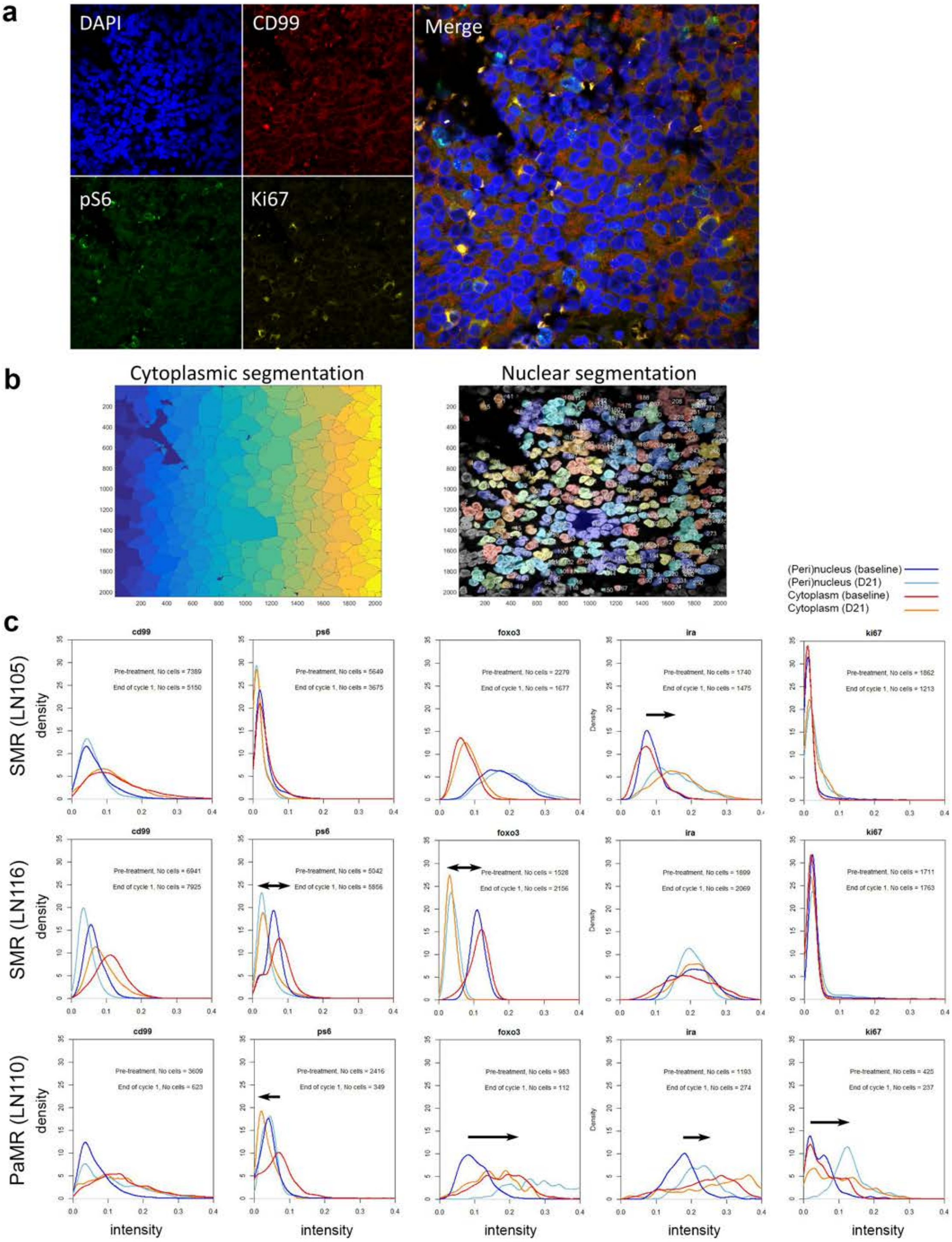

#### Supplementary Figure 5

**Confocal image cell segmentation and biomarker distribution analysis before and after exposure to linsitinib in LINES-EuroSarc tumour core samples.**

**a.** Confocal imaging of EWS tumour core sample with labelling of DAPI (nucleus), CD99 (ES cells), pS6 (Akt/mTOR pathway) and Ki67 (proliferating cells). Co-localisation shown with the merge function. **b.** Segmentation of cytoplasm (left image) of each cell in the image in **a**. using CD99 and Voroni watershed methods (see Bühnemann et al. 2014: https://doi.org/10.1371/journal.pone.0107105). Each corresponding nucleus is also segmented using DAPI and a level-sets algorithm, to generate masks that demarcate location of biomarker immunofluorescent signal. **c**. Cumulative frequency plots (normalised and non-dimensional) of biomarker signals in the peri(nucleus) and cytoplasm of thousands of cells from multiple images comparing examples of non-responding stable metabolic response (SMR, LN105 and LN116) with the partial metabolic responder (PaMR, LN110) before (baseline) and after exposure to linsitinib. In LN105, there is little if any change in distribution of either CD99, pS6, FOXO3, Insulin receptor isoform a (IRa) or Ki76. In LN116, also classified as a stable response, there appeared a reduction in CD99 post treatment, but no convincing changes to other biomarkers such as ki67. In the PaMR case (LN110) there appeared reduction in cytoplasmic pS6, a shift in distribution of nuclear FOXO3 to the right and to some extent Ira also, but with more marked shift in distribution of ki67 indicating an increased nuclear labelling. Note this is observational data consistent with signalling pathway alteration in the responder sample.

### Supplementary Figures

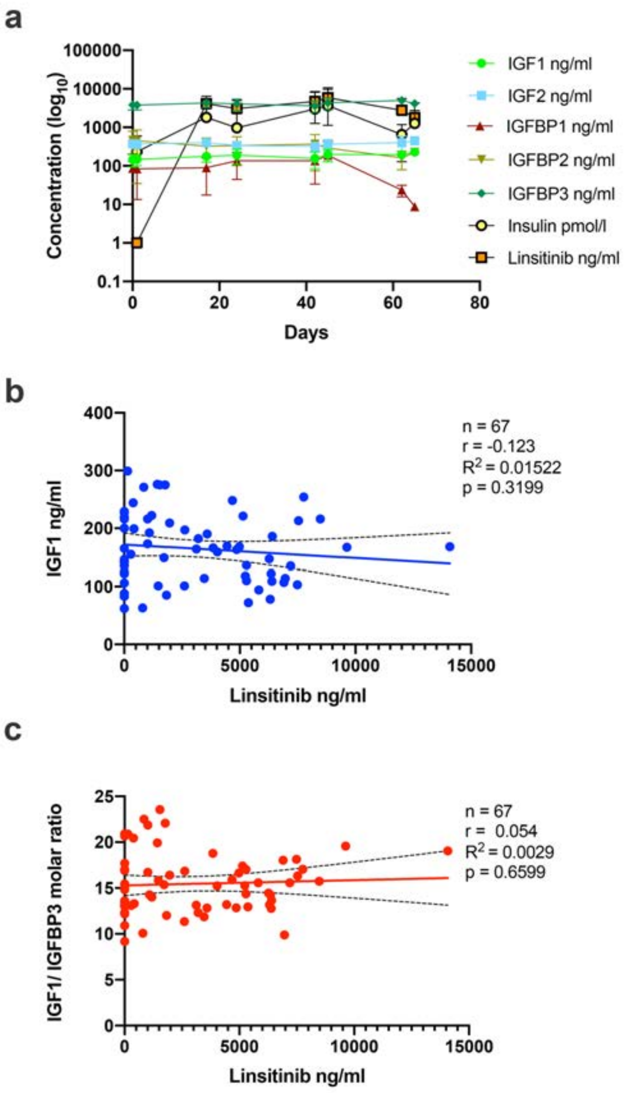

#### Supplementary Figure 6

**Longitudinal serum concentrations of Linsitinib relative to IGF1, IGF2, IGFBP1, IGFBP2, IGFBP3 and Insulin for all LINES-EuroSarc patients.**

**a**. Log scale serum concentrations of linistinib at day 0, prior to administration were <1ng/ml, and at subsequent protocol time points (days) for blood sampling across all patients (n=16) relative to IGF1, IGF2, IGFBP3, IGFBP2, IGFBP3 and insulin at the same time. Mean values ± SD. **b**. Evaluation of potential correlation of serum IGF1 (ng/ml) with linsitinib concentrations (ng/ml) in all patient samples (n=67). There is a non-significant negative correlation based on Pearson correlation (r=-0.123) compatible with the simple linear regression plot shown (line of best fit with 95% confidence intervals, $R^2$=0.01522). **c**. Evaluation of potential correlation of serum IGF1/ IGFBP3 molar ratio as a marker of IGF1 bioavailability against linsitinib concentrations (ng/ml) in all patient samples (n=67). Molar ratio = [IGF1 ng/ml x 0.1307]/[IGFBP3 ng/ml x 0.03478] * 100. There is a non-significant correlation based on Pearson correlation (r=0.054) compatible with the simple linear regression plot shown (line of best fit with 95% confidence intervals, $R^2$=0.0029).

### Supplementary Figures

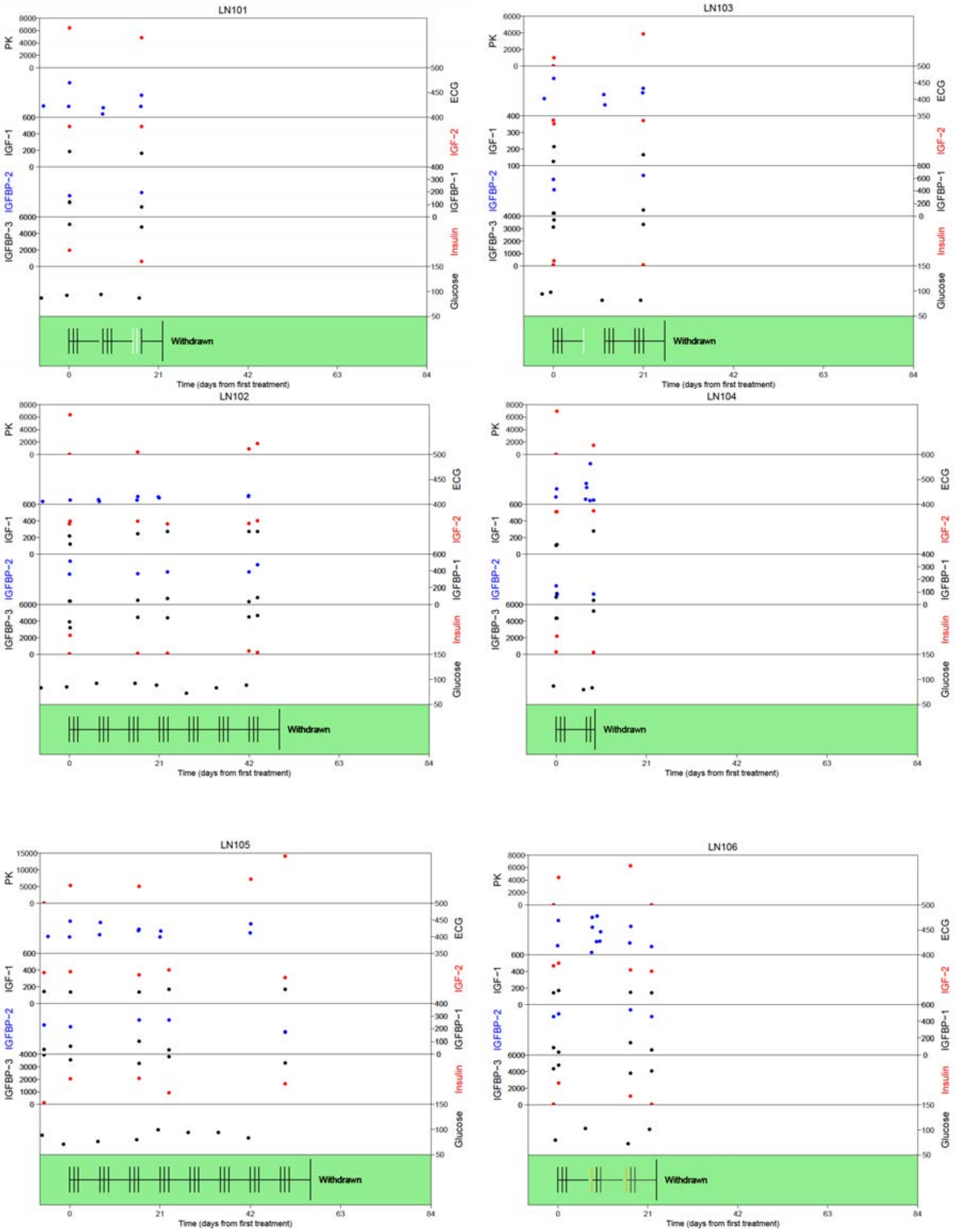

### Supplementary Figures

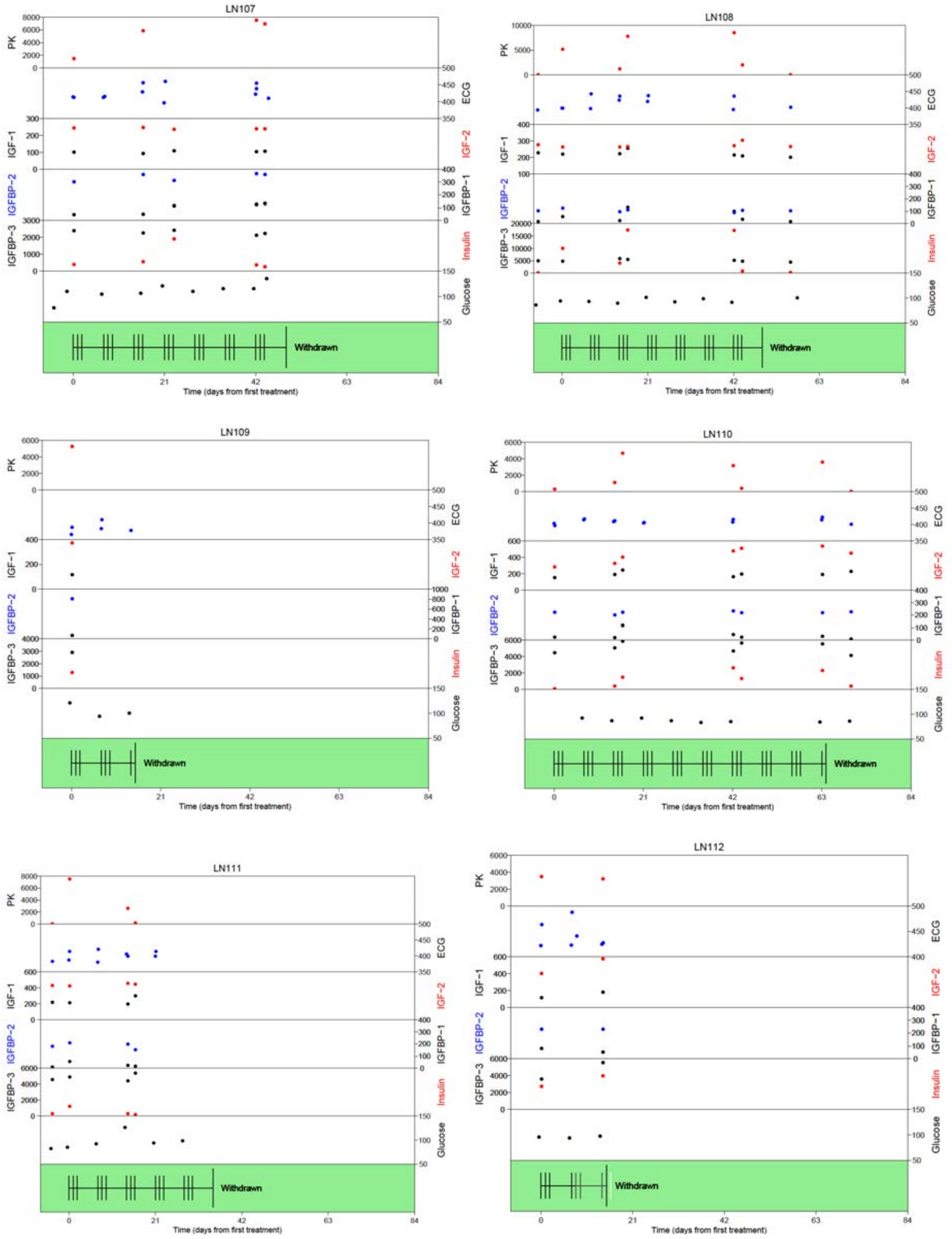

### Supplementary Figures

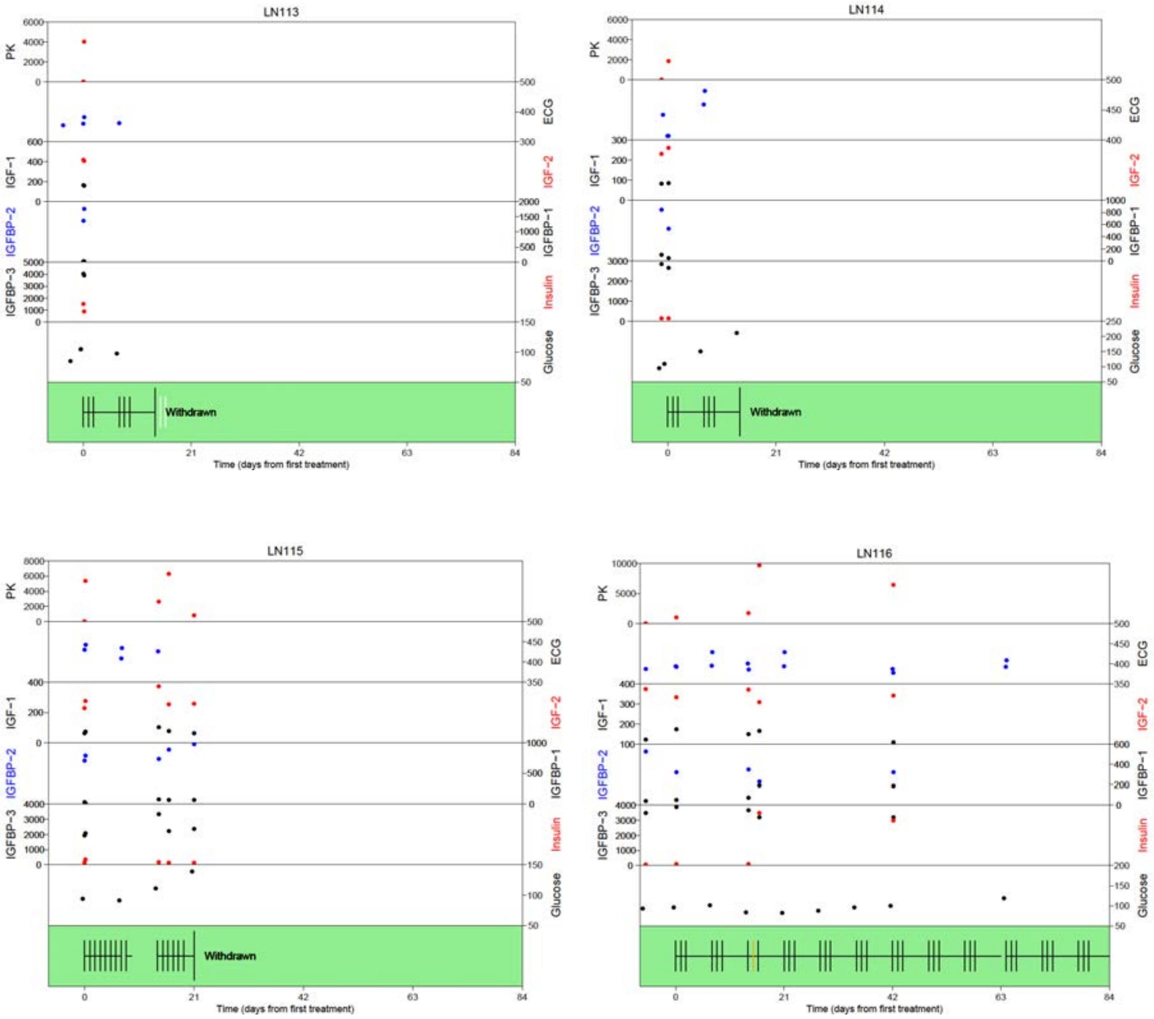

**Supplementary Figure 7**

**Individual comparison of participant pharmacokinetic data, IGF levels and QTc measurements compared to treatment received in the LINES-EuroSarc trial.**

Per participant summary of absolute data values for Linistinib administration relative to drug levels, IGF biomarkers including glucose and ECG QTc interval.

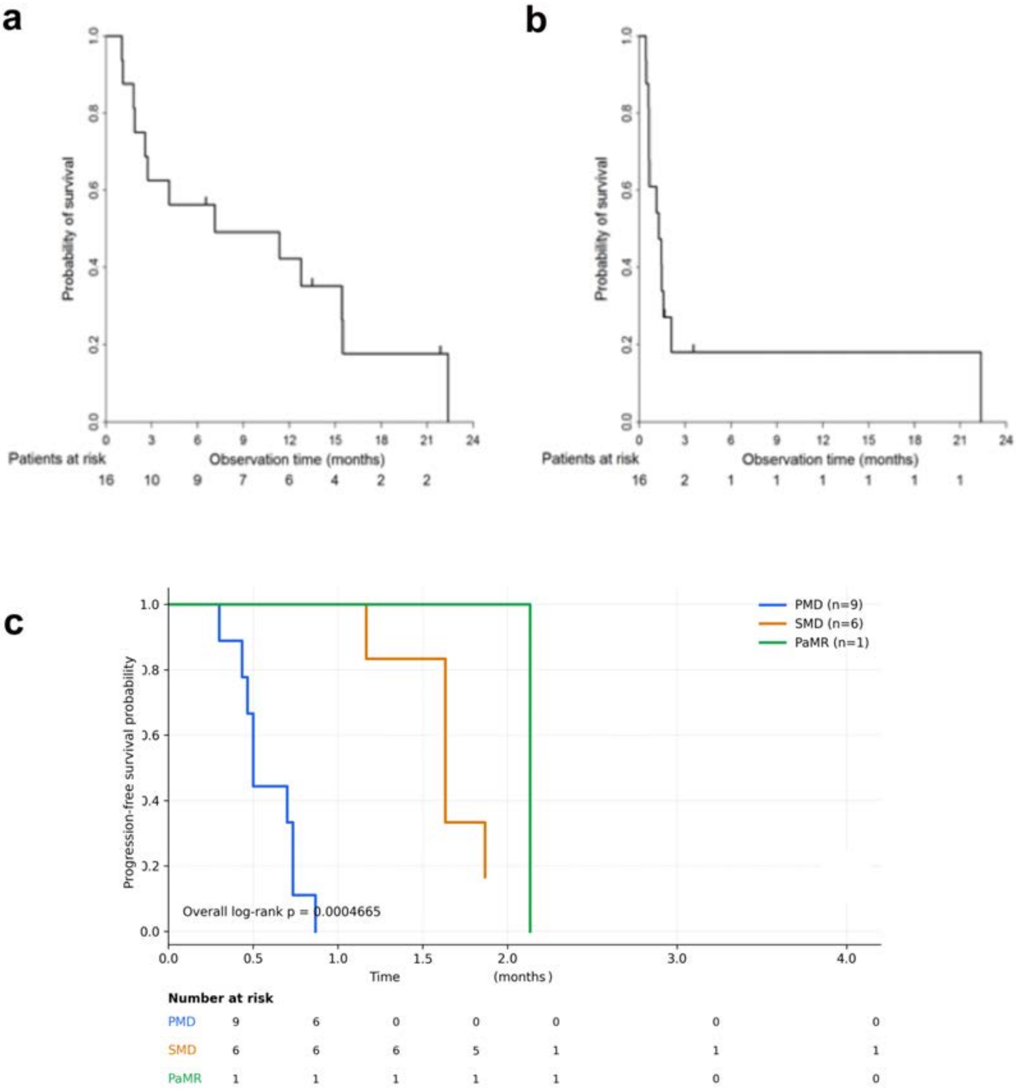

#### Supplementary Figure 8

**Kaplan-Meier plot of disease specific survival (a) and progression free survival (b) for all participants of the LINES-EuroSarc trial.**

**a.** Only 3 of 16 patients were alive at the end of the study, with all deaths attributed to disease and to no other causes, meaning that DSS and overall survival (OS) were the same. This result is consistent with the advanced ES disease of trial participants. The median OS/DSS (left) was 7.13 months (CI 2.56, undefined). **b**. The median PFS (right, also shown in Figure 1g) was 1.28 months (CI 0.657, undefined). **c.** Kaplan–Meier analysis demonstrated significantly different overall survival distributions among the PMD, SMD and PaMR sub-groups (log-rank $P = 0.00047$). Median progression free survival was 0.5 months in PMD, 1.63 months in SMD and 2.1 months in PaMR. Pairwise analysis demonstrated significantly shorter survival in PMD compared with SMD (unadjusted log-rank $P = 0.000264$). These findings should be considered exploratory because of the small cohort size.

### Supplementary Figures

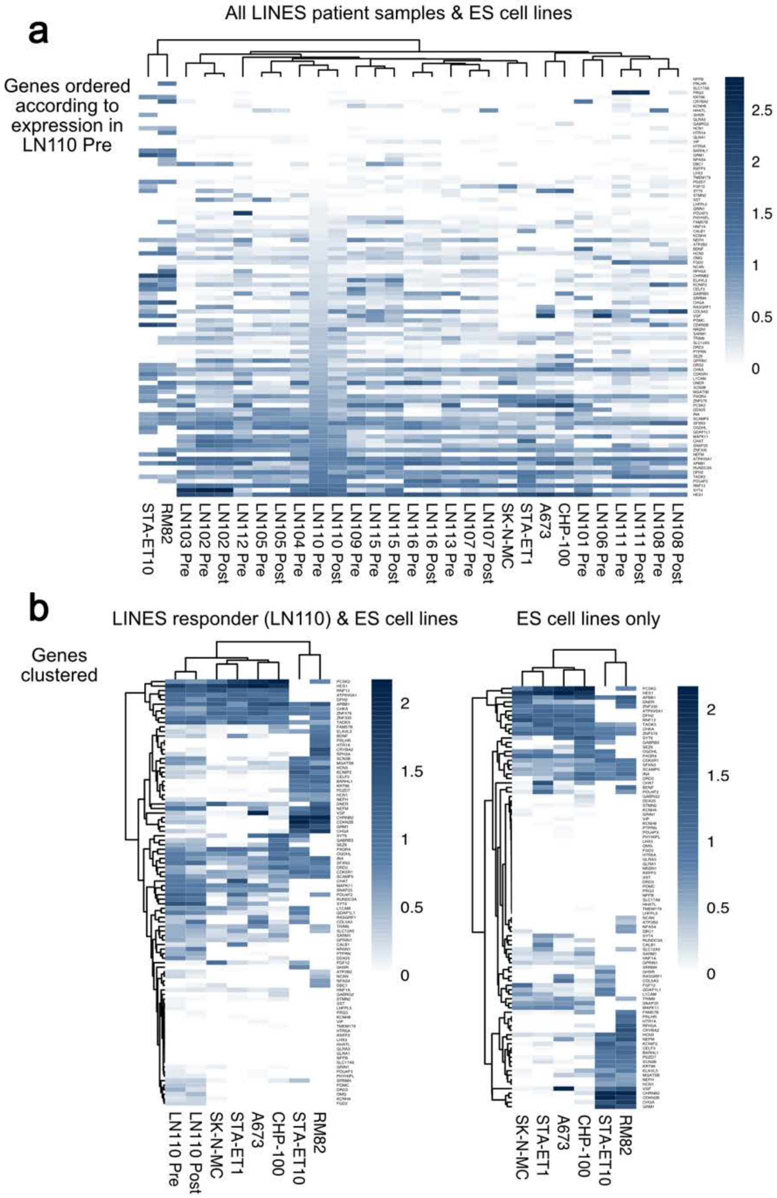

**Supplementary Figure 9**

**A subset of REST target genes are de-repressed in EuroSarc-LINES tumour samples and EWS cell lines.**

**a**. Heatmap of expression of REST target genes in the curated MSigDB NRSF_01 gene set. Genes are ordered according to their expression in the responding patient’s pre-treatment tumour sample (LN110 Pre) from completely repressed (no expression, top of upper heatmap) to de-repressed (high expression, bottom of upper heatmap and lower heatmap). A total of 68 out of 83 REST target genes were de-repressed in the LN110 pre-treatment sample (upper heatmap). Patient samples were clustered using hierarchical clustering, with a complete linkage method, to identify tumour samples in which expression of REST target genes was similar (dendrograms). Patient tumours could be stratified into two major clades those clustering with the responder, LN110, having more de-repressed REST target genes in common with the pre-treatment LN110 sample than tumours in the other major clade. b. Dendograms of the responder LN110 samples with and without ES cell lines comparisons. Colour density represent $Log_{10}$ (fragments per kilobase per million mapped reads + 1) expression values. All samples have EWSR1-FLI1 except RM82 and LN113 have EWSR1-ERG fusion genes, and STA-ET10 and LN101 have EWSR1-FEV1 fusion genes.

### Supplementary Figures

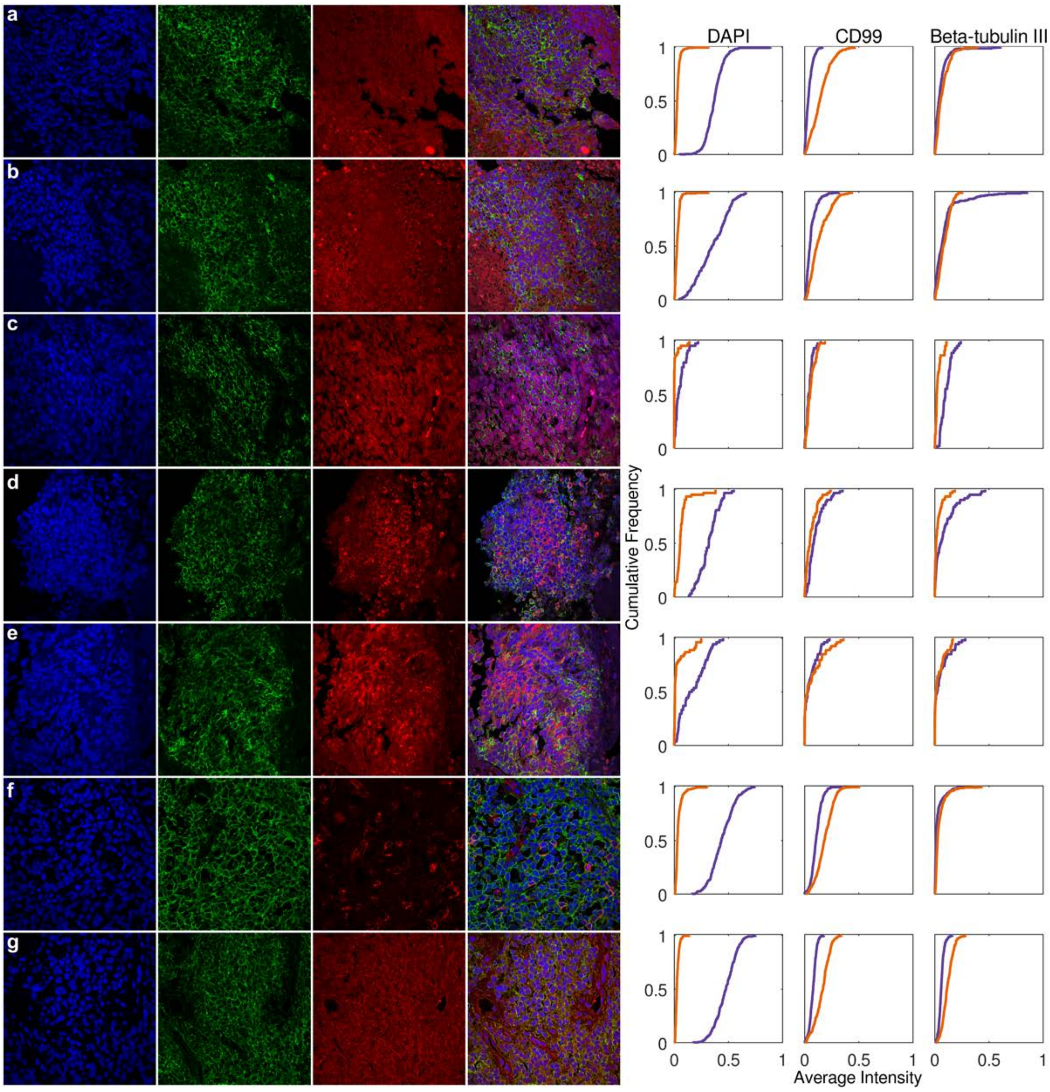

#### Supplementary Figure 10

**Multi-panel imaging of beta-tubulin III in EuroSarc-LINES trial patient biopsies.**
Representative images and cumulative image analysis of a minimum of 750 segmented cells per sample as reported in Figure 2d. Vertical panel stained blue= DAPI nuclear DNA marker, vertical panel stained green/yellow= CD99 cytoplasmic marker, vertical panel stained red= biomarker. Right hand graphs display cumulative frequency plots of the biomarker is the cytoplasm (red) or (peri)nuclear segmented regions. DAPI is predominantly nuclear and CD99 is predominantly cytoplasmic, with beta-tubulin III across both regions. **a**. LN101, **b**. LN103, **c**. LN104, **d**. LN109, **e.** LN110, **f**. LN115 and **g**. LN116.

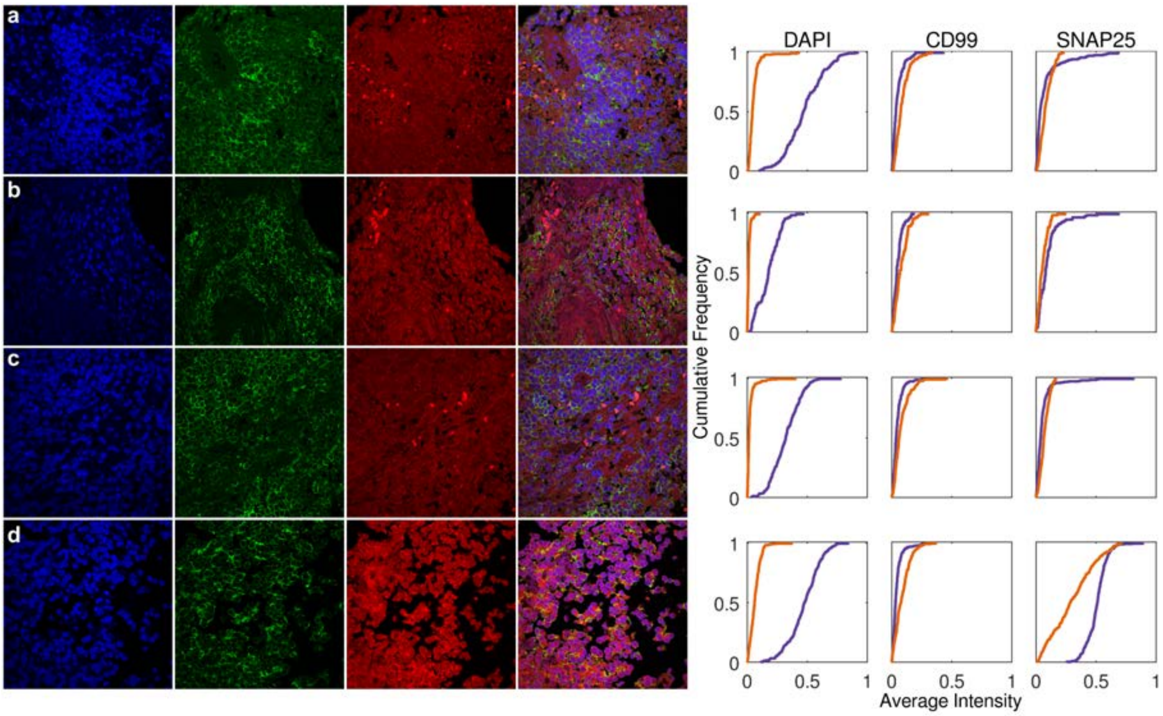

**Supplementary Figure 11**

**Multi-panel imaging of SNAP25 in EuroSarc-LINES trial patient biopsies.**

Biomarker distribution as described in the legend for supplementary Figure 10. DAPI is predominantly nuclear and CD99 is predominantly cytoplasmic, with SNAP25 across both regions and higher in d. **a**. LN103, **b**. LN104, **c**. LN109, **d**. LN110.

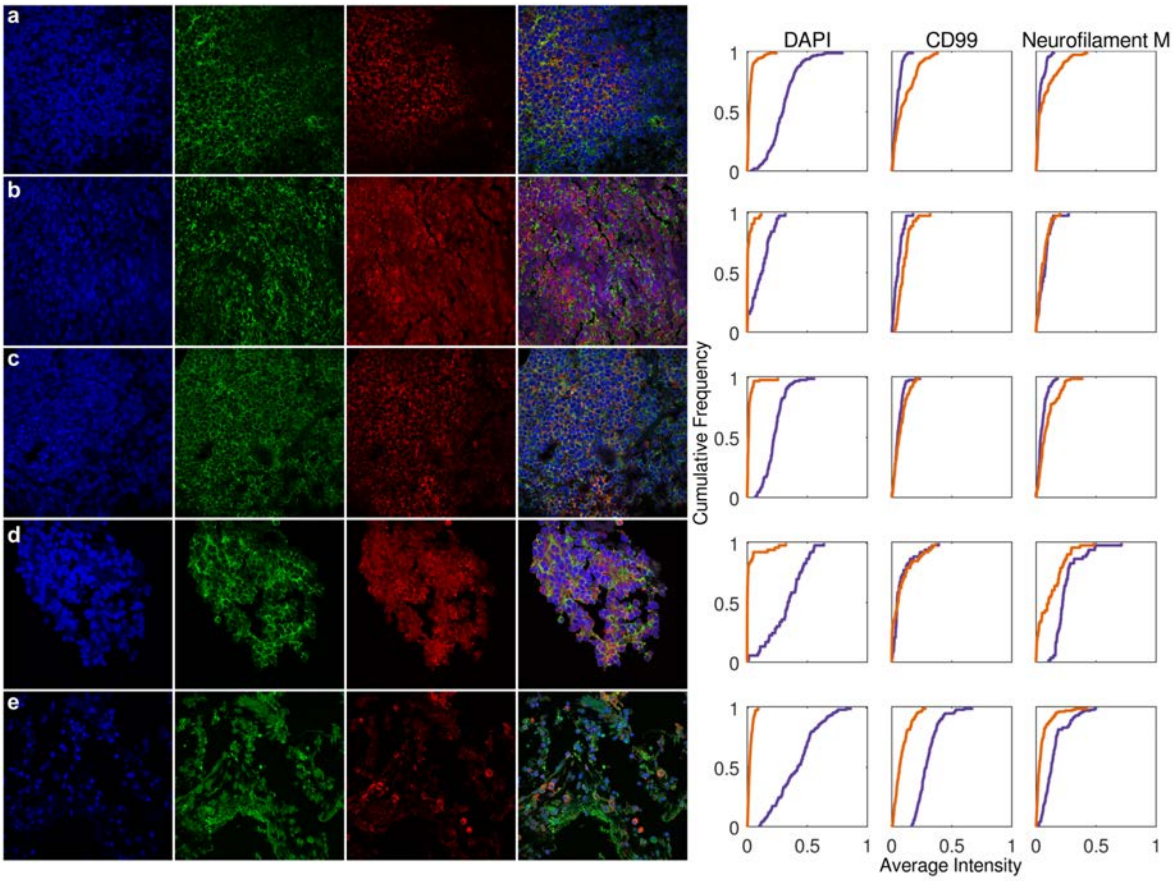

**Supplementary Figure 12**

**Multi-panel imaging of Neurofilament M in the EuroSarc-LINES trial patient biopsies.**
Biomarker distribution as described in the legend for supplementary Figure 10. DAPI is predominantly nuclear and CD99 is predominantly cytoplasmic, with Neurofilament M across both regions and higher in d. **a**. LN103, **b**. LN104, **c.** LN109, **d**. LN110, **e.** LN111.

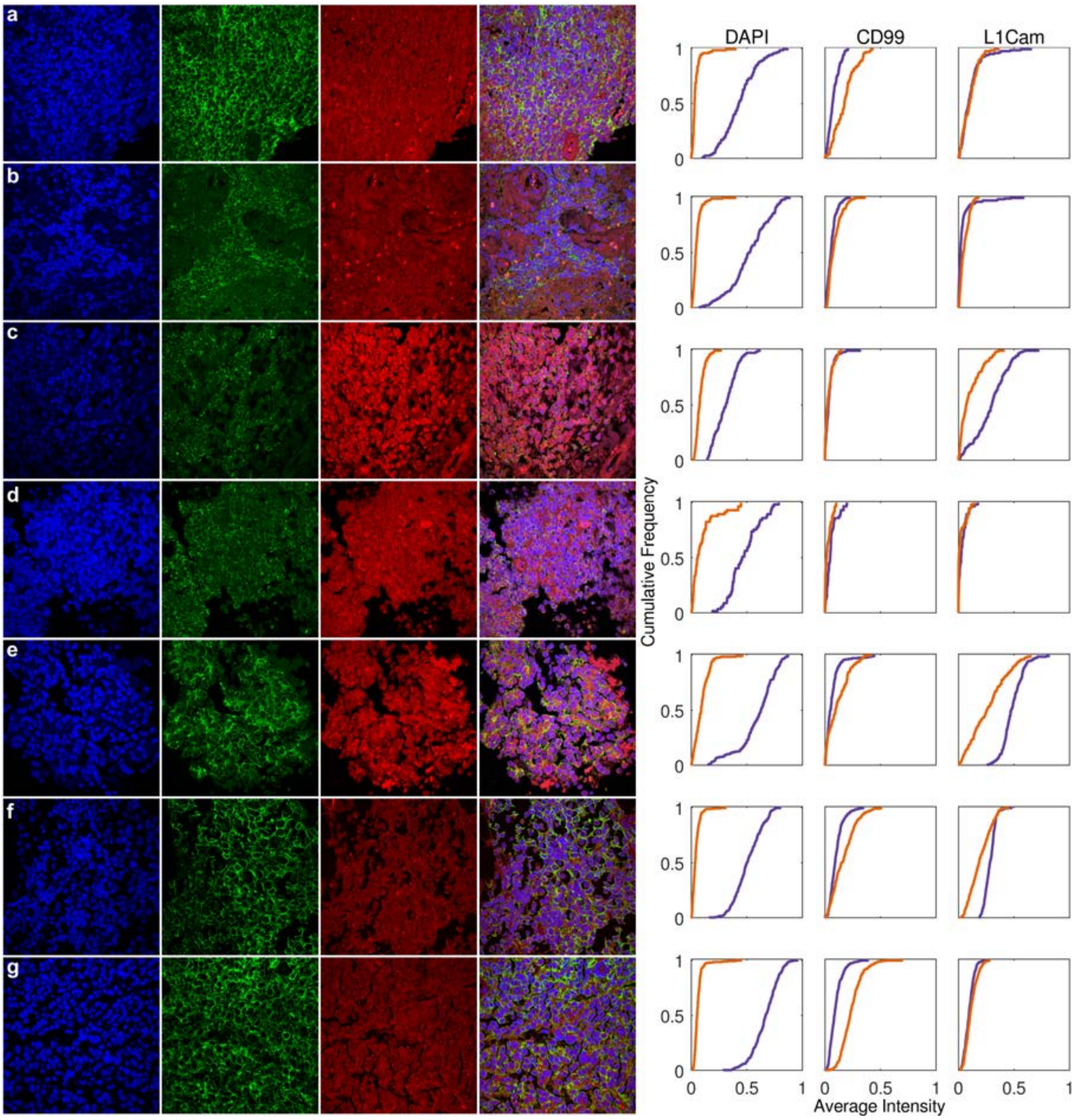

**Supplementary Figure 13**

**Multi-panel imaging of L1CAM in the EuroSarc-LINES trial patient biopsies.**

Biomarker distribution as described in the legend for supplementary Figure 10. DAPI is predominantly nuclear and CD99 is predominantly cytoplasmic, with L1CAM across both regions and higher in c. and e. **a**. LN101, **b**. LN103, **c**. LN104, **d**. LN109, **e**. LN110, **f**. LN115 and **g**. LN116.

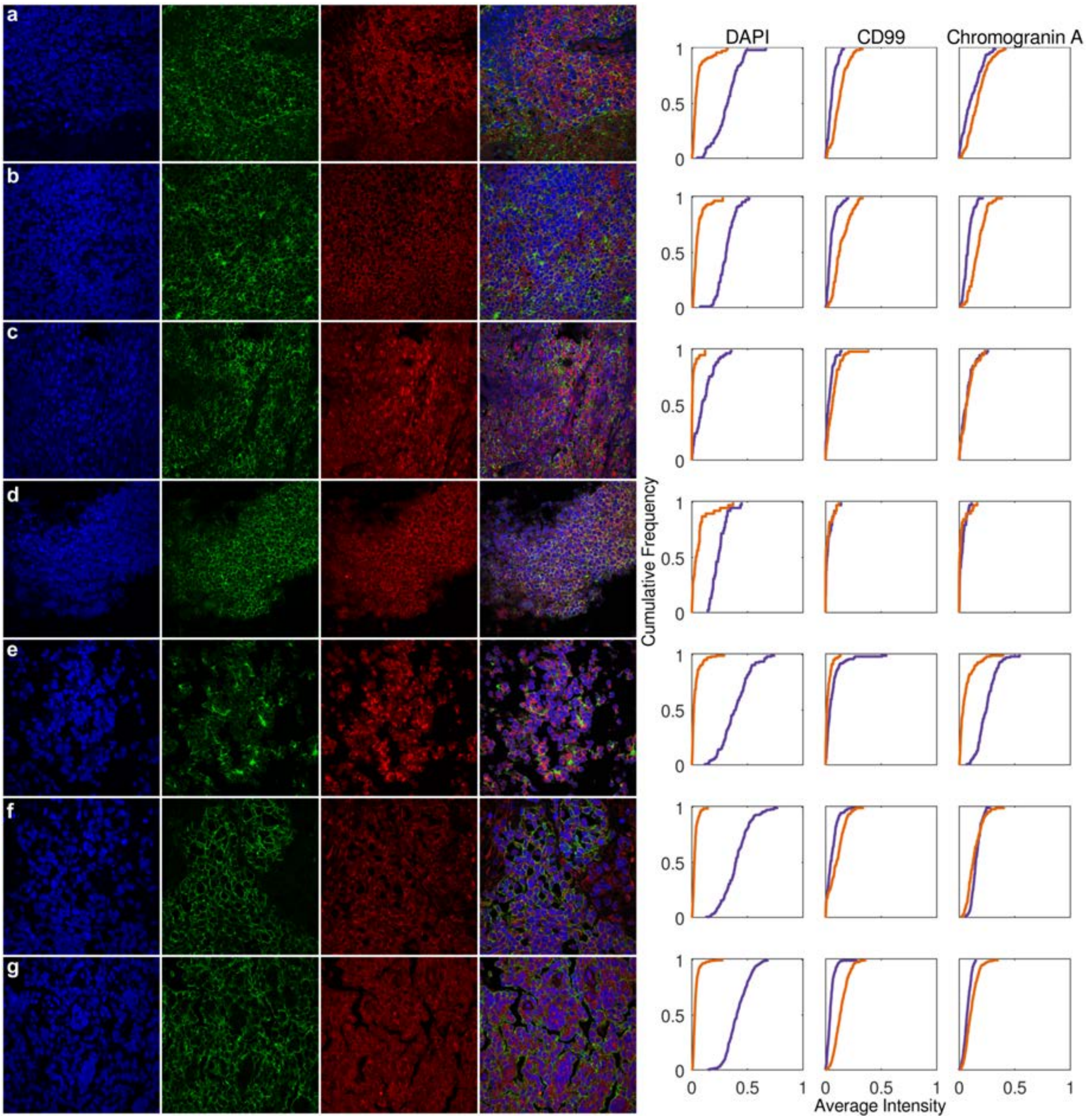

**Supplementary Figure 14**

**Multi-panel imaging of Chromogranin A in EuroSarc-LINES trial patient biopsies.**

Biomarker distribution as described in the legend for supplementary Figure 10. DAPI is predominantly nuclear and CD99 is predominantly cytoplasmic, with Chromogranin A across both regions and higher e. **a**. LN101, **b**. LN103, **c**. LN104, **d**. LN109, **e**. LN110, **f**. LN115 and **g**. LN116.

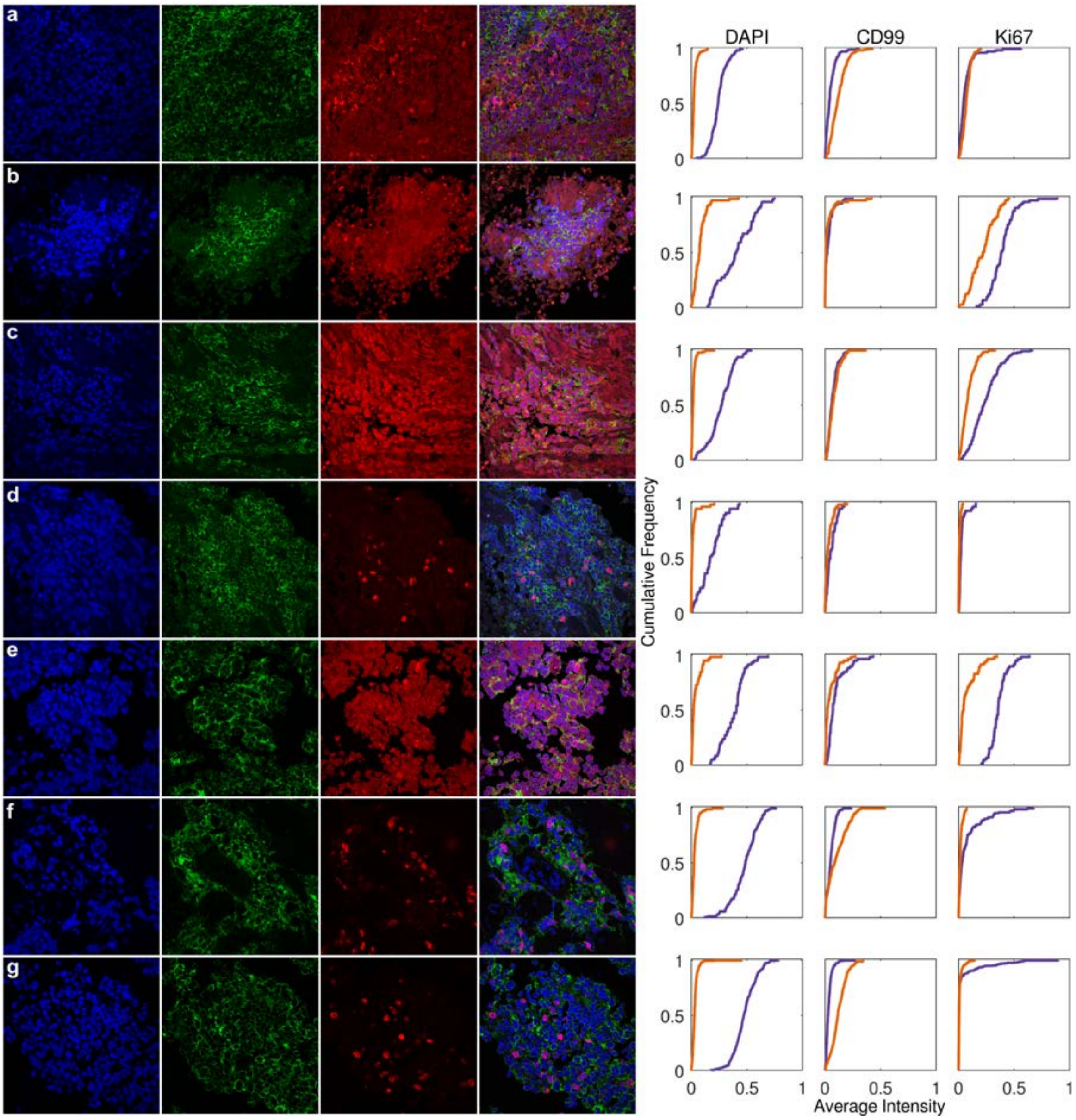

**Supplementary Figure 15**

**Multi-panel imaging of Ki67 in the EuroSarc-LINES trial patient biopsies.**

Biomarker distribution as described in the legend for supplementary Figure 10. DAPI is predominantly nuclear and CD99 is predominantly cytoplasmic, with Ki67 across (peri)nuclear regions and higher in b., c. and e. **a**. LN101, **b**. LN103, **c**. LN104, **d**. LN109, **e**. LN110, **f**. LN115 and **g**. LN116.

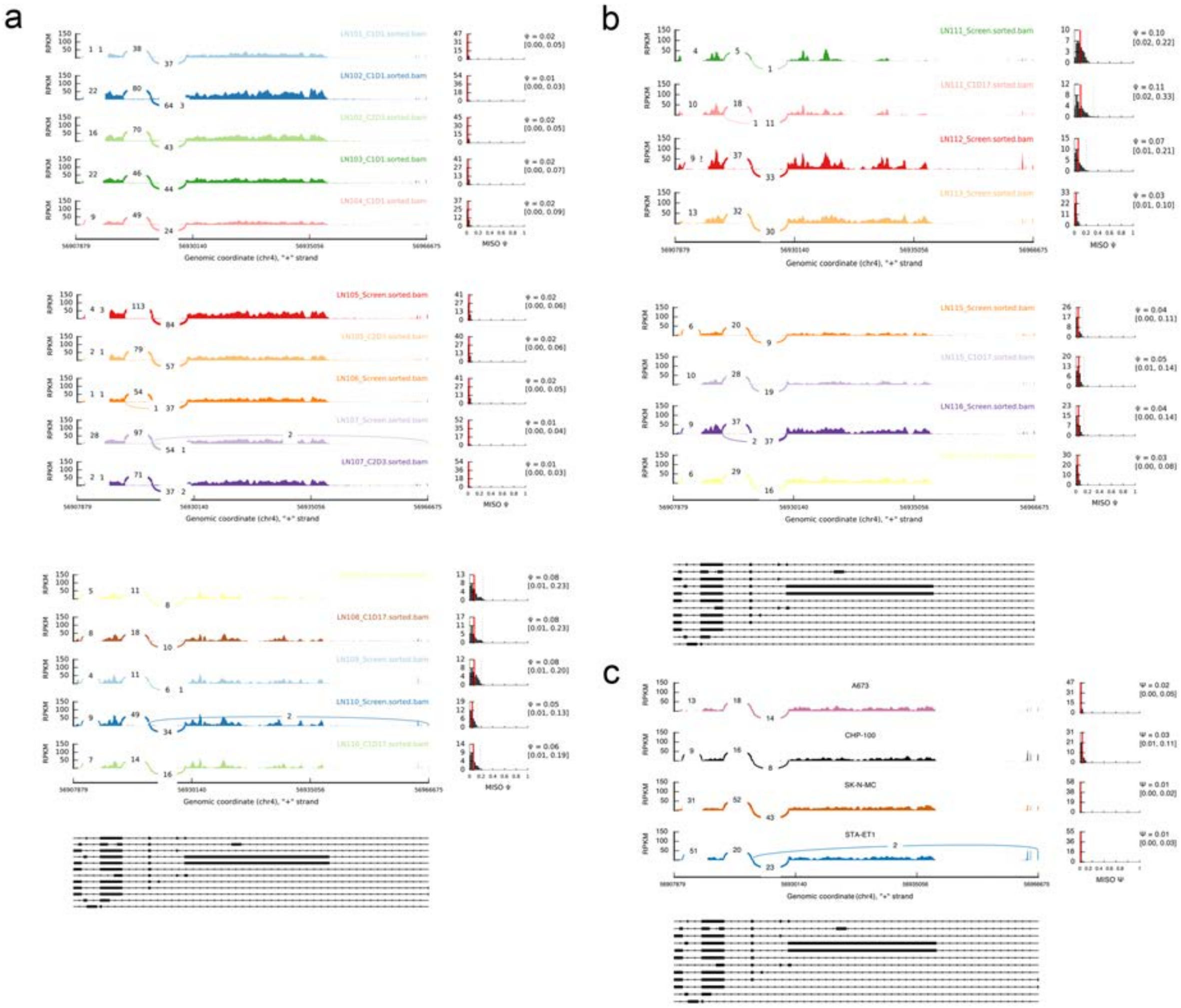

#### Supplementary Figure 16

**Sashimi plots of REST splice variants obtained from RNAseq data in all tumour biopsy samples from EuroSarc-LINES trial and EWS cell lines.**

As for Figure 2e, *REST209* alternative spliced transcript in which exon 4, encoding the C-terminal unfolded region and C-terminal repressor domain, is skipped and replaced by the short alternate last exon, exon 5. *REST209* retains 5 of 9 zinc fingers but loses C-terminal repressor and degron sites and is expressed in the metabolic responder to linistinib (LN110) compared with participants in **a**. LN101-9, **b**. LN111-16 and **c.** ES cell lines A673, CHP-100, SK-N-MC and STA-ET1.

a

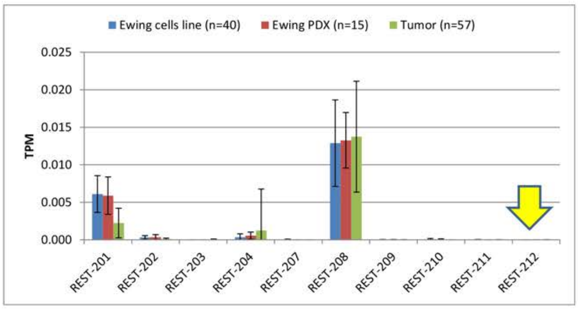

b

TPM computed by Kallisto on hg38
(Transcripts Per Million, http://www.arrayserver.com/wiki/index.php?title=TPM)

| AVG TPM | ENST00000309042.11 | ENST00000503522.1 | ENST00000511065.5 | ENST00000514063.1 | ENST00000616975.4 | ENST00000619101.4 | ENST00000622863.4 | ENST00000638187.1 | ENST00000640168.1 | ENST00000640343.1 |
|---|---|---|---|---|---|---|---|---|---|---|
| Biotype | Protein coding | Processed transcript | Retained intron | Processed transcript | Protein coding | Protein coding | Protein coding | Protein coding | Protein coding | Protein coding |
| Protein | 1097aa | No protein | No protein | No protein | 340aa | 1097aa | 314aa | 329aa | 307aa | 335aa |
| Name | REST-201 | REST-202 | REST-203 | REST-204 | REST-207 | REST-208 | REST-209 | REST-210 | REST-211 | REST-212 |
| Ewing cells line (n=40) | 6.095 | 0.307 | 0.000 | 0.341 | 0.015 | 12.874 | 0.007 | 0.056 | 0.007 | 0.000 |
| Ewing PDX (n=15) | 5.875 | 0.326 | 0.000 | 0.540 | 0.000 | 13.253 | 0.008 | 0.034 | 0.000 | 0.000 |
| Tumor (n=57) | 2.218 | 0.088 | 0.012 | 1.232 | 0.000 | 13.745 | 0.004 | 0.000 | 0.004 | 0.003 |
| STDEV | | | | | | | | | | |
| Ewing cells line (n=40) | 2.448 | 0.243 | 0.000 | 0.452 | 0.053 | 5.777 | 0.019 | 0.106 | 0.025 | 0.000 |
| Ewing PDX (n=15) | 2.496 | 0.342 | 0.000 | 0.492 | 0.000 | 3.708 | 0.032 | 0.093 | 0.000 | 0.000 |
| Tumor (n=57) | 1.975 | 0.113 | 0.090 | 5.523 | 0.000 | 7.385 | 0.015 | 0.000 | 0.011 | 0.007 |

c

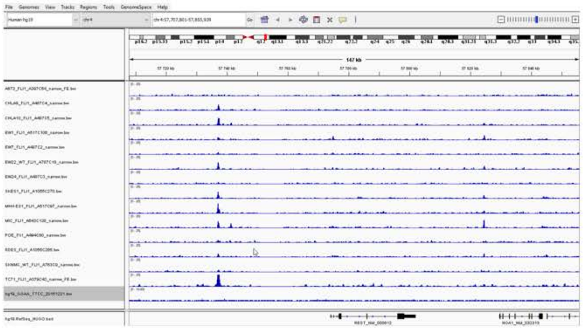

d

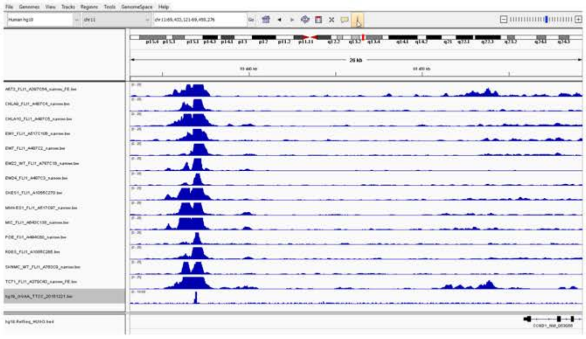

#### Supplementary Figure 17

***REST209* expression in Ewing sarcoma (cell lines, tumours, PDX) and EWS-FLI1 ChiPSeq in Ewing sarcoma cell lines (Analysis by D-Surdez and O-Delattre).**

**a.** Expression of REST splice variant isoforms annotated with GRCH38 release 99 in Ewing sarcoma cell lines (n=40), PDX samples (n=15) and primary tumours (n=57). Note that using annotation CRCh38 release 107, *REST212* has now been reassigned as *REST209* (Yellow arrow). Note that *REST212(209)* is only detectable in 7/57 primary tumours, and is not detectable in any cell lines or PDXs. **b**. Annotation of the data shown in a. with predicted proteins coded. **c**. Chip-Seq peak for *EWSR1::FLI1* upstream of the *REST* locus on Chromosome 4q21 in Ewing Sarcoma Cell lines (see also Supplementary table). **d**. Control *CCND1* Chip-Seq peaks in Ewing sarcoma cell lines.

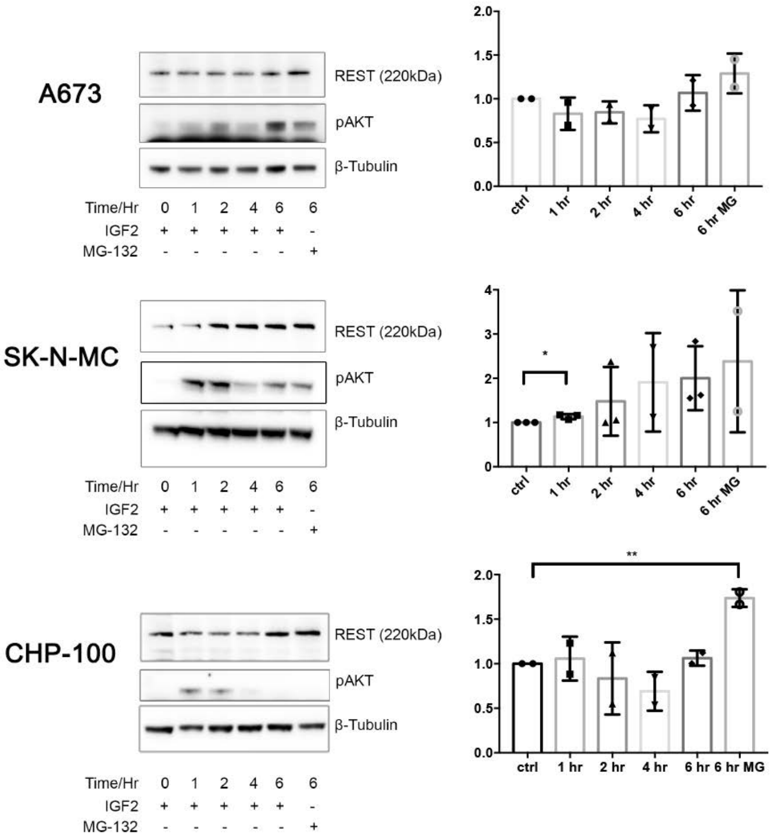

#### Supplementary Figure 18

**Western blots of REST and pAKT in response of Ewing sarcoma cell lines to IGF ligand (IGF2) and MG132.**

ES cell lines A673, SK-N-MC and CHP-100 were exposed to IGF2 (100 ng/ml) for 0 to 6 hours and Western blots performed on cell extracts (n=3 experimental replicates). Anti-phospho-AKT, anti- REST and anti-β-tubulin were probed. ES cells display heterogeneity of response to IGF signalling pathway activation, with apparent stabilisation of REST in SK-N-MC, suppression of p-AKT in CHP-100 and stabilisation of REST in all cell lines with addition of the proteasome inhibitor MG-132.

### Supplementary Figures

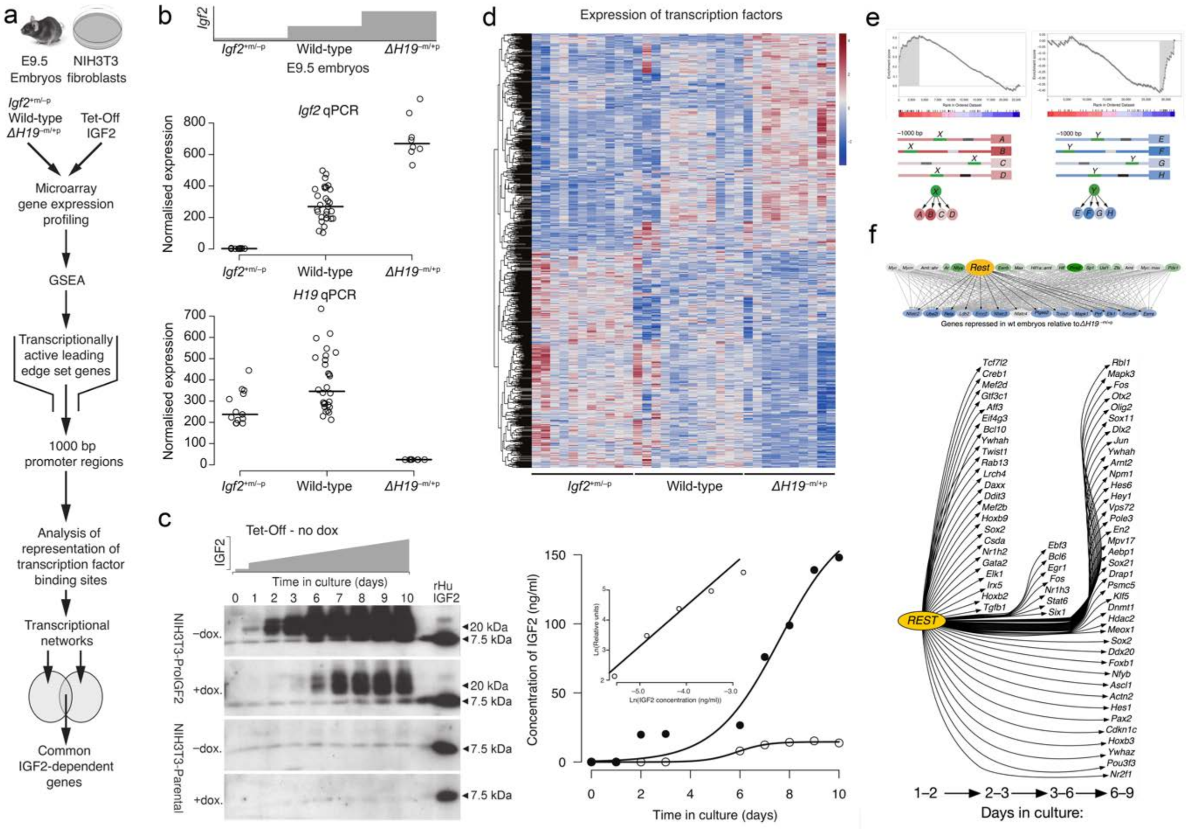

#### Supplementary Figure 19

**Increased dosage of the Insulin-like growth factor 2 gene increases REST repression of transcription factor gene sets in murine embryos and NIH3T3 cells.**

IGF pathway ligand activation can stablise REST as a repressor of gene expression in murine cells. **a**. Experimental schema based on gene dosage of the imprinted *Igf2* gene (knockout of paternal expression allele *Igf2-p*, wild-type expressed paternal allele, bi-allelic paternal and maternal allele expression due to disruption of the H19 boundary element that normally acts to suppress expression of the maternal igf2 allele, *H19-m*) and doxycycline inducible IGF2 expression in NIH3T3 cells, followed by identification of leading edge set expressed genes using microarray expression and network analysis of promoter regulatory regions. **b**. Confirmation of dosage related expression of *Igf2* and *H19* in E9.5 embryos by qPCR. **c**. Confirmation of inducible expression of IGF2 by western blot and in culture media following doxycycline induction using a specific surface plasmon resonance assay based in IGF2 specific binding to domain 11 of IGF2R. **d**. Heat map of relative expression of transcription factors relative to *Igf2* gene dosage in murine embryos. **e**. Gene set enrichment analysis of transcription factor target genes and identification of leading edge set gene promoters. **f**. Characterisation of transcription factor promoter enrichment as a result of *Igf2* dosage in murine embryos (top panel) and following IGF2 induction in NIH3T3 cells. REST repressor induction is identified as a major repressor hub in both experimental contexts, suggesting that REST is potentially stabilised by IGF pathway activation.

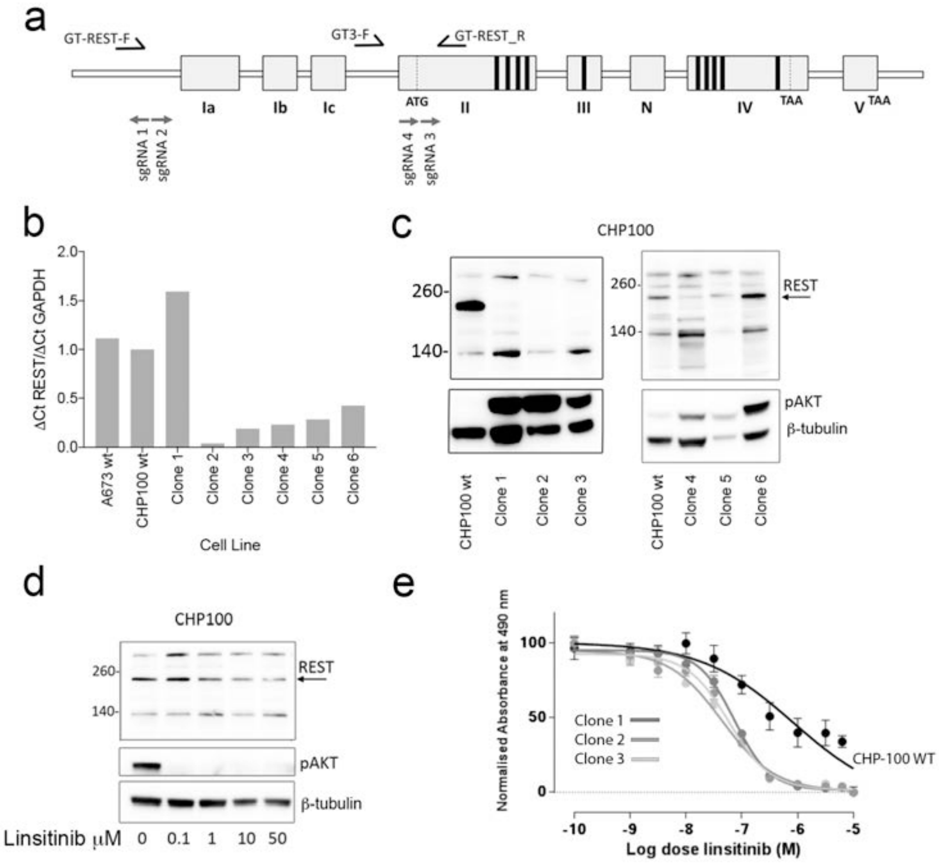

**Supplementary Figure 20**

**CRISPR/ Cas9 targeting of REST in CHP-100 ES cell line.**

**a**.Location of guide RNAs and PCR primers used in CRISPR-Cas9 targeting of the REST gene. **b.** Quantitative PCR relative to GAPDH in A674 and CHP100 wildtype and targeted clones. **c**. Western blot using anti-REST, anti-pAKT (Ser 473) relative to beta tubulin in cell lysates from CHP100 wildtype and CRISPR-Cas9 targeted clones. Note the loss of REST in clones 1-3 is associated with increased pAKT signal. **d**. Western blot of anti-REST in CHP100 wildtype with increasing concentration of linsitinib relative to pAKT(Ser473). **e**. Dose response of CHP100 wildtype and CRISPR-Cas9 targeted clones (1-3) to linisitinib using MTS assay.

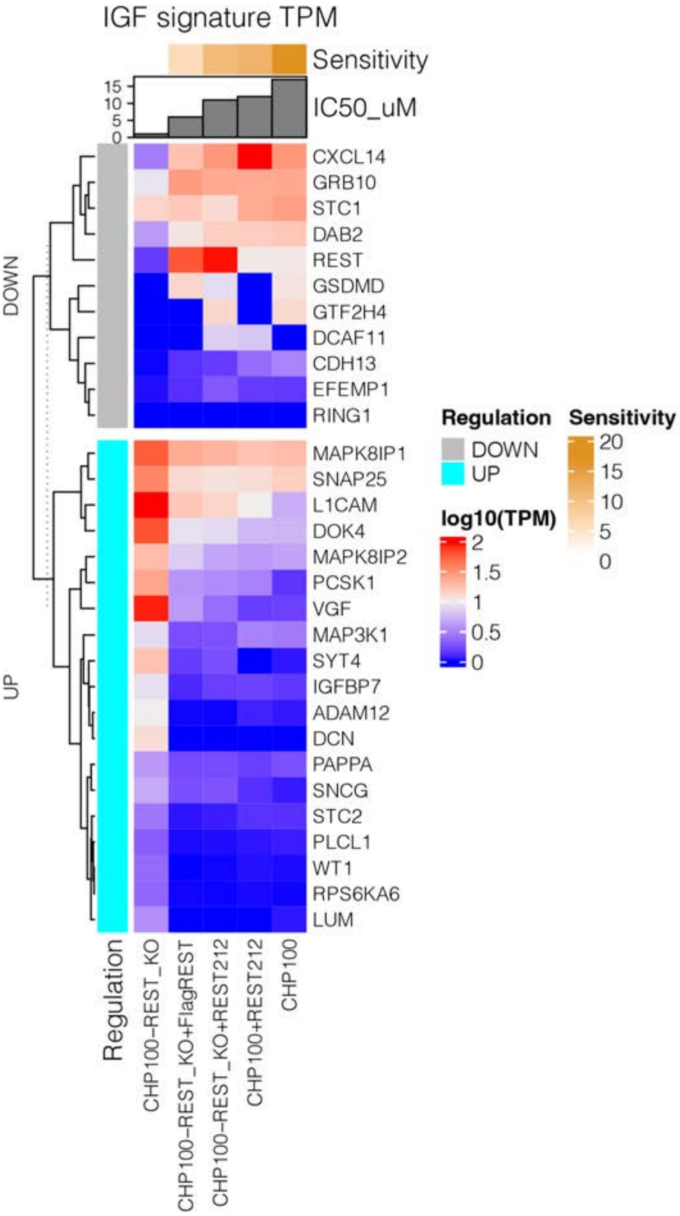

#### Supplementary Figure 21

**Heatmap of expression of the IGF dependent REST-Sig genes in CHP-100 *REST* modified cell lines**

RNA-Seq derived signature genes (up and down regulated) related to IGF dependency from CHP-100 REST modified cell lines as indicated. Heat map of expression ($\log_{10}$TPM) and corresponding Linsitinib sensitivity are shown.

### Supplementary Figures

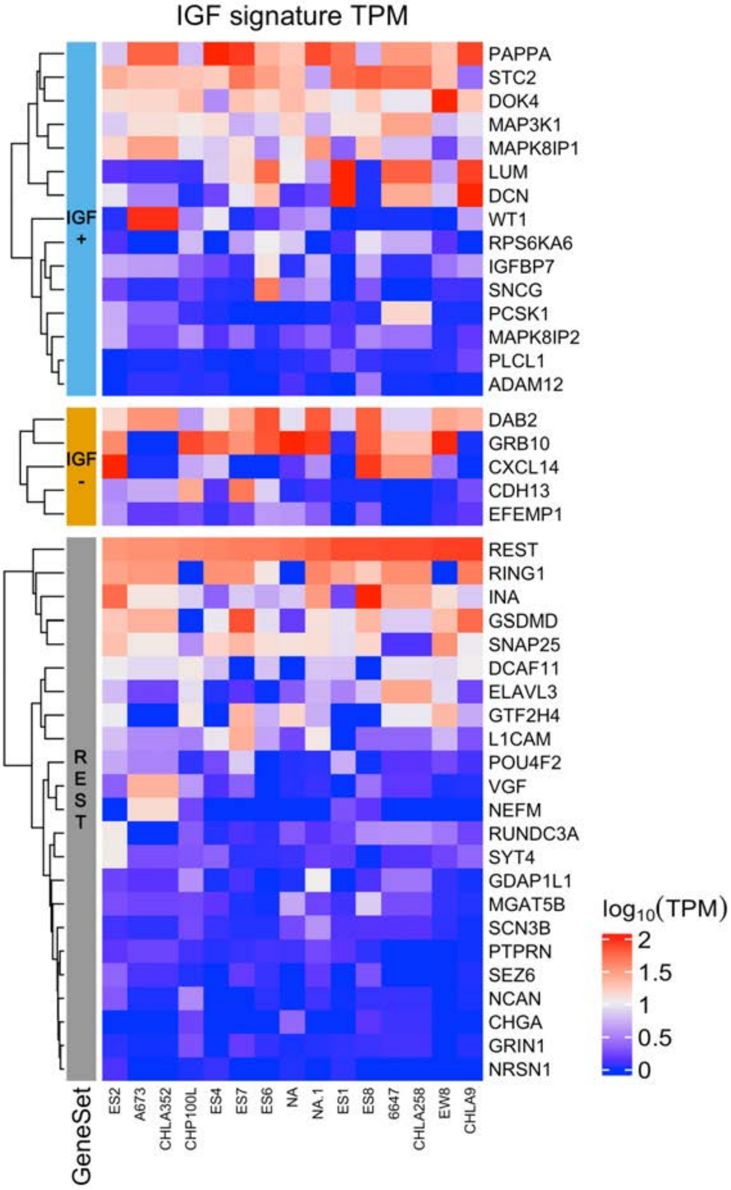

#### Supplementary Figure 22

**Heatmap of expression of the IGF dependent REST-Sig genes in Ewing cell lines**

RNA-Seq derived signature genes (up and down regulated) related to IGF dependency from EWS cell lines. Heat map of expression ($log_{10}TPM$) for IGF+ (Up) and IGF- (down) with REST target genes are shown.

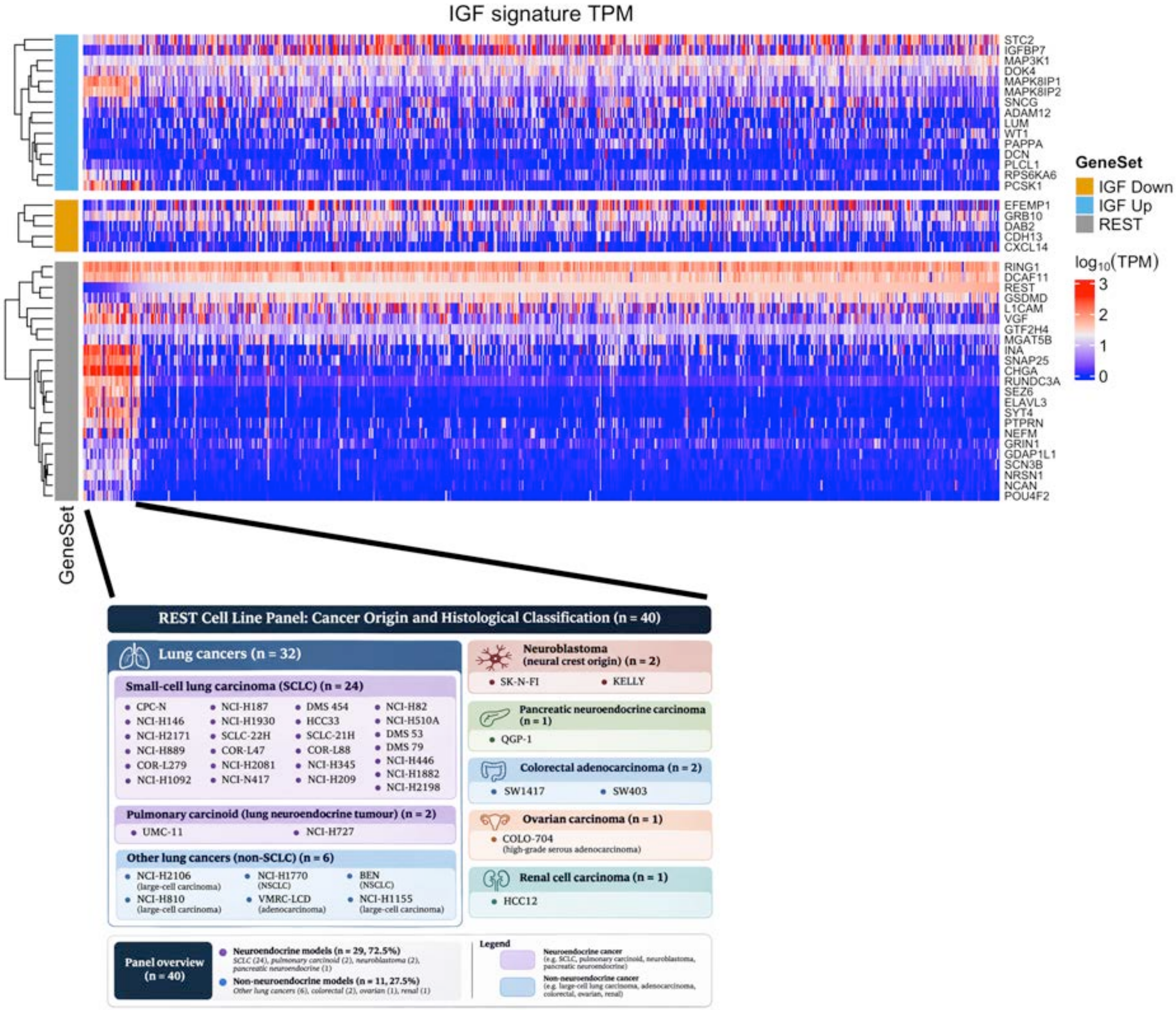

**Supplementary Figure 23**

**REST-Sig GeneSets of 622 EMBL-EBI cancer cell lines expression data**

Heat map of REST-Sig GeneSets derived from REST and IGF pathway modifier genes (positive regulation, IGF+, negative regulation, IGF-) from RNASeq of 622 cancer cell lines from the EMBL-EBI cancer cell expression Atlas (https://www.ebi.ac.uk/gxa/experiments/E-MTAB-2706/Results). Also shown are the details of the 40 cell lines with REST-Sig gene sets.

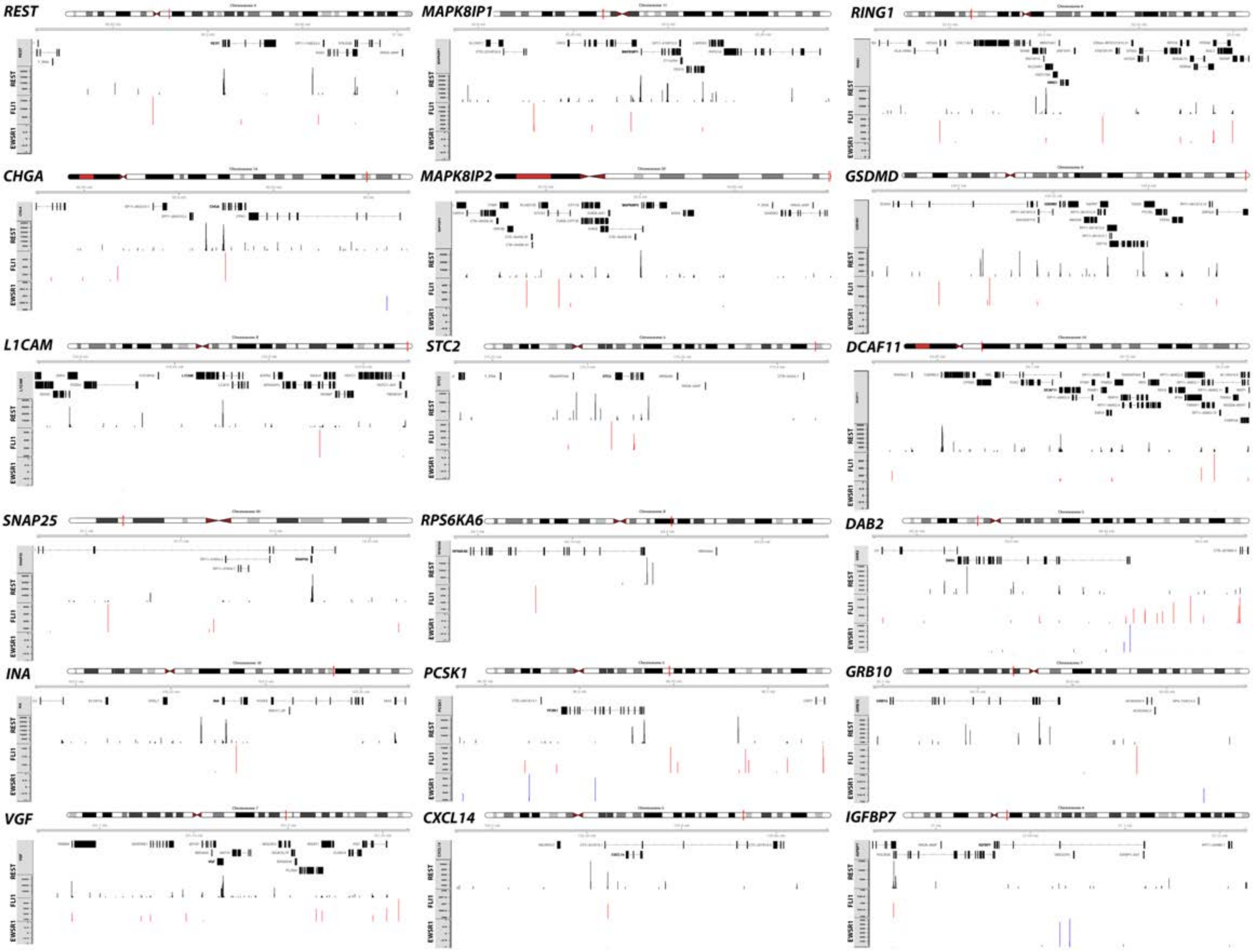

**Supplementary Figure 24**

**Chip Seq plots of EWSR1, FLI1 and REST across dependent REST-Dig genes**

ChIP seq data from (www.chipatlas.com) was collated and sequences plotted within 100kb of the transcriptional start for genes that changes in gene expression upon differential gene expression according to the RNA seq data obtained from Ewing sarcoma cell lines. Sequences from experiments targeting the three proteins were coloured red for EWSR1, blue for FLI1 and black for REST. The y axis corresponds to the MACS2 value for the sequence as provided by the ChIP atlas database as a representation of statistical significance following background removal. Gene sequences neighbouring the transcriptional start site of genes of interest are displayed in line with the position of ChIP seq peaks obtained from ChIP Atlas.

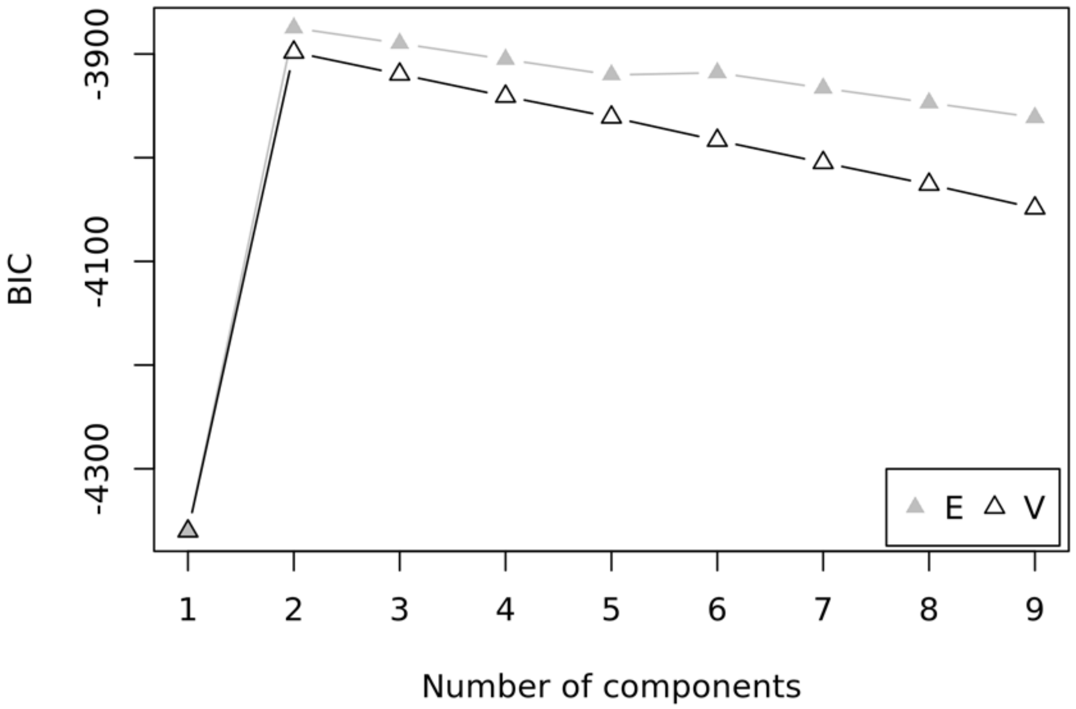

**Supplementary Figure 25**
**Gaussian mixture modelling of REST dependency across DepMap perturbation screens**

DepMap cell-line models were classified according to their REST expression using Gaussian mixture modelling. Models containing different numbers of expression components were fitted and compared using the Bayesian Information Criterion (BIC), which balances model fit against model complexity. The two-component model had the highest BIC and was therefore selected as the optimal representation of the REST-expression distribution. Gaussian mixture models containing between one and nine components were fitted to the distribution of REST expression across DepMap cell-line models. Models allowing either equal or variable variance between components were evaluated using the BIC. The two-component equal-variance model produced the highest BIC and was therefore selected (see Figure 4d).

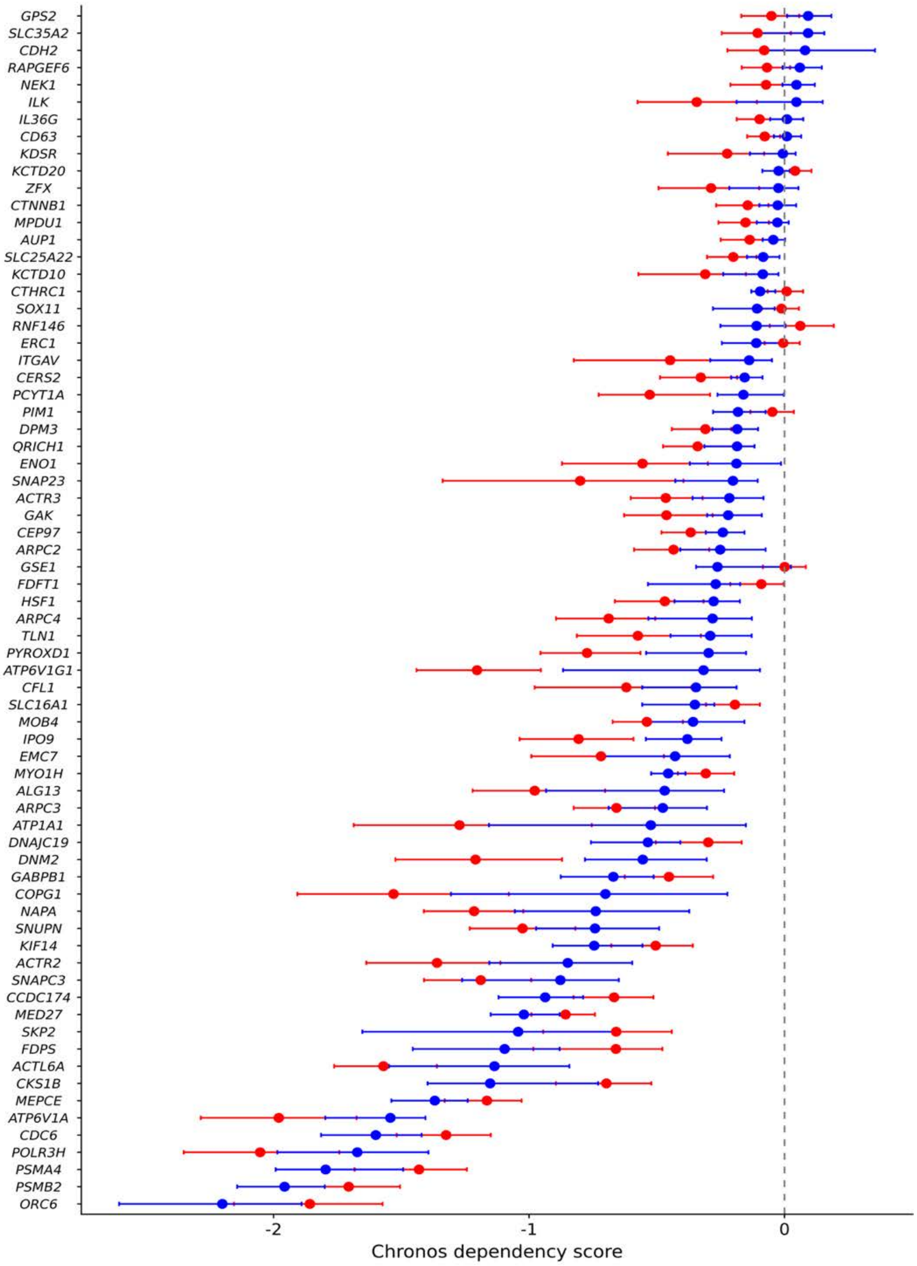

**Supplementary Figure 26**
**DepMap Chronos dependency scores for REST-high and REST-low expression**

From Supplementary Figure 25, each model was assigned to the component for which it had the highest posterior probability. This approach provided a data-driven classification of the models based on the observed REST-expression distribution rather than an arbitrarily selected expression threshold. Genome-wide CRISPR dependency data were then compared between REST-low and REST-high models (see Figure 4d). For each gene, a Wilcoxon rank-sum test was used to assess whether Chronos dependency scores differed between the two groups. After Benjamini–Hochberg correction, 452 genes showed a significant difference at an adjusted-P threshold of 0.05. The median REST-low (blue) and REST-high (red) chronos dependency are shown for most significant 166 genes, with the upper and lower quartile Chronos dependency for genes with Benjamini-Hochberg correction, p value of less than 0.005.

### Supplementary Figures

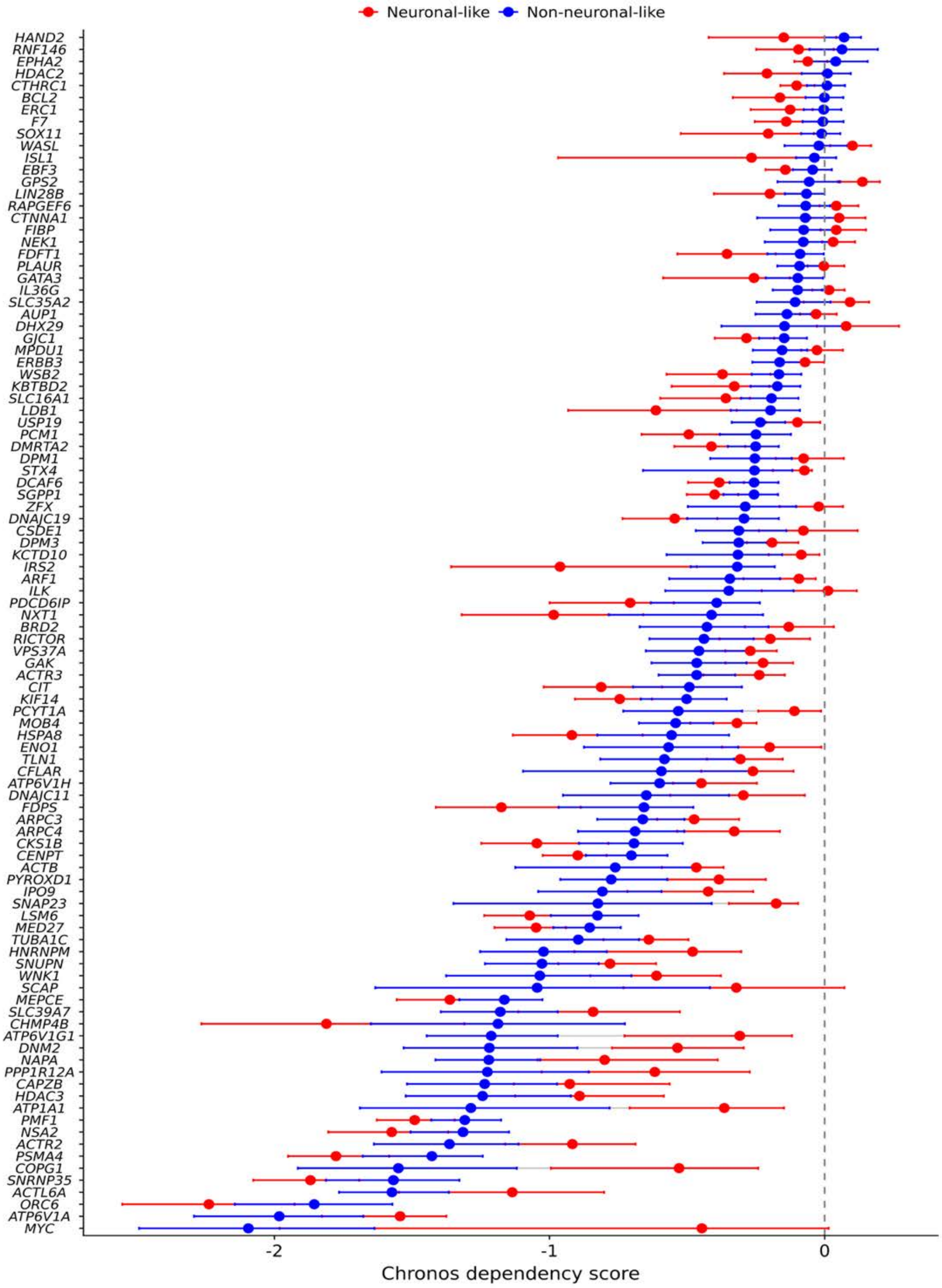

**Supplementary Figure 27**
**DepMap Chronos dependency scores for composite neuronal (REST-Sig) and non-neuronal based expression signature**

Using the REST-Sig gene set (Figure 4b), a composite differentiation signature was constructed from 33 positively weighted genes, including 15 genes associated with the IGF-related programme and 18 REST-regulated neuronal genes, together with five negatively weighted IGF-associated genes. The log transformed RNA expression data from DepMap was used to classify cell lines to either neuronal-like and (REST-Sig) and non-neuronal-like which contained 84 and 1635 cell lines, respectively. For the signature the weighting of each gene was even for the positive and negative genes. Similar to the REST classification, the dependency of every gene between the signature classification was assessed by Wilcoxon rank sum tests. 1648 genes had significant differences after Benjamini–Hochberg correction (p value <=0.05), with 100 median Chronos scores of the with upper and lower quartiles of the most significant genes shown between neuronal-like (red) and non-neuronal-like (blue).
