## Supplementary Tables for "Repressor element-1 silencing transcriptional repressor dependent anti-IR/IGF1R sensitivity in Ewing sarcoma"

**Supplementary Table 1**
**Clinical Trial Synopsis: Phase II trial of Linsitinib (anti-IGF-1R/IR) in patients with relapsed and/or refractory Ewing Sarcoma.**

**Supplementary Table 2**
**Summary of worst adverse events: Phase II trial of Linsitinib (anti-IGF-1R/IR) in patients with relapsed and/or refractory Ewing Sarcoma (n=16)**

**Supplementary Table 3**
**Summary of Gene Set Enrichment Analysis of gene expression ranked by FDR between PaMR and non-responders**

**Supplementary Table 4**
**REST mRNA expression levels (FPKM) in Ewing sarcoma LINES samples and cell lines**

**Supplementary Table 5**
**LINES Trial Sequencing Single Nucleotide Variants**

**Supplementary Table 6**
**LINES Trial Sequencing Indels**

**Supplementary Table 7**
**REST-Sig genes that are functional modifiers of the IGF/IGF1R pathway**

**Supplementary Table 8**
**DepMap CRISPR identified IR/IGF1R pathway modifier genes classified by REST expression**

### Supplementary Tables

#### Supplementary Table 1

**Clinical Trial Synopsis: Phase II trial of Linsitinib (anti-IGF-1R/IR) in patients with relapsed and/or refractory Ewing Sarcoma**

| | |
| --- | --- |
| Full Title of study: | Phase II trial of Linsitinib (anti-IGF-1R/IR) in patients with relapsed and/or refractory Ewing Sarcoma |
| Short Title: | Eurosarc Trial of **Lin**sitinib in advanced **E**wing **S**arcoma |
| Trial Acronym: | LINES |
| Objectives: | Primary Objectives<br>To determine the pharmacodynamic effect of linsitinib in the tumour<br>To evaluate the safety and tolerability of linsitinib<br>Secondary Objectives<br>To determine the clinical outcome<br>To conduct pharmacokinetic assays with linsitinib treatment |
| Scientific rationale: | An important development in Ewing sarcoma (ES) has been the identification of the Insulin-like Growth Factor 1 Receptor (IGF1R) pathway dependency, partly related to IGFBP3 deregulation as a consequence of the EWS-FLI1 translocation. The mechanism probably relates to IGF1R abundance and relative supply of the IGF1R ligands, IGF1 and IGF2. IGF1R is required for EWS-FLI1 transformation, with apoptosis induction if IGF1R function is abrogated. As a result, in vitro experiments have identified IGF1 receptor blockade as a treatment strategy for ES, and this has been the pre-clinical basis for targeting this pathway in ES. |
| Clinical rationale: | The most innovative development in ES has been the identification of the IGF1 receptor pathway deregulation, and early Phase I/II trials using agents that target only IGF1R (R1507 and Figitumumab) have shown 10-15% partial response rates and a number of patients with prolonged disease stabilisation [1, 2]. The antibody therapies have been well tolerated with some patients still being maintained on therapy years after initial trial enrolment. The reasons for the remarkable single agent efficacy observed in a small subset of patients remains unknown, as is the relative lack of efficacy in the majority of patients. There may be heterogeneity in response due to partial signal pathway inhibition at the tumour level, inherent resistance in ES cells or the presence of alternative pathway activation through IR-A receptor signalling. In terms of the former, the correlation of tumour response with high IGF-1 levels (>0.95ng/ml) maybe a reflection of variable (sub) therapeutic antibody levels in some patients. Overall, these agents are only going to result in tumour regression if the ES cells undergo cell death, as these agents are not cytotoxic in themselves. Here we aim to establish pharmacodynamic responses in ES tumours using functional imaging $^{18}$FDG-PET-CT and repeat post treatment biopsies, toxicity and clinical outcome to the dual anti-Insulin-like growth factor I / Insulin receptor kinase blocking agent, linsitinib. |
| Primary Endpoints: | FDG uptake (SUV) responses<br>Biomarker responses in tumour biopsies<br>Adverse events and laboratory abnormalities (CTCAE v4.0 grade, timing, seriousness and relatedness) |
| Secondary Endpoints: | Progression free survival<br>Disease specific survival<br>Objective responses (RECIST)<br>Pharmacokinetic assays |
| Other investigations: | None |

### Supplementary Tables

| | |
|---|---|
| Study Design: | International, multi-centre, single arm phase II study utilising Bayesian analysis |
| Patient Numbers: | 40 at a minimum |
| Target Population: | Relapsed and/or refractory Ewing sarcoma |
| Inclusion and exclusion criteria | Inclusion:<br>1. Histological or cytological confirmed original (no new biopsy required) diagnosis of Ewing sarcoma, preferably with EWSR in situ hybridisation break apart probe.<br>2. First, second or any relapse or refractory disease to conventional treatment.<br>3. Current disease state for which there either is no known curative therapy or therapy proven to prolong survival with an acceptable quality of life.<br>4. Has recovered from prior chemotherapy-related toxicity to ≤ grade 2.<br>5. Male or female, Age ≥ 18 and ≤70 years.<br>6. Life expectancy of at least 4 months.<br>7. WHO performance score of 0-2.<br>8. Must be able to take oral medication.<br>9. Is willing and able to comply with the protocol for the duration of the study, and scheduled visits and examinations, including biopsies and PET-CT scans.<br>10. Written (signed and dated) informed consent.<br>11. Tumour at biopsy accessible site; in the case of lung metastases, accessible with VATS procedure.<br>12. Tumour progression documented with imaging in the 3 months prior to study entry.<br>13. At least one measurable lesion on CT scan performed in past 14 days of minimum size 1 cm and $^{18}$FDG uptake positive<br>14. Cardiac Ejection Fraction (Echocardiogram) ≥45%.<br>15. Fasting glucose ≤ 150 mg/dL (8.3 mmol/L) with no history of diabetes. Concurrent use of non-insulinotropic anti-hyperglycaemic therapy for diabetes is permitted if the dose has been stable for ≥ 4 weeks at the time of enrolment.<br>16. Haematological and biochemical indices within the specified ranges as below:<br>• Haemoglobin (Hb) ≥9 g/dL (Previous transfusion is allowed)<br>• Absolute neutrophil count (ANC) ≥1.0 x $10^9$/L without growth factor support<br>• Platelet count > 80.x $10^9$/L (Previous transfusion is allowed)<br>• Bilirubin <1.5 times the upper limit of normal (ULN)<br>• Serum alanine aminotransferase (ALT) <2.5 x ULN for age and ≤ 5 x ULN if liver metastasis<br>• Aspartate aminotransferase (AST) <2.5 x ULN for age<br>• Alkaline phosphatase <2.5 x ULN for age<br>• CPK <2.5 x ULN for age<br>• Serum creatinine ≤1.5 x ULN for age<br>• Potassium, magnesium and calcium within normal limits (supplementation and re-testing is permitted) |

| | |
|---|---|
| | Exclusion:<br>1. Females: Pregnant or breast-feeding, or of childbearing potential unless effective methods of contraception are used (see section **Error! Reference source not found.** for definition.) Males: Unless effective methods of contraception are used (see section **Error! Reference source not found.** for definition).<br>2. Significant active cardiac disease including: History (within last 6 months) of significant cardiovascular disease unless the disease is well-controlled. Significant cardiac disease includes second/third degree heart block; clinically significant ischemic heart disease; superior vena cava (SVC) syndrome; poorly controlled hypertension; congestive heart failure of New York Heart Association (NYHA) Class II or worse (slight limitation of physical activity; comfortable at rest, but ordinary physical activity results in fatigue, palpitation, or dyspnea).<br>3. History of arrhythmia (multifocal premature ventricular contractions [PVCs], bigeminy, trigeminy, ventricular tachycardia, or uncontrolled atrial fibrillation) that is symptomatic or requires treatment (≥ grade 3), left bundle branch block (LBBB), or asymptomatic sustained ventricular tachycardia are not allowed. Patients with atrial fibrillation controlled by medication are not excluded; uncontrolled high blood pressure (no greater than 2 SD above the mean for age for SBP and DBP), unstable angina, congestive heart failure, myocardial infarction within the previous 6 months, or serious cardiac arrhythmias.<br>4. Mean QTcF interval ≥ 450 msec based on analysis of screening visit and pre-dose ECGs.<br>5. Use of drugs that have a known risk of causing Torsades de Pointes (TdP) (‘Torsades List’ on www.azcert.org/medical-pros/drug-lists/bycategory.cfm, see Appendix 4) within 14 days prior to registration.<br>6. Use of the potent CYP1A2 inhibitors ciprofloxacin and fluvoxamine within 7 days prior to registration. Linsitinib is primarily metabolized by CYP1A2 and inhibitors/inducers of CYP1A2 could alter the pharmacokinetics of linsitinib. Other less potent CYP1A2 inhibitors/inducers are not excluded.<br>7. Other psychological, social or medical condition, physical examination finding or a laboratory abnormality that the Investigator considers would make the patient a poor trial candidate or could interfere with protocol compliance or the interpretation of trial results.<br>8. Any other active malignancy, with the exception of adequately treated cone-biopsied *in situ* carcinoma of the cervix uteri and non-melanoma skin lesions.<br>9. History of cerebrovascular accident (CVA) within 6 months prior to entry that resulted in ongoing neurologic instability.<br>10. Patients with symptomatic brain metastases. Patients with previously diagnosed brain metastases are eligible if they have completed their CNS treatment and have recovered from the acute effects of radiation therapy or surgery prior to the start of study medication, have discontinued corticosteroid treatment for these metastases for at least 4 weeks, and are neurologically stable.<br>11. Major surgery within 4 weeks prior to study treatment.<br>12. Prior anti- IGF-1R treatment. |

| | |
|---|---|
| | 13. Treatment with any other investigational agent, or participation in another clinical trial within 28 days prior to enrolment.<br>14. Patients who are known to be serologically positive for Hepatitis B, Hepatitis C or HIV. |
| Trial dose and administration: | Linsitinib, 600 mg daily PO, on day 1-3, 8-10, 15-17 every 21 days. |
| Duration on study: | Until progression or patient is withdrawn from treatment due to:<br>• Unacceptable toxicity<br>• AE/SAEs requiring discontinuation<br>• Clinical decision based on consultation with the patient.<br>• Patient decision<br>• Failure to recover from haematological and/or non-haematological toxicity despite a dosing interruption of up to 14 days, unless the Investigator and chief-Investigator agree that the patient should remain in the study because the patient is deriving benefit from continuing treatment.<br>• Serious violation of the study protocol (including persistent patient attendance failure and persistent non-compliance). |
| Study Procedures and frequency: | See summary schedule of events |
| Patient care post-trial: | Standard care |
| Criteria for evaluation: | |
| Efficacy: | Response to linsitinib will be based on both $^{18}$FDG uptake (SUV) and biomarker responses. |
| Safety: | Safety and toxicity will be reported using CTCAE (version 4.0) |
| Pharmacokinetic assays: | Plasma concentrations of linsitinib will be measured and appropriate pharmacokinetic analysis will be performed |
| Pharmacodynamic assays: | The cores will be used for several tests, including staining with Haematoxylin and Eosin (H and E), unbiased quantitative immuno-assays of signalling responses using high content image analysis of multi-labelled confocal images, Ki67 and Caspase3, phospho-proteome assays, RNA-Seq or Agilent RNA microarrays using gene set enrichment assays (GSEA), SNP/ cGH arrays for copy number changes and Q-PCR (Please see sample handling manual for details of samples, processing and laboratories carrying out these assays).<br>The blood serum IGF1, IGF2, IGFBP3, Insulin levels will be assayed at the same time as linsitinib pharmacokinetic samples are taken. These data will assess the systemic effects of linsitinib on the IGF and Insulin pathways, including feedback regulation. |
| Histopathology: | Pathology diagnosis will be confirmed by reference EuroSarc sarcoma pathologists in the Eurosarc network that are based in each centre and independently verified by central EuroSarc review. |
| No. of Study Site(s) | Max 7 across Europe |
| End of study | Last Patient Last Visit. |

### Supplementary Tables

#### Supplementary Table 2

**Summary of worst adverse events: Phase II trial of Linsitinib (anti-IGF-1R/IR) in patients with relapsed and/or refractory Ewing Sarcoma (n=16)**

| Category | Event Term | 1+ | 2+ | 3+ | 4+ |
|---|---|---|---|---|---|
| | Number of patients | 16 | | | |
| Blood and lymphatic system disorders | Anaemia | 1 | 1 | 0 | 0 |
| | Thrombocytopenia | 1 | 1 | 0 | 0 |
| Gastrointestinal disorders | Abdominal discomfort | 1 | 0 | 0 | 0 |
| | Constipation | 2 | 1 | 0 | 0 |
| | Diarrhoea | 1 | 1 | 1 | 0 |
| | Nausea | 2 | 0 | 0 | 0 |
| | Vomiting | 2 | 0 | 0 | 0 |
| General disorders and administration site conditions | Chest discomfort | 1 | 0 | 0 | 0 |
| | Chest pain | 1 | 0 | 0 | 0 |
| | Fatigue | 4 | 0 | 0 | 0 |
| | Pain | 1 | 1 | 1 | 0 |
| Infections and infestations | Pharyngitis streptococcal | 1 | 0 | 0 | 0 |
| | Respiratory tract infection | 1 | 0 | 0 | 0 |
| Injury, poisoning and procedural complications | Spinal cord injury | 1 | 1 | 1 | 1 |
| Investigations | Blood creatine phosphokinase increased | 1 | 1 | 0 | 0 |
| | Electrocardiogram QT prolonged | 6 | 4 | 0 | 0 |
| | Haemoglobin decreased | 1 | 0 | 0 | 0 |
| | Lymphocyte count decreased | 1 | 1 | 0 | 0 |
| | Platelet count decreased | 1 | 1 | 1 | 0 |
| Metabolism and nutrition disorders | Decreased appetite | 3 | 0 | 0 | 0 |
| | Hyperglycaemia | 2 | 1 | 1 | 0 |
| | Hypokalaemia | 1 | 0 | 0 | 0 |
| | Hypomagnesaemia | 1 | 0 | 0 | 0 |
| Musculoskeletal and connective tissue disorders | Arthralgia | 1 | 0 | 0 | 0 |
| | Back pain | 1 | 1 | 0 | 0 |
| | Flank pain | 1 | 0 | 0 | 0 |
| Neoplasms benign, malignant and unspecified (incl cysts and polyps) | Tumour pain | 2 | 1 | 1 | 0 |
| Nervous system disorders | Headache | 2 | 2 | 0 | 0 |
| | Somnolence | 2 | 0 | 0 | 0 |
| Psychiatric disorders | Insomnia | 1 | 0 | 0 | 0 |
| Renal and urinary disorder | Pollakiuria | 1 | 0 | 0 | 0 |
| Respiratory, thoracic and mediastinal disorders | Dyspnoea | 1 | 1 | 0 | 0 |

#### Supplementary Table 3
**Summary of Gene Set Enrichment Analysis of gene expression ranked by FDR between PaMR and non-responders (5 gene signatures FDR<25%, NRSF_01=REST)**

| NAME | Size | ES | NES | NOM p -val | FDR q-val | FWER p-val | RANK at Max | Leading Edge |
|---|---|---|---|---|---|---|---|---|
| **GTTGNYNNRGNAAC_ UNKNOWN** | 105 | 0.36269686 | 1.6370935 | 0 | **0.07486648** | 0.145 | 4016 | tags=39%, list=17%, signal=47% |
| **NRSF_01** | 95 | 0.3792438 | 1.6509932 | 0 | **0.08911439** | 0.131 | 3330 | tags=29%, list=14%, signal=34% |
| **MEF2_04** | 24 | 0.4671446 | 1.5543749 | 0.025316456 | **0.12864092** | 0.283 | 4540 | tags=42%, list=19%, signal=52% |
| **RFX1_02** | 266 | 0.32494745 | 1.6523691 | 0 | **0.1319835** | 0.129 | 3838 | tags=35%, list=16%, signal=41% |
| **GTTRYCATRR_ UNKNOWN** | 163 | 0.3566649 | 1.6626025 | 0 | **0.24487026** | 0.12 | 3409 | tags=31%, list=14%, signal=36% |
| **RYTGCNNRGNAAC_ MIF1_01** | 87 | 0.3065103 | 1.3472552 | 0.021582734 | **0.47052833** | 0.819 | 4032 | tags=33%, list=17%, signal=40% |
| **MAZR_01** | 218 | 0.27171573 | 1.3558825 | 0 | **0.51381564** | 0.799 | 2921 | tags=24%, list=12%, signal=27% |
| **CYTAGCAAY_UNKNOWN** | 142 | 0.27476314 | 1.2941793 | 0.030927835 | **0.6315786** | 0.932 | 2337 | tags=20%, list=10%, signal=22% |
| **MIF1_01** | 180 | 0.26230374 | 1.2465879 | 0 | **0.80681115** | 0.978 | 3546 | tags=27%, list=15%, signal=32% |
| **CDPCR3HD_01** | 226 | 0.24666938 | 1.2268444 | 0.021276595 | **0.85439855** | 0.992 | 3105 | tags=22%, list=13%, signal=25% |

#### Supplementary Table 4

**REST mRNA expression levels (FPKM) in Ewing sarcoma LINES samples and cell lines**

| Sample | REST expression (FPKM) |
| --- | --- |
| LN101 Pre | 25 |
| LN102 Pre | 45 |
| LN102 Post | 43 |
| LN103 Pre | 21 |
| LN104 Pre | 21 |
| LN105 Pre | 29 |
| LN105 Post | 20 |
| LN106 Pre | 19 |
| LN107 Pre | 28 |
| LN107 Post | 23 |
| LN108 Pre | 8 |
| LN108 Post | 12 |
| LN109 Pre | 13 |
| LN110 Pre | 14 |
| LN110 Post | 12 |
| LN111 Pre | 10 |
| LN111 Post | 11 |
| LN112 Pre | 15 |
| LN113 Pre | 17 |
| LN115 Pre | 9 |
| LN115 Post | 9 |
| LN116 Pre | 14 |
| LN116 Post | 16 |
| A673 | 6 |
| CHP-100 | 4 |
| SK-N-MC | 6 |
| STA-ET1 | 6 |
| STA-ET10 | 4 |

### Supplementary Table 5

#### LINES Trial Sequencing Single Nucleotide Variants

| Sample | Gene symbol | Chromo-some | Position | Reference | Alternate | Amino acid change | Quality | Existing variation |
|---|---|---|---|---|---|---|---|---|
| LN101 Pre | SUPT16H | chr14 | 21822642 | C | T | M906I | 1263.77 | COSM1300481 |
| LN101 Pre | PIK3CA | chr3 | 178952085 | A | G | H1047R | 599.77 | rs121913279&COSM776&COSM775&COSM249874&COSM94987&COSM94986 |
| LN101 Pre | PIK3CA | chr3 | 178927403 | A | G | Y389C | 354.77 | NA |
| LN101 Pre | NDST1 | chr5 | 149907426 | A | G | N192D | 132.77 | NA |
| LN101 Pre | BEND3 | chr6 | 107390088 | C | G | K769N | 92.03 | NA |
| LN101 Pre | PLEKHM1 | chr17 | 43553051 | G | A | T113M | 49.77 | NA |
| LN101 Pre | AL355490.1 | chr10 | 99184616 | T | C | K42E | 46.74 | NA |
| LN102 Pre | CPVL | chr7 | 29112014 | G | T | A212D | 1411.77 | NA |
| LN102 Pre | GABPA | chr21 | 27141332 | A | G | D385G | 856.77 | COSM1413493 |
| LN102 Pre | KAT6A | chr8 | 41798509 | C | G | E964Q | 590.77 | NA |
| LN102 Pre | CDC34 | chr19 | 535901 | T | G | M81R | 504.77 | NA |
| LN102 Pre | UTP20 | chr12 | 101746859 | G | A | D1687N | 263.77 | NA |
| LN102 Pre | CUX2 | chr12 | 111785383 | G | C | D1239H | 87.77 | NA |
| LN102 Pre | COL6A2 | chr21 | 47552209 | G | A | G935R | 81.77 | rs35548026 |
| LN102 Pre | ADAM15 | chr1 | 155033918 | C | T | P769S | 48.78 | rs41264285 |
| LN102 Post | KAT6A | chr8 | 41798509 | C | G | E964Q | 767.77 | NA |
| LN102 Post | CUX2 | chr12 | 111785383 | G | C | D1239H | 181.77 | NA |
| LN102 Post | TYW1 | chr7 | 66582571 | G | A | R555K | 133.77 | NA |
| LN102 Post | UTP20 | chr12 | 101746859 | G | A | D1687N | 94.77 | NA |
| LN102 Post | BLCAP | chr20 | 36147563 | T | C | Q5R | 85.77 | NA |
| LN103 Pre | NAT10 | chr11 | 34133741 | G | T | G115C | 1769.77 | NA |
| LN103 Pre | FBXO22 | chr15 | 76225184 | A | G | N318S | 772.77 | NA |
| LN103 Pre | PTGFRN | chr1 | 117484574 | G | A | R96Q | 644.77 | COSM423564 |
| LN103 Pre | TRANK1 | chr3 | 36898524 | C | T | A853T | 352.77 | NA |
| LN103 Pre | GBF1 | chr10 | 104139683 | G | A | R1616Q | 199.77 | rs147181246 |
| LN103 Pre | C5AR1 | chr19 | 47823975 | C | T | S314F | 41.74 | NA |
| LN104 Pre | EZH2 | chr7 | 148508728 | A | G | Y646H | 1376.77 | rs267601395&COSM220732&COSM139744&COSM37030&COSM37031 |
| LN104 Pre | SNRNP200 | chr2 | 96966773 | G | A | T198I | 320.77 | NA |
| LN104 Pre | IGLV1-47 | chr22 | 22712327 | A | G | T24A | 155.9 | NA |
| LN104 Pre | IGLV3-21 | chr22 | 23055578 | T | A | S81T | 93.77 | NA |
| LN104 Pre | RBM4B | chr11 | 66436364 | A | G | Y271H | 62.77 | NA |

| | | | | | | | | |
|---|---|---|---|---|---|---|---|---|
| LN104 Pre | ST18 | chr8 | 53079465 | G | A | P384L | 58.77 | NA |
| LN105 Pre | IGLV2-8 | chr22 | 23165698 | A | C | N90T | 463.77 | NA |
| LN105 Pre | IGLV8-61 | chr22 | 22453348 | C | T | P32S | 453.03 | NA |
| LN105 Pre | GLI1 | chr12 | 57864624 | A | G | R701G | 116.77 | rs11553626 |
| LN105 Pre | CYP24A1 | chr20 | 52789514 | C | G | R128P | 116.77 | NA |
| LN105 Pre | UTP14A | chrX | 129054530 | G | A | E284K | 101.73 | NA |
| LN105 Pre | IGKV2-24 | chr2 | 89475889 | C | A | D95Y | 62.74 | NA |
| LN105 Pre | IGLV1-44 | chr22 | 22735646 | A | G | I95V | 59.28 | NA |
| LN105 Post | POLR2B | chr4 | 57888332 | G | A | R812H | 891.77 | NA |
| LN105 Post | CYP24A1 | chr20 | 52789514 | C | G | R128P | 183.77 | NA |
| LN105 Post | LRRC39 | chr1 | 100634018 | C | T | E19K | 59.77 | NA |
| LN105 Post | CLEC4F | chr2 | 71043257 | G | T | A419D | 55.79 | NA |
| LN105 Post | IGKV2-24 | chr2 | 89475889 | C | A | D95Y | 49.74 | NA |
| LN105 Post | IGHV1-2 | chr14 | 106452940 | C | T | A28T | 48.74 | TMP_ESP_14_106452940_106452940 |
| LN106 Pre | NLRP1 | chr17 | 5418316 | T | A | T1394S | 412.77 | NA |
| LN106 Pre | IKBKB | chr8 | 42129710 | G | A | R31Q | 132.77 | NA |
| LN106 Pre | ANKRD32 | chr5 | 94030722 | G | C | R961T | 115.77 | NA |
| LN107 Pre | HIST1H4F | chr6 | 26240798 | G | T | G49C | 5546.77 | NA |
| LN107 Pre | DHX9 | chr1 | 182836129 | G | T | R503L | 3074.77 | NA |
| LN107 Pre | ENPP3 | chr6 | 131973757 | A | T | D118V | 1797.77 | NA |
| LN107 Pre | TP53 | chr17 | 7577556 | C | T | C242Y | 1027.77 | rs121912655&TP53_g.13362G>C&TP53_g.13362G>T&TP53_g.13362G>A&CM910618&COSM11133&COSM10646&COSM10810&COSM129834&COSM251397&COSM1610838&COSM129835&COSM251396&COSM1610839&COSM1646852&COSM129836&COSM1610840&COSM251398 |
| LN107 Pre | MEAF6 | chr1 | 37967438 | C | T | S167N | 946.77 | NA |
| LN107 Pre | CDC25A | chr3 | 48205911 | T | A | H403L | 343.77 | NA |
| LN107 Pre | KCNAB3 | chr17 | 7826832 | G | C | S360C | 211.77 | NA |
| LN107 Pre | FBXO17 | chr19 | 39433351 | T | C | Y245C | 211.77 | NA |
| LN107 Pre | KCTD10 | chr12 | 109898508 | T | C | E107G | 196.77 | NA |
| LN107 Pre | DEPTOR | chr8 | 120940713 | G | A | A66T | 125.77 | rs149224142 |
| LN107 Pre | NYNRIN | chr14 | 24883974 | G | T | G1007W | 61.77 | NA |
| LN107 Pre | ZNF154 | chr19 | 58213164 | A | G | Y385H | 48.77 | NA |

| | | | | | | | | |
|---|---|---|---|---|---|---|---|---|
| LN107 Pre | NUDT7 | chr16 | 77775515 | G | T | D129Y | 31.77 | NA |
| LN107 Post | HIST1H4F | chr6 | 26240798 | G | T | G49C | 4513.77 | NA |
| LN107 Post | DHX9 | chr1 | 182836129 | G | T | R503L | 2618.77 | NA |
| LN107 Post | TP53 | chr17 | 7577121 | G | A | R273C | 1194.77 | rs121913343&TP53_g.13797C>T&TP53_g.13797C>G&TP53_g.13797C>A&TP53_g.13797del&CM010471&CM010473&CM951233&COSM43909&COSM10659&COSM43843&COSM44701&COSM99933&COSM417971&COSM1645518 |
| LN107 Post | MEAF6 | chr1 | 37967438 | C | T | S167N | 930.77 | NA |
| LN107 Post | SETX | chr9 | 135205378 | A | G | V536A | 736.77 | NA |
| LN107 Post | CHPF2 | chr7 | 150934563 | T | C | V372A | 373.77 | NA |
| LN107 Post | KCNQ5 | chr6 | 73814998 | G | T | G313C | 369.77 | NA |
| LN107 Post | KCNAB3 | chr17 | 7826832 | G | C | S360C | 349.77 | NA |
| LN107 Post | RTTN | chr18 | 67687882 | A | G | L2041S | 219.77 | NA |
| LN107 Post | FAM65A | chr16 | 67574067 | A | G | S196G | 212.77 | NA |
| LN107 Post | CDC25A | chr3 | 48205911 | T | A | H403L | 135.77 | NA |
| LN107 Post | KMT2D | chr12 | 49441835 | A | C | C1383W | 96.77 | NA |
| LN107 Post | NUDT7 | chr16 | 77775515 | G | T | D129Y | 65.77 | NA |
| LN107 Post | DFFB | chr1 | 3774262 | A | G | K32R | 60.77 | NA |
| LN107 Post | KCTD10 | chr12 | 109898508 | T | C | E107G | 56.77 | NA |
| LN107 Post | SLC8A2 | chr19 | 47960817 | G | A | P237L | 40.74 | NA |
| LN108 Pre | IGLL5 | chr22 | 23237621 | A | C | K131T | 3314.77 | NA |
| LN108 Pre | IGHV4-39 | chr14 | 106878054 | A | G | M8T | 172.98 | rs376694864 |
| LN108 Pre | IGHV4-39 | chr14 | 106878041 | C | G | W12C | 168.77 | NA |
| LN108 Pre | CFHR3 | chr1 | 196748438 | T | C | Y69H | 83.28 | NA |
| LN108 Pre | IGHV4-28 | chr14 | 106780775 | A | G | L30P | 71.28 | rs368328820 |
| LN108 Pre | PXMP2 | chr12 | 133272528 | C | T | P99S | 46.77 | NA |
| LN108 Pre | IGLV4-69 | chr22 | 22385581 | C | G | L24V | 46.77 | NA |
| LN108 Post | IGLV1-51 | chr22 | 22677225 | T | G | S85A | 1747.77 | NA |
| LN108 Post | IGLV3-1 | chr22 | 23223300 | A | G | T24A | 387.77 | rs369545397 |
| LN108 Post | IGHV3-7 | chr14 | 106518684 | G | C | L23V | 200.84 | rs372246486 |
| LN108 Post | BLCAP | chr20 | 36147572 | T | C | Y2C | 177.77 | rs11557677 |
| LN108 Post | CFHR3 | chr1 | 196748438 | T | C | Y69H | 46.74 | NA |
| LN110 Pre | BLCAP | chr20 | 36147572 | T | C | Y2C | 176.77 | rs11557677 |
| LN110 Pre | IGHV3-23 | chr14 | 106725292 | A | C | F87C | 152.03 | NA |
| LN110 Pre | IGHV1-24 | chr14 | 106733401 | T | C | K32E | 107.28 | NA |

| | | | | | | | | |
|---|---|---|---|---|---|---|---|---|
| LN110 Pre | SPATA6 | chr1 | 48825342 | C | T | R337K | 73.77 | NA |
| LN110 Pre | ANKRD30B | chr18 | 14852213 | C | A | Q1305K | 71.03 | NA |
| LN110 Pre | IGLV2-11 | chr22 | 23135248 | T | C | V37A | 70.8 | NA |
| LN110 Pre | PCDHA9 | chr5 | 140228369 | G | C | G97R | 50.78 | rs199520871 |
| LN110 Pre | MID2 | chrX | 107084433 | C | T | R180C | 46.77 | COSM1555832&COSM1555831 |
| LN111 Post | IGKV2D-29 | chr2 | 89986938 | C | G | I73M | 1412.77 | rs61742602 |
| LN111 Post | IGHV3-49 | chr14 | 107013235 | C | A | E20D | 424.77 | NA |
| LN111 Post | IGHV1-58 | chr14 | 107078420 | G | C | L102V | 130.77 | NA |
| LN111 Post | TYW1 | chr7 | 66582571 | G | A | R555K | 127.77 | NA |
| LN111 Pre | IGKV2D-29 | chr2 | 89986938 | C | G | I73M | 656.77 | rs61742602 |
| LN111 Pre | IGHV1-3 | chr14 | 106471678 | C | T | D2N | 56.77 | NA |
| LN111 Post | IGKV2D-29 | chr2 | 89986938 | C | G | I73M | 1412.77 | rs61742602 |
| LN111 Post | IGHV3-49 | chr14 | 107013235 | C | A | E20D | 424.77 | NA |
| LN111 Post | IGHV1-58 | chr14 | 107078420 | G | C | L102V | 130.77 | NA |
| LN111 Post | TYW1 | chr7 | 66582571 | G | A | R555K | 127.77 | NA |
| LN112 Pre | NCL | chr2 | 232325451 | T | C | D247G | 3461.77 | NA |
| LN112 Pre | OGT | chrX | 70777437 | A | G | H506R | 3086.77 | NA |
| LN112 Pre | CTNNB1 | chr3 | 41277886 | T | C | V617A | 764.77 | NA |
| LN112 Pre | SPG21 | chr15 | 65261650 | C | A | C204F | 563.77 | NA |
| LN112 Pre | ZMYM2 | chr13 | 20641514 | G | A | C1146Y | 414.77 | NA |
| LN112 Pre | GOPC | chr6 | 117890884 | C | A | G310C | 298.77 | NA |
| LN112 Pre | ALG8 | chr11 | 77820561 | T | A | Q322L | 142.77 | NA |
| LN112 Pre | IGKV2-24 | chr2 | 89475955 | T | G | I73L | 98.03 | NA |
| LN112 Pre | IGKV3-20 | chr2 | 89442203 | G | C | L68V | 88.77 | NA |
| LN112 Pre | CELSR2 | chr1 | 109807860 | G | A | G1885D | 66.77 | NA |
| LN112 Pre | AGAP1 | chr2 | 236839420 | A | C | S446R | 63.77 | NA |
| LN112 Pre | NSF | chr17 | 44770404 | G | A | V361M | 59.77 | NA |
| LN112 Pre | DNAH2 | chr17 | 7727206 | T | C | L3795P | 39.74 | NA |
| LN115 Pre | PTBP1 | chr19 | 808609 | A | G | H437R | 1386.77 | NA |
| LN115 Pre | CLSTN3 | chr12 | 7289640 | C | T | H382Y | 751.77 | NA |
| LN115 Pre | RPRD1A | chr18 | 33607180 | C | A | V194F | 460.77 | NA |
| LN115 Pre | PCDH17 | chr13 | 58207726 | C | A | P349Q | 228.77 | NA |
| LN115 Pre | IGF2R | chr6 | 160485519 | C | T | R1325C | 204.77 | COSM1441962 |
| LN115 Pre | CRAMP1L | chr16 | 1702568 | T | A | L300Q | 177.77 | NA |
| LN115 Pre | CDK5RAP1 | chr20 | 31973512 | C | T | E274K | 137.77 | NA |
| LN115 Pre | RRP12 | chr10 | 99129297 | A | T | V947E | 135.77 | NA |
| LN115 Pre | ZNF106 | chr15 | 42727605 | T | C | T1597A | 113.77 | NA |
| LN115 Pre | ZNF780B | chr19 | 40542186 | T | C | K194E | 86.77 | NA |
| LN115 Pre | BLCAP | chr20 | 36147563 | T | C | Q5R | 83.77 | NA |
| LN115 Pre | ACAD9 | chr3 | 128625068 | C | G | D418E | 80.77 | NA |
| LN115 Pre | IGHV1-24 | chr14 | 106733359 | A | G | Y46H | 71.03 | rs184694183 |

| | | | | | | | | |
|---|---|---|---|---|---|---|---|---|
| LN115 Pre | IGKV3-20 | chr2 | 89442183 | G | C | S74R | 43.77 | rs1065533 |
| LN115 Pre | IGLV3-27 | chr22 | 23011182 | G | C | G82A | 43.74 | rs370109883 |
| LN115 Pre | GRIK1 | chr21 | 30953750 | T | C | Q636R | 37.77 | NA |
| LN115 Post | IGLV4-69 | chr22 | 22385398 | T | G | W3G | 684.77 | NA |
| LN115 Post | PCDH17 | chr13 | 58207726 | C | A | P349Q | 631.77 | NA |
| LN115 Post | ZNF106 | chr15 | 42727605 | T | C | T1597A | 362.77 | NA |
| LN115 Post | PI4KA | chr22 | 21064271 | G | A | A2033V | 184.77 | NA |
| LN115 Post | IGHV3-49 | chr14 | 107013182 | C | G | R38T | 164.1 | NA |
| LN115 Post | DUOXA1 | chr15 | 45412964 | T | C | N127S | 162.77 | NA |
| LN115 Post | IGLV2-14 | chr22 | 23101406 | G | C | Q20H | 152.77 | NA |
| LN115 Post | RRP12 | chr10 | 99129297 | A | T | V947E | 115.77 | NA |
| LN115 Post | IGLV3-27 | chr22 | 23011182 | G | C | G82A | 89.03 | rs370109883 |
| LN115 Post | IGLV2-23 | chr22 | 23040622 | A | G | T24A | 88.77 | NA |
| LN115 Post | ZNF646 | chr16 | 31088070 | A | G | K142R | 72.77 | NA |
| LN115 Post | CDK5RAP1 | chr20 | 31973512 | C | T | E274K | 45.77 | NA |
| LN116 Pre | SKI | chr1 | 2235984 | A | T | K576M | 1019.77 | NA |
| LN116 Pre | PPP2R4 | chr9 | 131897097 | T | C | F162L | 820.77 | NA |
| LN116 Pre | RHOT1 | chr17 | 30498082 | C | A | L20M | 240.77 | NA |
| LN116 Pre | USP36 | chr17 | 76802320 | G | T | P712T | 211.77 | rs143307341 |
| LN116 Pre | ZNF513 | chr2 | 27600740 | C | T | R433H | 202.77 | NA |
| LN116 Pre | CENPC | chr4 | 68374701 | T | G | K579Q | 187.77 | NA |
| LN116 Pre | ERCC6 | chr10 | 50669479 | C | T | R1301H | 179.77 | NA |
| LN116 Pre | ANO5 | chr11 | 22248963 | G | A | R160H | 141.77 | rs150652958&COSM542099 |
| LN116 Pre | EEF2K | chr16 | 22262596 | G | T | A191S | 125.77 | NA |
| LN116 Pre | IL6ST | chr5 | 55237518 | C | T | E717K | 100.77 | NA |
| LN116 Pre | PI4KA | chr22 | 21064271 | G | A | A2033V | 94.77 | NA |
| LN116 Pre | CLUAP1 | chr16 | 3565523 | G | A | A171T | 91.77 | NA |
| LN116 Pre | ZNF19 | chr16 | 71512833 | C | A | A37S | 60.77 | NA |
| LN116 Pre | PRR5 | chr22 | 45128227 | G | C | A194P | 43.77 | NA |
| LN116 Post | SKI | chr1 | 2235984 | A | T | K576M | 473.77 | NA |
| LN116 Post | PPP2R4 | chr9 | 131897097 | T | C | F162L | 179.77 | NA |
| LN116 Post | ANO5 | chr11 | 22248963 | G | A | R160H | 163.77 | rs150652958&COSM542099 |
| LN116 Post | ERCC6 | chr10 | 50669479 | C | T | R1301H | 124.77 | NA |
| LN116 Post | ZNF513 | chr2 | 27600740 | C | T | R433H | 92.77 | NA |
| LN116 Post | ABTB1 | chr3 | 127396548 | C | G | F297L | 83.77 | NA |
| LN116 Post | EEF2K | chr16 | 22262596 | G | T | A191S | 67.77 | NA |
| LN116 Post | CENPC | chr4 | 68374701 | T | G | K579Q | 65.77 | NA |

#### Supplementary Table 6
#### LINES Trial Sequencing Indels

| Sample | Gene symbol | Chromo-some | Reference | Alternate | Protein position | Amino acids | Depth | Quality | Existing variation |
|---|---|---|---|---|---|---|---|---|---|
| LN101 Pre | RPL29 | chr3 | T | TCCTTGG | 131 | D/AKD | 229 | 4530.73 | rs141201675&COSM446793 |
| LN101 Pre | HIST1H1E | chr6 | C | CA | 167-168 | -/X | 181 | 434.73 | NA |
| LN101 Pre | TTC3 | chr21 | C | CA | 768-769 | -/X | 164 | 441.73 | NA |
| LN101 Pre | DDX21 | chr10 | C | CA | 77 | A/AX | 134 | 319.73 | NA |
| LN101 Pre | CHD1L | chr1 | AG | A | 247 | A/X | 133 | 3748.73 | NA |
| LN101 Pre | SNX2 | chr5 | G | GAAA | 479-480 | -/K | 91 | 3177.77 | NA |
| LN101 Pre | FARSB | chr2 | G | GT | 493 | N/KX | 87 | 270.73 | NA |
| LN101 Pre | SMEK2 | chr2 | A | AT | 263 | I/NX | 85 | 251.73 | NA |
| LN101 Pre | ZHX1 | chr8 | C | CT | 471 | K/KX | 76 | 346.73 | NA |
| LN101 Pre | RANBP6 | chr9 | A | AT | 973 | N/KX | 73 | 169.73 | NA |
| LN101 Pre | ARCN1 | chr11 | C | CA | 177-178 | -/X | 73 | 345.73 | NA |
| LN101 Pre | CKAP5 | chr11 | A | AT | 292-293 | -/X | 71 | 286.73 | NA |
| LN101 Pre | SECISBP2L | chr15 | C | CT | 560-561 | -/X | 69 | 145.73 | NA |
| LN101 Pre | CANX | chr5 | GTAA | G | NA | NA | 64 | 199.73 | NA |
| LN101 Pre | ITGB1BP1 | chr2 | G | GT | 7-8 | -/X | 63 | 127.73 | NA |
| LN101 Pre | ZNF148 | chr3 | G | GT | 284-285 | -/X | 61 | 226.73 | NA |
| LN101 Pre | RALA | chr7 | C | CA | 142 | A/AX | 58 | 202.73 | NA |
| LN101 Pre | FRG1 | chr4 | AT | A | 43 | I/X | 57 | 244.73 | rs200806314 |
| LN101 Pre | METTL10 | chr10 | G | GA | 187-188 | -/X | 55 | 227.73 | NA |
| LN101 Pre | DMXL1 | chr5 | G | GT | 408 | V/VX | 46 | 95.73 | NA |
| LN101 Pre | GNE | chr9 | C | CT | 633 | K/KX | 46 | 100.73 | NA |
| LN101 Pre | CCDC109B | chr4 | C | CT | 262-263 | -/X | 45 | 119.73 | NA |
| LN101 Pre | KMT2A | chr11 | C | CA | 3103 | Q/QX | 41 | 142.73 | NA |
| LN101 Pre | SREK1IP1 | chr5 | C | CT | 119-120 | -/X | 40 | 138.73 | NA |
| LN101 Pre | ZP3 | chr7 | T | TG | 362 | V/VX | 39 | 352.73 | rs375263236&COSM1452116&COSM1452115 |
| LN101 Pre | ATM | chr11 | GGCA | G | NA | NA | 38 | 1394.7 | NA |
| LN101 Pre | STX10 | chr19 | C | CA | 8-9 | -/X | 36 | 106.73 | NA |
| LN101 Pre | GFM1 | chr3 | AG | A | 280 | K/X | 33 | 1090.73 | NA |
| LN101 Pre | SLC35G2 | chr3 | C | CT | 210 | A/AX | 32 | 91.73 | NA |
| LN101 Pre | ALMS1 | chr2 | C | CT | 311 | P/PX | 30 | 139.73 | NA |
| LN102 Pre | RPL22 | chr1 | C | CT | 15 | K/KX | 777 | 2137.73 | COSM1343 |

| | | | | | | | | | |
|---|---|---|---|---|---|---|---|---|---|
| | | | | | | | | | 741 |
| LN102 Pre | TNFAIP6 | chr2 | TA | T | 278 | */X | 272 | 966.73 | rs71403164&COSM1399893 |
| LN102 Pre | ZC3H11A | chr1 | C | CA | 423 | Q/QX | 201 | 714.73 | NA |
| LN102 Pre | MEIS1 | chr2 | AG | A | 342 | V/X | 178 | 4776.73 | NA |
| LN102 Pre | FLNA | chrX | CCCTGTGGGGCAGTGGGGCTGAGGTCAGGGCAGCTCATTGGCACAGTCTGGCCTCCTTGGCTCCCGAGCTCCTTCCCAAGTCCCCACTCA | C | ?-1806 | NA | 146 | 623.73 | NA |
| LN102 Pre | SMEK2 | chr2 | A | AT | 263 | I/NX | 133 | 603.73 | NA |
| LN102 Pre | N4BP2 | chr4 | C | CA | 1465-1466 | -/X | 120 | 362.73 | NA |
| LN102 Pre | METTL10 | chr10 | G | GA | 187-188 | -/X | 93 | 689.73 | NA |
| LN102 Pre | SEC62 | chr3 | C | CA | 135 | T/TX | 89 | 190.73 | COSM272265 |
| LN102 Pre | ZNF148 | chr3 | G | GT | 284-285 | -/X | 79 | 461.73 | NA |
| LN102 Pre | ATM | chr11 | GGCA | G | NA | NA | 78 | 2299.73 | NA |
| LN102 Pre | SNX2 | chr5 | G | GAAA | 479-480 | -/K | 73 | 2641.27 | NA |
| LN102 Pre | PDE4DIP | chr1 | A | AT | 1492 | I/NX | 65 | 203.73 | NA |
| LN102 Pre | ITGB1BP1 | chr2 | G | GT | 7-8 | -/X | 65 | 286.73 | NA |
| LN102 Pre | DNAJB11 | chr3 | ACGGAAG | A | 58-59 | RK/- | 65 | 555.73 | NA |
| LN102 Pre | CIAPIN1 | chr16 | G | GT | 163-164 | -/X | 61 | 210.73 | NA |
| LN102 Pre | OSTM1 | chr6 | A | AT | 216 | N/KX | 55 | 208.73 | NA |
| LN102 Pre | GFM1 | chr3 | AG | A | 280 | K/X | 52 | 1885.73 | NA |
| LN102 Pre | CHD1L | chr1 | AG | A | 247 | A/X | 49 | 1287.73 | NA |
| LN102 Pre | TET1 | chr10 | C | CA | 1097-1098 | -/X | 48 | 112.73 | NA |
| LN102 Pre | ZMYM4 | chr1 | C | CA | 288 | Q/QX | 47 | 118.73 | NA |
| LN102 Pre | TRIM38 | chr6 | C | CA | 177 | Q/QX | 46 | 142.73 | NA |
| LN102 Pre | MORC4 | chrX | C | CT | 214-215 | -/X | 45 | 140.73 | NA |
| LN102 Pre | TAF11 | chr6 | G | GT | 83-84 | -/X | 31 | 62.73 | NA |
| LN102 Pre | RNF4 | chr4 | G | GATT | 68-69 | -/I | 30 | 735.73 | NA |
| LN102 Post | RPL22 | chr1 | C | CT | 15 | K/KX | 663 | 1334.73 | COSM1343741 |
| LN102 Post | RPL14 | chr3 | A | ACTGCTG,ACTGCTGCTG | 149 | T/TAAAA | 321 | 3039.73 | rs369485042&COSM10 |

| | | | | | | | | | |
|---|---|---|---|---|---|---|---|---|---|
| | | | | CTG | | | | | 44560&COSM1044558&COSM1044559 |
| LN102 Post | ZC3H11A | chr1 | C | CA | 423 | Q/QX | 207 | 451.73 | NA |
| LN102 Post | TNFAIP6 | chr2 | TA | T | 278 | */X | 191 | 496.73 | rs71403164&COSM1399893 |
| LN102 Post | FLNA | chrX | CCCTGTGGGGCAGTGGGGCTGAGGTCAGGGCAGCTCATTGGCACAGTCTGGCCTCCTTGGCTCCCGAGCTCCTTCCCAAGTCCCCACTCA | C | ?-1806 | NA | 106 | 222.19 | NA |
| LN102 Post | MEIS1 | chr2 | AG | A | 342 | V/X | 98 | 2584.73 | NA |
| LN102 Post | SMEK2 | chr2 | A | AT | 263 | I/NX | 96 | 351.73 | NA |
| LN102 Post | N4BP2 | chr4 | C | CA | 1465-1466 | -/X | 87 | 175.73 | NA |
| LN102 Post | SNX14 | chr6 | C | CT | 586-587 | -/X | 81 | 199.73 | NA |
| LN102 Post | ARCN1 | chr11 | C | CA | 177-178 | -/X | 79 | 330.73 | NA |
| LN102 Post | ITGB1BP1 | chr2 | G | GT | 7-8 | -/X | 61 | 156.73 | NA |
| LN102 Post | METTL10 | chr10 | G | GA | 187-188 | -/X | 57 | 262.73 | NA |
| LN102 Post | ATM | chr11 | GGCA | G | NA | NA | 56 | 1672.73 | NA |
| LN102 Post | KDM5A | chr12 | G | GT | 1292 | T/NX | 53 | 234.73 | NA |
| LN102 Post | TMEM194A | chr12 | G | GA | 117 | S/FX | 50 | 125.73 | NA |
| LN102 Post | ZNF148 | chr3 | G | GT | 284-285 | -/X | 42 | 92.73 | NA |
| LN102 Post | DNAJB11 | chr3 | ACGGAAG | A | 58-59 | RK/- | 42 | 444.73 | NA |
| LN102 Post | TNRC6B | chr22 | C | CA | 468 | S/SX | 41 | 82.73 | NA |
| LN102 Post | SNX2 | chr5 | G | GAAA | 479-480 | -/K | 40 | 1335.73 | NA |
| LN102 Post | SENP5 | chr3 | C | CT | 608-609 | -/X | 39 | 109.73 | NA |
| LN102 Post | ATP11B | chr3 | C | CA | 56 | P/PX | 37 | 182.73 | NA |
| LN102 Post | TET1 | chr10 | C | CA | 1097-1098 | -/X | 34 | 132.73 | NA |
| LN102 Post | PTPLAD1 | chr15 | C | CA | 356 | Q/QX | 34 | 161.73 | NA |
| LN102 Post | SPECC1L | chr22 | C | CA | 135-136 | -/X | 30 | 63.73 | NA |
| LN103 Pre | RPL22 | chr1 | C | CT | 15 | K/KX | 739 | 1746.73 | COSM1343741 |
| LN103 Pre | TOP2A | chr17 | C | CA | 1023-1024 | -/X | 355 | 717.73 | NA |
| LN103 Pre | MEIS1 | chr2 | AG | A | 342 | V/X | 197 | 5772.73 | NA |

| | | | | | | | | | |
|---|---|---|---|---|---|---|---|---|---|
| LN103 Pre | ARCN1 | chr11 | C | CA | 177-178 | -/X | 123 | 284.73 | NA |
| LN103 Pre | CLEC2B | chr12 | A | AT | 100 | N/KX | 120 | 296.73 | NA |
| LN103 Pre | METTL10 | chr10 | G | GA | 187-188 | -/X | 98 | 443.73 | NA |
| LN103 Pre | SMEK2 | chr2 | A | AT | 263 | I/NX | 93 | 285.73 | NA |
| LN103 Pre | DNAJB11 | chr3 | ACGGAAG | A | 58-59 | RK/- | 89 | 362 | NA |
| LN103 Pre | STAU1 | chr20 | C | CT | 299 | K/KX | 88 | 217.73 | NA |
| LN103 Pre | KDM5A | chr12 | G | GT | 1292 | T/NX | 87 | 269.73 | NA |
| LN103 Pre | HNRNPUL2 | chr11 | CACCTAGAACAGTCAACAAATTAGTTACCTACAACCGGACTTCCCATAGAGTAAGCAATATGGTAGTAAACACTAATGAGGAACTTAAAGAAATAACTTT | C | ?-328 | NA | 85 | 199.73 | NA |
| LN103 Pre | NCOR1 | chr17 | C | CT | 321-322 | -/X | 85 | 196.73 | NA |
| LN103 Pre | N4BP2 | chr4 | C | CA | 1465-1466 | -/X | 76 | 258.73 | NA |
| LN103 Pre | ZNF148 | chr3 | G | GT | 284-285 | -/X | 68 | 204.73 | NA |
| LN103 Pre | SNX2 | chr5 | G | GAAA | 479-480 | -/K | 67 | 2541.73 | NA |
| LN103 Pre | AC011755.1 | chr2 | GT | G | 76 | S/X | 64 | 326.73 | rs3839031 |
| LN103 Pre | ALMS1 | chr2 | C | CT | 311 | P/PX | 56 | 179.73 | NA |
| LN103 Pre | MIS12 | chr17 | C | CA | 145 | Q/QX | 51 | 251.73 | NA |
| LN103 Pre | ANKHD1 | chr5 | G | GA | 1460 | R/RX | 49 | 176.73 | NA |
| LN103 Pre | PAPPA-AS1 | chr9 | T | TA | 103 | */LX | 49 | 145.73 | rs373083822 |
| LN103 Pre | ATM | chr11 | GGCA | G | NA | NA | 48 | 1507.73 | NA |
| LN103 Pre | KMT2A | chr11 | C | CA | 3103 | Q/QX | 46 | 157.73 | NA |
| LN103 Pre | CHD1L | chr1 | AG | A | 247 | A/X | 45 | 1187.73 | NA |
| LN103 Pre | CAB39 | chr2 | C | CCTA | 115 | P/PT | 44 | 619.73 | NA |
| LN103 Pre | GFM1 | chr3 | AG | A | 280 | K/X | 43 | 1375.74 | NA |
| LN103 Pre | NOP16 | chr5 | C | CAT | 195 | R/HX | 41 | 1637.73 | rs56989856 |
| LN103 Pre | CCDC66 | chr3 | C | CA | 136-137 | -/X | 38 | 88.73 | NA |
| LN103 Pre | NFX1 | chr9 | C | CA | 168-169 | -/X | 38 | 139.73 | NA |
| LN103 Pre | GIGYF2 | chr2 | CACA | C | 1231-1232 | PQ/P | 37 | 543.73 | rs10555297&COSM111734&COSM1134142 |
| LN103 Pre | SAMD8 | chr10 | C | CT | 386 | S/SX | 37 | 112.73 | NA |

| | | | | | | | | | |
|---|---|---|---|---|---|---|---|---|---|
| LN103 Pre | RNF4 | chr4 | G | GATT | 68-69 | -/I | 36 | 753.73 | NA |
| LN103 Pre | POC5 | chr5 | G | GT | 220 | T/NX | 35 | 75.73 | NA |
| LN103 Pre | ZP3 | chr7 | T | TG | 362 | V/VX | 31 | 209.73 | rs375263236&COSM1452116&COSM1452115 |
| LN103 Pre | ZNF181 | chr19 | G | GA | 67-68 | -/X | 30 | 102.73 | NA |
| LN104 Pre | RPL29 | chr3 | T | TCCTTGG | 131 | D/AKD | 267 | 1705.73 | rs141201675&COSM446793 |
| LN104 Pre | RPL14 | chr3 | A | ACTGCTGCTGCTG | 149 | T/TAAAA | 250 | 2505.73 | rs369485042&COSM1044560&COSM1044558&COSM1044559 |
| LN104 Pre | SEC62 | chr3 | C | CA | 135 | T/TX | 86 | 173.73 | COSM272265 |
| LN104 Pre | NCOR1 | chr17 | C | CT | 321-322 | -/X | 79 | 516.73 | NA |
| LN104 Pre | GPX1 | chr3 | GGCC | G | 12-13 | AA/A | 77 | 1441.73 | rs139760138 |
| LN104 Pre | HIST1H1E | chr6 | C | CA | 167-168 | -/X | 76 | 248.73 | NA |
| LN104 Pre | KATNBL1 | chr15 | G | GA | 145 | S/FX | 69 | 192.73 | NA |
| LN104 Pre | PDS5B | chr13 | C | CA | 1315-1316 | -/X | 66 | 145.73 | COSM1629061 |
| LN104 Pre | CHD1L | chr1 | AG | A | 247 | A/X | 60 | 1431.73 | NA |
| LN104 Pre | SLC35G2 | chr3 | C | CT | 210 | A/AX | 58 | 122.73 | NA |
| LN104 Pre | N4BP2 | chr4 | C | CA | 1465-1466 | -/X | 56 | 116.73 | NA |
| LN104 Pre | GOPC | chr6 | C | CT | 167-168 | -/X | 56 | 135.73 | NA |
| LN104 Pre | GFM1 | chr3 | AG | A | 280 | K/X | 48 | 1783.73 | NA |
| LN104 Pre | PLRG1 | chr4 | A | AT | 373-374 | -/X | 48 | 216.73 | NA |
| LN104 Pre | SNX2 | chr5 | G | GAAA | 479-480 | -/K | 46 | 1542.73 | NA |
| LN104 Pre | OSTM1 | chr6 | A | AT | 216 | N/KX | 43 | 179.73 | NA |
| LN104 Pre | KMT2A | chr11 | C | CA | 3103 | Q/QX | 41 | 173.73 | NA |
| LN104 Pre | ALMS1 | chr2 | C | CT | 311 | P/PX | 38 | 118.73 | NA |
| LN104 Pre | PNPLA4 | chrX | G | GT | 31-32 | -/X | 38 | 209.73 | NA |
| LN104 Pre | AC011755.1 | chr2 | GT | G | 76 | S/X | 37 | 410.73 | rs3839031 |
| LN104 Pre | METTL10 | chr10 | G | GA | 187-188 | -/X | 34 | 159.73 | NA |
| LN104 Pre | ASPN | chr9 | CTCA | C | 51-52 | DE/E | 33 | 285.73 | rs3078372 |
| LN104 Pre | TAF11 | chr6 | G | GT | 83-84 | -/X | 30 | 97.73 | NA |
| LN105 Pre | QRFPR | chr4 | A | AGGATGCACGTG | 150 | P/PTCIX | 329 | 661.73 | NA |

| | | | | | | | | | |
|---|---|---|---|---|---|---|---|---|---|
| LN105 Pre | AC119673.1 | chr1 | G | GA | 52-53 | -/X | 294 | 1877.73 | rs144482900 |
| LN105 Pre | AC119673.1 | chr1 | TAC | T | 41 | Y/X | 254 | 3566.73 | rs148123511 |
| LN105 Pre | ZC3H11A | chr1 | C | CA | 423 | Q/QX | 224 | 479.73 | NA |
| LN105 Pre | TOP2A | chr17 | C | CA | 1023-1024 | -/X | 205 | 576.73 | NA |
| LN105 Pre | SMEK2 | chr2 | A | AT | 263 | I/NX | 197 | 461.73 | NA |
| LN105 Pre | TNFAIP6 | chr2 | TA | T | 278 | */X | 179 | 1364.73 | rs71403164&COSM1399893 |
| LN105 Pre | ARCN1 | chr11 | C | CA | 177-178 | -/X | 151 | 366.73 | NA |
| LN105 Pre | GPX1 | chr3 | GGCC | G | 12-13 | AA/A | 139 | 4108.73 | rs139760138 |
| LN105 Pre | TET1 | chr10 | C | CA | 1097-1098 | -/X | 132 | 604.73 | NA |
| LN105 Pre | NOL7 | chr6 | C | CA | 236 | Q/QX | 128 | 308.73 | TMP_ESP_6_13620992_13620991&COSM300097 |
| LN105 Pre | ZHX1 | chr8 | C | CT | 471 | K/KX | 121 | 374.73 | NA |
| LN105 Pre | PLRG1 | chr4 | A | AT | 373-374 | -/X | 120 | 328.73 | NA |
| LN105 Pre | SEC62 | chr3 | C | CA | 135 | T/TX | 115 | 317.73 | COSM272265 |
| LN105 Pre | METTL10 | chr10 | G | GA | 187-188 | -/X | 115 | 439.73 | NA |
| LN105 Pre | GFM1 | chr3 | AG | A | 280 | K/X | 114 | 4302.73 | NA |
| LN105 Pre | CIAPIN1 | chr16 | G | GT | 163-164 | -/X | 112 | 283.73 | NA |
| LN105 Pre | SNX2 | chr5 | G | GAAA | 479-480 | -/K | 91 | 3410.73 | NA |
| LN105 Pre | FRG1 | chr4 | AT | A | 43 | I/X | 86 | 301.73 | rs200806314 |
| LN105 Pre | KDM5A | chr12 | G | GT | 1292 | T/NX | 84 | 170.73 | NA |
| LN105 Pre | ZNF148 | chr3 | G | GT | 284-285 | -/X | 81 | 196.73 | NA |
| LN105 Pre | CHD1L | chr1 | AG | A | 247 | A/X | 66 | 1831.73 | NA |
| LN105 Pre | KMT2A | chr11 | C | CA | 3103 | Q/QX | 64 | 185.73 | NA |
| LN105 Pre | RALGAPA1 | chr14 | G | GT | 501 | N/KX | 64 | 192.73 | NA |
| LN105 Pre | SHPRH | chr6 | C | CT | 165-166 | -/X | 58 | 209.73 | COSM87919 |
| LN105 Pre | SRFBP1 | chr5 | C | CA | 233-234 | -/X | 56 | 128.73 | COSM1432673 |
| LN105 Pre | ALMS1 | chr2 | C | CT | 311 | P/PX | 55 | 187.73 | NA |
| LN105 Pre | MCPH1 | chr8 | C | CA | 141 | Q/QX | 53 | 121.73 | NA |
| LN105 Pre | UPF3A | chr13 | C | CA | 263-264 | -/X | 53 | 129.73 | NA |
| LN105 Pre | OSTM1 | chr6 | A | AT | 216 | N/KX | 52 | 215.73 | NA |

| | | | | | | | | | |
|---|---|---|---|---|---|---|---|---|---|
| LN105 Pre | MTUS1 | chr8 | C | CT | 566-567 | -/X | 51 | 237.73 | NA |
| LN105 Pre | C3 | chr19 | G | GT | 66-67 | -/X | 49 | 143.73 | NA |
| LN105 Pre | RBM45 | chr2 | C | CA | 378-379 | -/X | 47 | 135.73 | NA |
| LN105 Pre | NFX1 | chr9 | C | CA | 168-169 | -/X | 45 | 109.73 | NA |
| LN105 Pre | RNF4 | chr4 | G | GATT | 68-69 | -/I | 43 | 1098.73 | NA |
| LN105 Pre | RALA | chr7 | C | CA | 142 | A/AX | 42 | 122.73 | NA |
| LN105 Pre | ZNF808 | chr19 | G | GA | 648 | E/EX | 40 | 134.73 | NA |
| LN105 Pre | ZMYM5 | chr13 | C | CT | 463 | K/KX | 37 | 157.73 | NA |
| LN105 Pre | ACBD3 | chr1 | C | CT | 190 | R/KX | 36 | 98.73 | NA |
| LN105 Pre | SPATA6 | chr1 | G | GT | 205 | N/KX | 33 | 80.73 | NA |
| LN105 Pre | MAGI3 | chr1 | C | CA | 1289 | P/PX | 32 | 95.73 | NA |
| LN105 Pre | PHF21A | chr11 | G | GT | 200 | N/KX | 32 | 113.73 | NA |
| LN105 Pre | CTD-2583A14.9 | chr19 | T | TG | 16 | H/PX | 30 | 933.73 | rs59723971 |
| LN105 Post | RPL22 | chr1 | C | CT | 15 | K/KX | 731 | 1682.73 | COSM1343741 |
| LN105 Post | QRFPR | chr4 | A | AGGATGCACGTG | 150 | P/PTCIX | 318 | 854.73 | NA |
| LN105 Post | TTC3 | chr21 | C | CA | 768-769 | -/X | 252 | 613.73 | NA |
| LN105 Post | AC119673.1 | chr1 | G | GA | 52-53 | -/X | 221 | 1147.73 | rs144482900 |
| LN105 Post | AC119673.1 | chr1 | TAC | T | 41 | Y/X | 190 | 2022.73 | rs148123511 |
| LN105 Post | ZC3H11A | chr1 | C | CA | 423 | Q/QX | 170 | 343.73 | NA |
| LN105 Post | CCDC88A | chr2 | G | GT | 771 | T/NX | 162 | 426.73 | NA |
| LN105 Post | SMEK2 | chr2 | A | AT | 263 | I/NX | 132 | 336.73 | NA |
| LN105 Post | ARCN1 | chr11 | C | CA | 177-178 | -/X | 123 | 406.73 | NA |
| LN105 Post | PLRG1 | chr4 | A | AT | 373-374 | -/X | 120 | 412.73 | NA |
| LN105 Post | TNFAIP6 | chr2 | TA | T | 278 | */X | 117 | 744.73 | rs71403164&COSM1399893 |
| LN105 Post | NOL7 | chr6 | C | CA | 236 | Q/QX | 114 | 306.73 | TMP_ESP_6_13620992_13620991&COSM300097 |
| LN105 Post | SMC5 | chr9 | C | CA | 143 | A/AX | 91 | 260.73 | NA |
| LN105 Post | SNX2 | chr5 | G | GAAA | 479-480 | -/K | 83 | 2841.73 | NA |
| LN105 Post | RALGAPA1 | chr14 | G | GT | 501 | N/KX | 75 | 185.73 | NA |
| LN105 Post | ITGB1BP1 | chr2 | G | GT | 7-8 | -/X | 74 | 262.73 | NA |
| LN105 Post | N4BP2 | chr4 | C | CA | 1465-1466 | -/X | 74 | 359.73 | NA |
| LN105 Post | C3 | chr19 | G | GT | 66-67 | -/X | 70 | 396.73 | NA |

| | | | | | | | | | |
|---|---|---|---|---|---|---|---|---|---|
| LN105 Post | MOCS2 | chr5 | C | CT | 86-87 | -/X | 68 | 161.73 | NA |
| LN105 Post | METTL10 | chr10 | G | GA | 187-188 | -/X | 68 | 163.73 | NA |
| LN105 Post | STX10 | chr19 | C | CA | 8-9 | -/X | 68 | 274.73 | NA |
| LN105 Post | SLC35G2 | chr3 | C | CT | 210 | A/AX | 67 | 134.73 | NA |
| LN105 Post | FRG1 | chr4 | AT | A | 43 | I/X | 64 | 312.73 | rs200806314 |
| LN105 Post | KMT2A | chr11 | C | CA | 3103 | Q/QX | 60 | 180.73 | NA |
| LN105 Post | ZNF148 | chr3 | G | GT | 284-285 | -/X | 58 | 343.73 | NA |
| LN105 Post | FARSB | chr2 | G | GT | 493 | N/KX | 56 | 314.73 | NA |
| LN105 Post | CHD1L | chr1 | AG | A | 247 | A/X | 51 | 1327.73 | NA |
| LN105 Post | MSH3 | chr5 | C | CA | 380-381 | -/X | 48 | 123.73 | NA |
| LN105 Post | CHUK | chr10 | G | GA | 483-484 | -/X | 47 | 148.73 | NA |
| LN105 Post | ZNF649 | chr19 | A | AT | 97 | I/NX | 45 | 102.73 | NA |
| LN105 Post | MPP6 | chr7 | C | CA | 303-304 | -/X | 43 | 113.73 | COSM1450105 |
| LN105 Post | MYO9A | chr15 | G | GT | 602-603 | -/X | 43 | 101.73 | NA |
| LN105 Post | TOPBP1 | chr3 | G | GA | 1439 | S/FX | 42 | 136.73 | NA |
| LN105 Post | NOTCH2 | chr1 | CGG | C | 6 | P/X | 41 | 91.73 | rs372504208&COSM132830 |
| LN105 Post | TOP2A | chr17 | C | CA | 1023-1024 | -/X | 40 | 173.73 | NA |
| LN105 Post | E2F5 | chr8 | C | CA | 108 | S/SX | 38 | 76.73 | NA |
| LN105 Post | RICTOR | chr5 | G | GT | 1449 | N/KX | 36 | 135.73 | NA |
| LN105 Post | ARV1 | chr1 | C | CA | 170 | A/AX | 32 | 90.73 | TMP_ESP_1_231131567_231131566&COSM1473597 |
| LN105 Post | MLLT3 | chr9 | G | GT | 325-326 | -/X | 31 | 83.73 | NA |
| LN105 Post | CTD-2583A14.9 | chr19 | T | TG | 16 | H/PX | 31 | 896.73 | rs59723971 |
| LN105 Post | OSTM1 | chr6 | A | AT | 216 | N/KX | 30 | 175.73 | NA |
| LN106 Pre | RPL14 | chr3 | A | ACTGCTGCTGCTG | 149 | T/TAAAA | 328 | 1971.73 | rs369485042&COSM1044560&COSM1044558&COSM1044559 |
| LN106 Pre | HIST1H1E | chr6 | C | CA | 167-168 | -/X | 261 | 625.73 | NA |
| LN106 Pre | TOP2A | chr17 | C | CA | 1023-1024 | -/X | 225 | 481.73 | NA |
| LN106 Pre | ITGB1BP1 | chr2 | G | GT | 7-8 | -/X | 136 | 313.73 | NA |
| LN106 Pre | ZC3H11A | chr1 | C | CA | 423 | Q/QX | 114 | 252.73 | NA |

| | | | | | | | | | |
|---|---|---|---|---|---|---|---|---|---|
| LN106 Pre | SMEK2 | chr2 | A | AT | 263 | I/NX | 105 | 286.73 | NA |
| LN106 Pre | FAM64A | chr17 | AG | A | 197 | S/X | 98 | 3457.73 | NA |
| LN106 Pre | BECN1 | chr17 | ACCTGGAA<br>GTGTGGGA<br>GAGTCAGG<br>GTAGGGCC<br>TCCCCCATG<br>CTTCCTGCT<br>CAATTACCC<br>ACTCTCCCA<br>GCCAGGCC<br>TACTGCTTG<br>CCACCGGA<br>ATGGGGCC<br>GACTTG | A | ?-118 | NA | 91 | 286.73 | NA |
| LN106 Pre | PLRG1 | chr4 | A | AT | 373-374 | -/X | 90 | 365.73 | NA |
| LN106 Pre | FARSB | chr2 | G | GT | 493 | N/KX | 72 | 327.73 | NA |
| LN106 Pre | ZCRB1 | chr12 | A | AT | 184-185 | -/X | 67 | 146.73 | COSM1361<br>536 |
| LN106 Pre | TET1 | chr10 | C | CA | 1097-1098 | -/X | 65 | 249.73 | NA |
| LN106 Pre | TMEM57 | chr1 | C | CT | 100 | L/LX | 60 | 131.73 | NA |
| LN106 Pre | COLEC12 | chr18 | G | GT | 129 | T/NX | 59 | 137.73 | NA |
| LN106 Pre | CHD1L | chr1 | AG | A | 247 | A/X | 58 | 1291.73 | NA |
| LN106 Pre | METTL10 | chr10 | G | GA | 187-188 | -/X | 58 | 248.73 | NA |
| LN106 Pre | GPT2 | chr16 | C | CA | 414-415 | -/X | 55 | 114.73 | NA |
| LN106 Pre | SNX2 | chr5 | G | GAAA | 479-480 | -/K | 53 | 1668.73 | NA |
| LN106 Pre | OSTM1 | chr6 | A | AT | 216 | N/KX | 53 | 271.73 | NA |
| LN106 Pre | ALMS1 | chr2 | C | CT | 311 | P/PX | 50 | 130.73 | NA |
| LN106 Pre | GFM1 | chr3 | AG | A | 280 | K/X | 50 | 2077.73 | NA |
| LN106 Pre | FIP1L1 | chr4 | C | CA | 565-566 | -/X | 50 | 107.73 | NA |
| LN106 Pre | ARHGAP11<br>A | chr15 | C | CA | 407-408 | -/X | 50 | 212.73 | NA |
| LN106 Pre | MESDC2 | chr15 | C | CT | 211 | K/KX | 50 | 123.73 | NA |
| LN106 Pre | ATM | chr11 | GGCA | G | NA | NA | 49 | 1453.73 | NA |
| LN106 Pre | KMT2A | chr11 | C | CA | 3103 | Q/QX | 47 | 263.73 | NA |
| LN106 Pre | DENR | chr12 | G | GA | 93-94 | -/X | 47 | 117.73 | NA |
| LN106 Pre | DKC1 | chrX | C | CAAG | 497-498 | -/K | 47 | 1444.79 | NA |
| LN106 Pre | MZT2A | chr2 | AC | A | 11 | G/X | 44 | 111.73 | rs72262008 |
| LN106 Pre | PRR14L | chr22 | G | GT | 1838-1839 | -/X | 42 | 96.73 | NA |
| LN106 Pre | TNRC6B | chr22 | TGCA | T | 1320-1321 | LQ/L | 41 | 838.73 | rs10617561<br>&COSM103<br>4396&COS |

| | | | | | | | | | |
|---|---|---|---|---|---|---|---|---|---|
| | | | | | | | | | M1034397 |
| LN106 Pre | GNE | chr9 | C | CT | 633 | K/KX | 39 | 92.73 | NA |
| LN106 Pre | MIA3 | chr1 | G | GT | 690-691 | -/X | 38 | 107.73 | NA |
| LN106 Pre | TMEM100 | chr17 | T | TA | 99 | L/FX | 38 | 161.73 | NA |
| LN106 Pre | KIAA2026 | chr9 | C | CT | 684 | K/KX | 37 | 86.73 | NA |
| LN106 Pre | HEATR3 | chr16 | C | CT | 499 | L/LX | 37 | 85.73 | NA |
| LN106 Pre | GUF1 | chr4 | G | GA | 642-643 | -/X | 35 | 83.73 | NA |
| LN106 Pre | FRG1 | chr4 | AT | A | 43 | I/X | 35 | 353.73 | rs200806314 |
| LN106 Pre | LIFR | chr5 | G | GA | 1091-1092 | -/X | 31 | 84.73 | NA |
| LN106 Pre | RALA | chr7 | C | CA | 142 | A/AX | 31 | 173.73 | NA |
| LN107 Pre | RPL22 | chr1 | C | CT | 15 | K/KX | 611 | 1371.73 | COSM1343741 |
| LN107 Pre | RPL29 | chr3 | T | TCCTTGG | 131 | D/AKD | 326 | 1460.73 | rs141201675&COSM446793 |
| LN107 Pre | RPL14 | chr3 | A | ACTGCTG | 149 | T/TAA | 286 | 3850.73 | rs369485042&COSM1044560&COSM1044558&COSM1044559 |
| LN107 Pre | HIST1H1E | chr6 | C | CA | 167-168 | -/X | 272 | 608.73 | NA |
| LN107 Pre | ITM2A | chrX | TTC | T | 222 | R/X | 217 | 9122.73 | NA |
| LN107 Pre | UBXN7 | chr3 | A | AT | 274-275 | -/X | 127 | 306.73 | NA |
| LN107 Pre | N4BP2 | chr4 | C | CA | 1465-1466 | -/X | 123 | 355.73 | NA |
| LN107 Pre | PLS3 | chrX | C | CA | 287 | Q/QX | 113 | 235.73 | NA |
| LN107 Pre | ARCN1 | chr11 | C | CA | 177-178 | -/X | 85 | 188.73 | NA |
| LN107 Pre | KDM5A | chr12 | G | GT | 1292 | T/NX | 84 | 348.73 | NA |
| LN107 Pre | FARSB | chr2 | G | GT | 493 | N/KX | 74 | 154.73 | NA |
| LN107 Pre | CHD1L | chr1 | AG | A | 247 | A/X | 71 | 1666.73 | NA |
| LN107 Pre | ANKRD17 | chr4 | C | CT | 1484 | R/KX | 69 | 137.73 | NA |
| LN107 Pre | NOLC1 | chr10 | C | CA | 278 | Q/QX | 63 | 142.73 | NA |
| LN107 Pre | MGA | chr15 | C | CA | 2527 | Q/QX | 63 | 126.73 | NA |
| LN107 Pre | TET1 | chr10 | C | CA | 1097-1098 | -/X | 61 | 143.73 | NA |
| LN107 Pre | FRG1 | chr4 | AT | A | 43 | I/X | 60 | 296.73 | rs200806314 |
| LN107 Pre | SNX2 | chr5 | G | GAAA | 479-480 | -/K | 56 | 1752.73 | NA |
| LN107 Pre | ZHX1 | chr8 | C | CT | 471 | K/KX | 56 | 159.73 | NA |
| LN107 Pre | KMT2A | chr11 | C | CA | 3103 | Q/QX | 56 | 131.73 | NA |
| LN107 Pre | GFM1 | chr3 | AG | A | 280 | K/X | 47 | 1850.73 | NA |
| LN107 Pre | RALA | chr7 | C | CA | 142 | A/AX | 41 | 168.73 | NA |

| | | | | | | | | | |
|---|---|---|---|---|---|---|---|---|---|
| LN107 Pre | SAMD8 | chr10 | C | CT | 386 | S/SX | 40 | 97.73 | NA |
| LN107 Pre | ZNF236 | chr18 | C | CA | 747 | Q/QX | 38 | 93.73 | NA |
| LN107 Pre | NFX1 | chr9 | C | CA | 168-169 | -/X | 33 | 159.73 | NA |
| LN107 Pre | TRMT2B | chrX | C | CT | 66 | S/KX | 30 | 61.73 | NA |
| LN107 Post | RPL14 | chr3 | A | ACTGCTG,ACTGCTGCTGCTG | 149 | T/TAAAA | 325 | 3124.73 | rs369485042&COSM1044560&COSM1044558&COSM1044559 |
| LN107 Post | RPL29 | chr3 | T | TCCTTGG | 131 | D/AKD | 309 | 1997.73 | rs141201675&COSM446793 |
| LN107 Post | HIST1H1E | chr6 | C | CA | 167-168 | -/X | 270 | 555.73 | NA |
| LN107 Post | ITM2A | chrX | TTC | T | 222 | R/X | 240 | 10204.73 | NA |
| LN107 Post | SLFN11 | chr17 | TG | T | 399 | S/X | 170 | 2265.73 | NA |
| LN107 Post | TOP2A | chr17 | C | CA | 1023-1024 | -/X | 151 | 445.73 | NA |
| LN107 Post | KATNBL1 | chr15 | G | GA | 145 | S/FX | 102 | 390.73 | NA |
| LN107 Post | SMEK2 | chr2 | A | AT | 263 | I/NX | 88 | 395.73 | NA |
| LN107 Post | PLRG1 | chr4 | A | AT | 373-374 | -/X | 87 | 177.73 | NA |
| LN107 Post | ZHX1 | chr8 | C | CT | 471 | K/KX | 85 | 171.73 | NA |
| LN107 Post | ARCN1 | chr11 | C | CA | 177-178 | -/X | 85 | 185.73 | NA |
| LN107 Post | NCOR1 | chr17 | C | CT | 321-322 | -/X | 83 | 206.73 | NA |
| LN107 Post | GFM1 | chr3 | AG | A | 280 | K/X | 74 | 3067.73 | NA |
| LN107 Post | MGA | chr15 | C | CA | 2527 | Q/QX | 70 | 154.73 | NA |
| LN107 Post | ITGB1BP1 | chr2 | G | GT | 7-8 | -/X | 68 | 139.73 | NA |
| LN107 Post | ATM | chr11 | GGCA | G | NA | NA | 66 | 2348.73 | NA |
| LN107 Post | CPSF3 | chr2 | C | CA | 472-473 | -/X | 63 | 283.73 | NA |
| LN107 Post | ATP13A3 | chr3 | C | CA | 1027 | W/LX | 63 | 132.73 | NA |
| LN107 Post | USP25 | chr21 | T | TA | 311-312 | -/X | 61 | 124.73 | NA |
| LN107 Post | TOPBP1 | chr3 | G | GA | 1439 | S/FX | 60 | 131.73 | NA |
| LN107 Post | GPX1 | chr3 | GGCC | G | 12-13 | AA/A | 59 | 1630.73 | rs139760138 |
| LN107 Post | METTL10 | chr10 | G | GA | 187-188 | -/X | 56 | 435.73 | NA |
| LN107 Post | TMEM57 | chr1 | C | CT | 100 | L/LX | 55 | 124.73 | NA |
| LN107 Post | FRG1 | chr4 | AT | A | 43 | I/X | 55 | 166.73 | rs200806314 |
| LN107 Post | MEIS1 | chr2 | AG | A | 342 | V/X | 54 | 1378.73 | NA |
| LN107 Post | CCDC66 | chr3 | C | CA | 136-137 | -/X | 51 | 121.73 | NA |
| LN107 Post | ANKIB1 | chr7 | G | GA | 586-587 | -/X | 48 | 173.73 | NA |
| LN107 Post | KDM5A | chr12 | G | GT | 1292 | T/NX | 48 | 106.73 | NA |
| LN107 Post | CHD1L | chr1 | AG | A | 247 | A/X | 47 | 1059.73 | NA |

| | | | | | | | | | |
|---|---|---|---|---|---|---|---|---|---|
| LN107 Post | KMT2C | chr7 | C | CT | 2797 | K/KX | 47 | 121.73 | COSM1449420&COSM1449419 |
| LN107 Post | ERMP1 | chr9 | A | AT | 435-436 | -/X | 46 | 167.73 | NA |
| LN107 Post | ANKRD26 | chr10 | G | GT | 176 | N/KX | 44 | 126.73 | NA |
| LN107 Post | SNX2 | chr5 | G | GAAA | 479-480 | -/K | 43 | 1453.73 | NA |
| LN107 Post | OSTM1 | chr6 | A | AT | 216 | N/KX | 43 | 182.73 | NA |
| LN107 Post | STX10 | chr19 | C | CA | 8-9 | -/X | 43 | 138.73 | NA |
| LN107 Post | PHF20 | chr20 | C | CA | 312 | S/SX | 43 | 104.73 | NA |
| LN107 Post | KMT2A | chr11 | C | CA | 3103 | Q/QX | 42 | 232.73 | NA |
| LN107 Post | ALMS1 | chr2 | C | CT | 311 | P/PX | 40 | 198.73 | NA |
| LN107 Post | ZNF148 | chr3 | G | GT | 284-285 | -/X | 39 | 101.73 | NA |
| LN107 Post | ISG20L2 | chr1 | C | CT | 79 | K/KX | 32 | 78.73 | NA |
| LN107 Post | TNRC6B | chr22 | C | CA | 35 | Q/QX | 32 | 64.73 | NA |
| LN107 Post | ESCO2 | chr8 | G | GA | 251 | E/EX | 31 | 75.73 | rs80359852&COSM1456418 |
| LN107 Post | HBD | chr11 | GTAATCTGAGGGTAGGAAAA | G | ?-32 | NA | 30 | 876.74 | NA |
| LN108 Pre | RPL29 | chr3 | T | TCCTTGG | 131 | D/AKD | 414 | 2306.73 | rs141201675&COSM446793 |
| LN108 Pre | TPI1 | chr12 | GAGGTTAGTAGCCAAGAGAGAAGATAAGGGATGTCTTTTTCCAAGAAGGATGTCTCACCAAGTCTGTTTCTCAAC | G | 145-? | NA | 409 | 843.73 | NA |
| LN108 Pre | SF3B1 | chr2 | TCCTATAATAAAACAAATAATGTTAAAATGTTACTATTTACATTAAACTATTTGGGGAAGAAGTAAGAATTTGATGCAAAAGTTTA | T | ?-968 | NA | 156 | 364.73 | NA |

| | | | | | | | | | |
|---|---|---|---|---|---|---|---|---|---|
| LN108 Pre | HIST1H1E | chr6 | C | CA | 167-168 | -/X | 117 | 545.73 | NA |
| LN108 Pre | MESDC2 | chr15 | C | CT | 211 | K/KX | 56 | 115.73 | NA |
| LN108 Pre | NOLC1 | chr10 | C | CA | 278 | Q/QX | 44 | 130.73 | NA |
| LN108 Pre | FRG1 | chr4 | AT | A | 43 | I/X | 38 | 122.73 | rs200806314 |
| LN108 Pre | BECN1 | chr17 | ACCTGGAAGTGTGGGAGAGTCAGGGTAGGGCCTCCCCCATGCTTCCTGCTCAATTACCCACTCTCCCAGCCAGGCCTACTGCTTGCCACCGGAATGGGGCCGACTTG | A | ?-118 | NA | 32 | 72.73 | NA |
| LN108 Post | RPL29 | chr3 | T | TCCTTGG | 131 | D/AKD | 411 | 1095.73 | rs141201675&COSM446793 |
| LN108 Post | HIST1H1E | chr6 | C | CA | 167-168 | -/X | 163 | 1286.73 | NA |
| LN108 Post | RIN2 | chr20 | C | CA | 903 | Q/QX | 130 | 262.73 | NA |
| LN108 Post | HSPG2 | chr1 | GCTGCGGAGGAAGAGCGGGTGAGGGGACAGAAGTCCCAGATTCCCATCCTCCCCATTAGGCCCATGGGCCCTTCCAATGCCAGTCTCAC | G | NA | NA | 104 | 299.73 | NA |
| LN108 Post | NDUFC2 | chr11 | C | CA | 69-70 | -/X | 74 | 267.73 | NA |
| LN108 Post | ARCN1 | chr11 | C | CA | 177-178 | -/X | 74 | 203.73 | NA |
| LN108 Post | SNX2 | chr5 | G | GAAA | 479-480 | -/K | 58 | 2286.73 | NA |
| LN108 Post | CTAGE5 | chr14 | C | CT | 56-57 | -/X | 57 | 125.73 | NA |
| LN108 Post | FRG1 | chr4 | AT | A | 43 | I/X | 53 | 323.73 | rs200806314 |
| LN108 Post | CCDC91 | chr12 | AAGGTAATACTTTAACT | A | 285-? | NA | 32 | 96.74 | NA |

| | | | | | | | | | |
|---|---|---|---|---|---|---|---|---|---|
| | | | GTGCTCAG<br>AGTGTAGA<br>AAGAATGT<br>GTTCTGTTA<br>CCTCAAATA<br>ATACATTTA<br>ATGTCTTTC<br>CAACTGTTT<br>TATCATTTG<br>AC | | | | | | |
| LN108 Post | NFX1 | chr9 | C | CA | 168-169 | -/X | 30 | 338.73 | NA |
| LN115 Pre | HIST1H1E | chr6 | C | CA | 167-168 | -/X | 197 | 553.73 | NA |
| LN115 Pre | RPL14 | chr3 | A | ACTGCTG | 149 | T/TAA | 161 | 965.73 | rs369485042&COSM1044560&COSM1044558&COSM1044559 |
| LN115 Pre | CHD1L | chr1 | AG | A | 247 | A/X | 74 | 1465.73 | NA |
| LN115 Pre | ARCN1 | chr11 | C | CA | 177-178 | -/X | 52 | 114.73 | NA |
| LN115 Pre | NOTCH2 | chr1 | CGG | C | 6 | P/X | 45 | 107.73 | rs372504208&COSM132830 |
| LN115 Pre | FRG1 | chr4 | AT | A | 43 | I/X | 41 | 159.73 | rs200806314 |
| LN115 Pre | NFX1 | chr9 | C | CA | 168-169 | -/X | 35 | 195.73 | NA |
| LN115 Pre | ACBD3 | chr1 | C | CT | 190 | R/KX | 34 | 70.73 | NA |
| LN115 Pre | MIS12 | chr17 | C | CA | 145 | Q/QX | 32 | 144.73 | NA |
| LN115 Pre | SMEK2 | chr2 | A | AT | 263 | I/NX | 30 | 162.73 | NA |
| LN115 Pre | RAB5A | chr3 | C | CA | 111 | A/AX | 30 | 70.73 | NA |
| LN115 Post | HIST1H1E | chr6 | C | CA | 167-168 | -/X | 234 | 1355.73 | NA |
| LN115 Post | RPL14 | chr3 | A | ACTGCTG | 149 | T/TAA | 182 | 1003.73 | rs369485042&COSM1044560&COSM1044558&COSM1044559 |
| LN115 Post | CHD1L | chr1 | AG | A | 247 | A/X | 96 | 1937.73 | NA |
| LN115 Post | ARCN1 | chr11 | C | CA | 177-178 | -/X | 76 | 189.73 | NA |
| LN115 Post | FRG1 | chr4 | AT | A | 43 | I/X | 57 | 482.73 | rs200806314 |
| LN115 Post | MEIS1 | chr2 | AG | A | 342 | V/X | 39 | 898.73 | NA |

| | | | | | | | | | |
|---|---|---|---|---|---|---|---|---|---|
| LN115 Post | ZNF717 | chr3 | CACATTCATT | C | 650-652 | NEC/- | 38 | 413.73 | rs201263569&COSM111374 |
| LN115 Post | NSUN2 | chr5 | C | CA | 423-424 | -/X | 36 | 91.73 | NA |
| LN115 Post | BPTF | chr17 | C | CA | 958 | P/PX | 36 | 72.73 | NA |
| LN115 Post | ALMS1 | chr2 | C | CT | 311 | P/PX | 32 | 223.73 | NA |
| LN116 Pre | NKX2-2 | chr20 | GCTTGAGT | G | 98-100 | DSS/X | 202 | 1312.73 | NA |
| LN116 Pre | HIST1H1E | chr6 | C | CA | 167-168 | -/X | 199 | 465.73 | NA |
| LN116 Pre | TLN1 | chr9 | CACCTGTGTGGGAAAGCGTTGGCTCTGGTCTATGGGAGGAAGAAGCGGGACAGGAAGTGATTCCAGCCGGAATTAGGGGCATCAGGTCACT | C | ?-2078 | NA | 183 | 385.73 | NA |
| LN116 Pre | AC119673.1 | chr1 | G | GA | 52-53 | -/X | 153 | 510.73 | rs144482900 |
| LN116 Pre | NKX2-2 | chr20 | CTT | C | 7 | K/X | 140 | 1211.73 | NA |
| LN116 Pre | AC119673.1 | chr1 | TAC | T | 41 | Y/X | 127 | 1842.73 | rs148123511 |
| LN116 Pre | ARCN1 | chr11 | C | CA | 177-178 | -/X | 88 | 525.73 | NA |
| LN116 Pre | BNIP2 | chr15 | A | AT | 393 | I/NX | 54 | 114.73 | NA |
| LN116 Pre | SNX2 | chr5 | G | GAAA | 479-480 | -/K | 45 | 1326.73 | NA |
| LN116 Pre | RAB14 | chr9 | A | AT | 60 | I/NX | 45 | 119.73 | NA |
| LN116 Pre | CREBBP | chr16 | GTTGGTCT | G | 1811-1813 | KTN/X | 41 | 112.73 | NA |
| LN116 Pre | KDM5A | chr12 | G | GT | 1292 | T/NX | 37 | 80.73 | NA |
| LN116 Pre | NFX1 | chr9 | C | CA | 168-169 | -/X | 34 | 286.73 | NA |
| LN116 Pre | PLS3 | chrX | C | CA | 287 | Q/QX | 34 | 95.73 | NA |
| LN116 Pre | MBD4 | chr3 | G | GT | 329 | T/NX | 32 | 96.73 | NA |
| LN116 Pre | GFM1 | chr3 | AG | A | 280 | K/X | 31 | 916.73 | NA |
| LN116 Post | HIST1H1E | chr6 | C | CA | 167-168 | -/X | 135 | 349.73 | NA |
| LN116 Post | AC119673.1 | chr1 | G | GA | 52-53 | -/X | 122 | 548.73 | rs144482900 |
| LN116 Post | NKX2-2 | chr20 | GCTTGAGT | G | 98-100 | DSS/X | 109 | 697.73 | NA |
| LN116 Post | NKX2-2 | chr20 | CTT | C | 7 | K/X | 102 | 966.73 | NA |
| LN116 Post | AC119673.1 | chr1 | TAC | T | 41 | Y/X | 90 | 1203.73 | rs148123511 |
| LN116 Post | ARCN1 | chr11 | C | CA | 177-178 | -/X | 53 | 266.73 | NA |

| | | | | | | | | | |
|---|---|---|---|---|---|---|---|---|---|
| LN116 Post | PCGF3 | chr4 | C | CA | 190-191 | -/X | 47 | 126.73 | NA |
| LN116 Post | SNX2 | chr5 | G | GAAA | 479-480 | -/K | 45 | 1746.73 | NA |
| LN116 Post | MAN1A2 | chr1 | G | GA | 182 | E/EX | 39 | 131.73 | NA |
| LN116 Post | SMEK1 | chr14 | A | AT | 261 | I/NX | 39 | 95.73 | NA |
| LN116 Post | RBPJ | chr4 | G | GA | 81-82 | -/X | 37 | 82.73 | NA |
| LN116 Post | CREBBP | chr16 | GTTGGTCT | G | 1811-1813 | KTN/X | 35 | 127.73 | NA |
| LN116 Post | ZHX1 | chr8 | C | CT | 471 | K/KX | 33 | 100.73 | NA |
| LN116 Post | MEIS1 | chr2 | AG | A | 342 | V/X | 30 | 655.73 | NA |
| LN116 Post | BAZ2B | chr2 | G | GT | 921-922 | -/X | 30 | 75.73 | NA |

#### Supplementary Table 7

##### REST-Sig genes that are functional modifiers of the IGF/IGF1R pathway

| REST Dependency | Gene | Protein | Function | PMID |
| --- | --- | --- | --- | --- |
| Activated | GRB10 | Growth Factor Receptor Bound Protein 10 | Reduced IGF1R sensitivity | PMID: 23190452 |
| Activated | DAB2 | DAB Adapter Protein 2/ Disabled 2 | Reduced MAPK pathway activity | PMID: **36614139** |
| Activated | CXCL14 | C-X-C Motif Chemokine Ligand 14 | Associated with Insulin resistance | PMID: 22437940 |
| Activated | CDH13 | Cadherin 13/ T-Cadherin | Modification of adiponectin signalling | PMID: 34798557 |
| Activated | EFEMP1 | EGF-Like Fibulin Extracellular Matrix Protein 1/ Fibulin 3 | EGF receptor activation MAPK | PMID: 19804359 |
| Repressed | MAPK8IP1 | Mitogen-Activated Protein Kinase 8 Interacting Protein 1 /JIP-1 | Activates JNK kinase pathway | PMID: 14570565 |
| Repressed | MAPK8IP2 | Mitogen-Activated Protein Kinase 8 Interacting Protein 2 / JIP2 | Activates JNK kinase pathway | PMID: 14570565 |
| Repressed | DOK4 | Docking Protein 4/ IRS-5 | Adapter for MAPK pathway | PMID: 30328953 |
| Repressed | MAP3K1 | Mitogen-Activated Protein Kinase Kinase Kinase 1 | ERK and JNK pathways | PMID: 41972694 |
| Repressed | PCSK1 | Proprotein Convertase Subtilisin/Kexin Type 1 | Proinsulin to insulin proteolysis | PMID: 10966857 |
| Repressed | DCN | Decorin | Inhibits IGF1-IGF1R | PMID: 33673232 |
| Repressed | IGFBP7 | Insulin Like Growth Factor Binding Protein 7 | Antagonist of IGF1R and IR | PMID: 33673232 |
| Repressed | ADAM12 | ADAM Metallopeptidase Domain 12 | Cleaves IGFBPs to release IGFs | PMID: 18342566 |
| Repressed | PAPPA | Pappalysin 1 | Cleaves IGFBP(4) to release IGFs | PMID: 36718521 |
| Repressed | SNCG | Synuclein Gamma | Activates MAPK pathway | PMID: 12121974 |
| Repressed | LUM | Lumican | FAK and MAPK activation | PMID: 33333043 |
| Repressed | STC2 | Stanniocalcin 2 | Pappalysin inhibitor | PMID: 36718521 |
| Repressed | RPS6KA6 | Ribosomal Protein S6 Kinase A6 /RSK4 | MAPK pathway activation | PMID: 33621918 |
| Repressed | PLCL1 | Phospholipase C Like 1 | Inhibitor of PISK-AKT pathway | PMID: 41680862 |
| Repressed | WT1 | WT1 Transcription Factor | Modifies IGF2 expression | PMID: 21123950 |

#### Supplementary Table 8

**DepMap CRISPR identified IR/IGF1R pathway modifier genes classified by REST expression**

| REST Dependency | Gene | Protein | Function | PMID |
|---|---|---|---|---|
| Neuronal | IRS2 | Insulin Receptor Substrate 2 | Increased Insulin Signaling | PMID: 25200290 |
| High & Non-Neuronal | SNAP23 | Synaptosomal-associated protein 23 | IR and IGF1R induced trafficking of GLUT4 to cell surface | PMID: 38136609 |
| High & Non-Neuronal | DNM2 | Dynamin 2 | Clathrin mediated Insulin receptor endocytosis modifier | PMID: 37788593 |
| Non-neuronal | PPP1R12A | Protein Phosphatase 1 Regulatory Subunit 12A | Insulin IRS1 signaling complex | PMID: 22728334 |
